# Gut microbial function, not community structure, shapes the *Klebsiella pneumoniae* fitness landscape in healthy microbiomes

**DOI:** 10.64898/2026.12.03.771133

**Authors:** Nicole L. Anderson, Moraima Noda, Katlyn Todd, Christopher Whidbey, James P. Ropa, Jay Vornhagen

**Affiliations:** Department of Microbiology and Immunology, Indiana University School of Medicine, Indiana University, Indianapolis, Indiana, USA; Department of Chemistry, Seattle University, Seattle, Washington, USA; Department of Medical and Molecular Genetics, Indiana University School of Medicine, Indiana University, Indianapolis, Indiana, USA

## Abstract

Microbiome-based therapies can prevent infection, yet strategies to decolonize opportunistic gut pathogens remain variably effective. Here, we investigated how resident microbiome properties and *Klebsiella pneumoniae* (Kp) physiology jointly influence gut colonization. Across naturally varying murine microbiomes, community structure and taxonomic predictors poorly explained Kp density, a higher-order pattern also evident in a human dataset. In contrast, metatranscriptomics associated low-density colonization with fermentative metabolism and high-density colonization with a respiration-permissive functional signature. Transposon sequencing and *in vivo* mutant competitions revealed context-dependent requirements for respiratory and carbon-metabolic functions. Finally, gut environmental perturbation that increased Kp respiratory opportunity increased the likelihood of sustained high-density colonization, accompanied by fewer transitions back to low density. Together, our findings show that colonization resistance depends on interactions between microbial community function, intestinal environmental conditions, and pathogen fitness, highlighting functional ecology and colonization-state stability as targets for decolonization strategies.

## Introduction

*Klebsiella pneumoniae* (Kp), a prominent opportunistic pathogen ranked first on the 2024 WHO Bacterial Priority Pathogens List, frequently causes pneumonia, bacteremia, and urinary tract infections (reviewed in^1^). Antimicrobial resistance (AMR) complicates these infections, with Kp being the third leading cause of global deaths attributable to bacterial AMR^2^. The first stage of Kp pathogenesis is often gut colonization, where Kp silently lives in its host; however, under the right conditions, Kp escapes the gut and infects a peripheral site. Kp gut colonization rates vary seasonally^3^ and by study population, with most studies reporting ∼20% prevalence (reviewed in^4^). Colonization is the primary risk factor for infection^5, 6^, and colonizing strains cause at least 80% of subsequent infections^5^. Thus, colonization represents an attractive intervention point to prevent infection before it occurs; however, we lack crucial understanding of how Kp colonizes the gut and how to prevent or reverse colonization.

Given that AMR is a critical component of the clinical impact of Kp and that high Kp gut abundance is associated with subsequent infection^7^, it is often assumed that antibiotic-induced dysbiosis is causal for gut colonization. Interestingly, several studies have found no strong association between colonization and antibiotic exposure^8, 9^, and antibiotic exposure is inconsistently associated with progression from colonization to infection^5, 10, 11^. We also found that a majority of Kp strains isolated from colonized patients were antibiotic sensitive^12^. Together, these observations suggest that antibiotic-mediated dysbiosis alone is unlikely to explain the substantial variation in Kp colonization and infection outcomes.

Previously, we demonstrated that microbial community structure was associated with infection risk using a cohort of Kp colonized human patients^13^, suggesting that manipulation of the gut microbiome may be used to lower infection risk in colonized patients. Microbiome-based therapeutics can prevent recurrent *Clostridioides difficile* infection (CDI), prompting interest in analogous strategies to eliminate opportunistic gut pathogens before they cause disease^14^. In recurrent CDI, microbiota-based therapies can achieve high efficacy^14, 15^; however, the reported efficacy of FMT is far more variable for decolonization of carbapenem-resistant Enterobacterales and other multidrug-resistant organisms, with broad eradication ranges and uncertain long-term benefit^15–18^. Experimental studies have shown that gut microbes can restrict Enterobacteriaceae gut density through ecological mechanisms such as nutrient competition, niche occupation, and cooperative exclusion^19–21^. However, these studies also highlight that constraining pathogen expansion is not necessarily equivalent to durable clearance. These findings suggest that successful restoration of colonization resistance depends not simply on restoring community members, but on establishing an ecological state that constrains pathogen fitness. Yet most studies have treated colonization resistance primarily as a property of the resident community, with comparatively little attention to how pathogen physiology determines whether that resistance succeeds.

We hypothesized that Kp colonization is determined by an interaction between the functional state of the resident microbiome and the metabolic capacity of the pathogen. In this model, microbiome functional states generate distinct nutrient and respiratory environments, and Kp fitness depends on whether the pathogen possesses the pathways required to exploit those environments. Here, using natural variation among intact murine microbiomes, comparative human datasets, community functional profiling, and microbiome-dependent pathogen fitness analyses, we show that Kp colonization is a result of an interaction between resident microbiome functional state and pathogen fitness capacity.

## Results

### Baseline community structure does not explain Kp colonization density

We and others established a murine model of Kp gut colonization to investigate how the structure of the intact gut microbial community influences colonization outcomes^22, 23^. This model capitalizes on the historical establishment of “ecological islands” in laboratory mice from different animal vendors. Geographical and temporal separation, combined with subtle differences in diet and animal handling, have led to distinct gut microbiomes that vary by vendor and even by specific facility rooms (“barriers”) within a vendor’s facility^24–26^. We obtained 6–8-week-old C57BL/6 mice from Charles River (N=98), Jackson (N=93), and Taconic (N=92), sampling five facility barriers per vendor (∼20 mice/barrier) with balanced sex representation. To confirm differences in gut microbial community structure, we performed 16S rRNA gene sequencing on pre-colonization fecal pellets from these mice. We observed large differences between the gut community structure of these mice, wherein most samples clustered by vendor (**Fig. 1a**). Sex contributed little to community structure, whereas barrier effects were vendor-dependent (**Supplementary Fig. 1**). There were many differences between traditional ecological diversity metrics (**Supplementary Fig. 2**), and the relative abundance of specific microbes (**Supplementary Fig. 3**) was based on origin.

**Figure 1.**
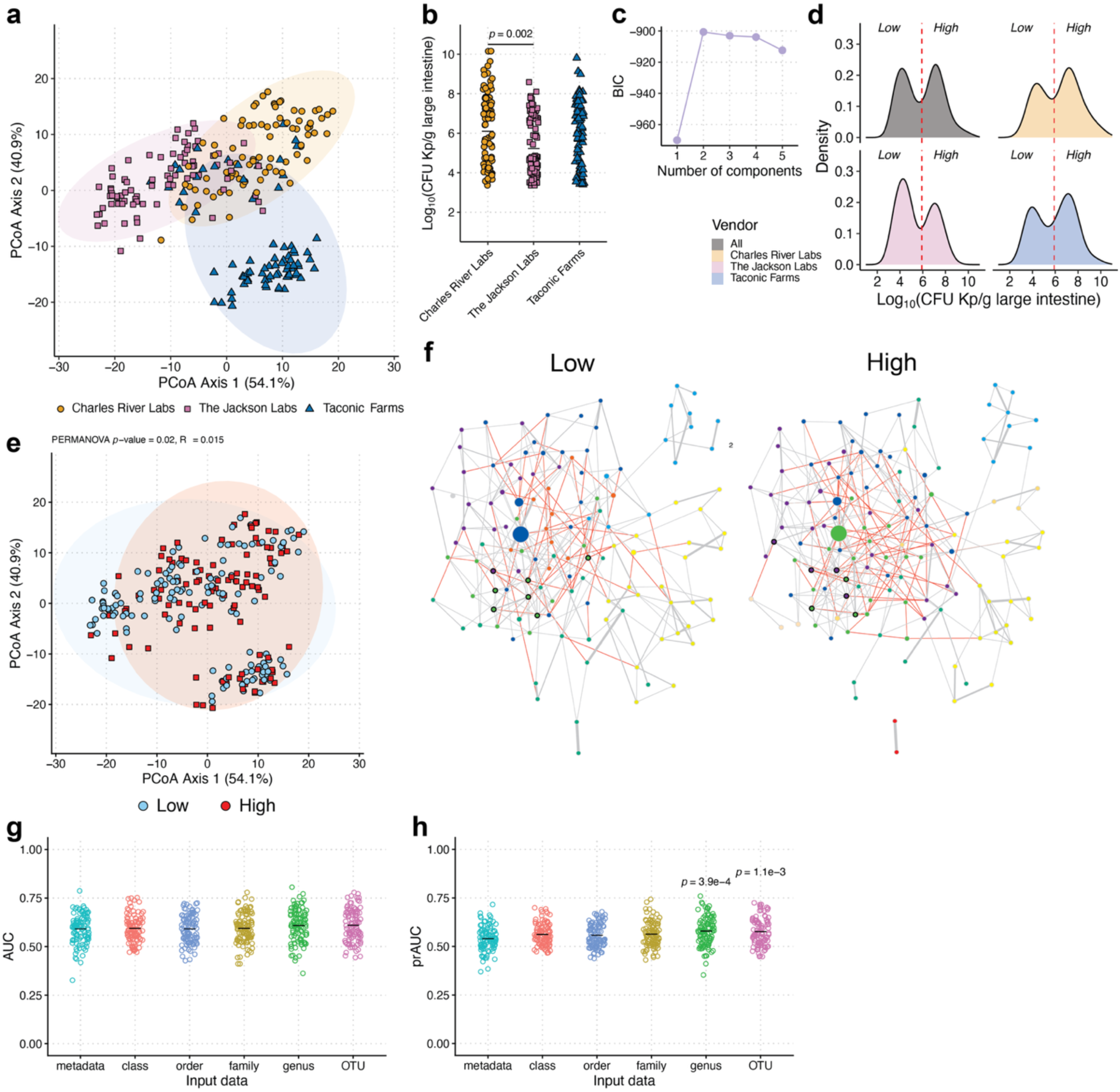
Large differences in gut microbial community structure do not explain Kp colonization. Six-to-eight-week-old C57BL/6Bl6 mice were colonized with 10^8^ CFUs of Kp. Pre-inoculation fecal pellets from mice sourced for comparative colonization experiments were subjected to 16S rRNA gene sequencing to determine differences in gut microbial community structure (robust Aitchison distance, operational taxonomic units, **a**). Kp colonization density was measured in the large intestines 48 hours post-inoculation and stratified by vendor (**b**). Bayesian information criterion (BIC) was used to infer the number of components that yielded the best model for Kp gut colonization density (**c**). Data distribution is shown in (**d**), stratified by vendor. The vertical red line indicates the mean for all samples, which was used to bin samples into “high” and “low” colonization groups. These groups were permutated onto the ordination plot from **a** and PERMANOVA (1,000 permutations) was used to assess differences between the “high” and “low” groups (**e**). OTU-OTU association networks constructed with SPIEC-EASI compared between the “high” and “low” groups (**f**). For network analysis, nodes are scaled to relative abundance and colored by cluster. Edges are scaled to strength of association, and red edges indicate a negative relationship. Area Under the Receiver-Operator Curve (**g**, AUC) and Area Under the Precision–Recall Curve (**h**, prAUC) for elastic net regression models trained on sample metadata and taxonomic level data. For **a-b** and **e**, each data point is an individual sample. For **b**, *p-*values represent Tukey multiple comparison correction following one-way ANOVA. Horizontal lines indicate the mean of each dataset. For **g-h**, each datapoint represents a single model iteration, horizontal lines indicate the mean of each dataset, and *p-*values represent Tukey multiple comparison correction following one-way ANOVA compared to metadata.

If baseline community structure strongly influenced Kp density, we expected colonization differences to mirror the pronounced vendor-level microbiome differences. However, mean Kp density did not differ substantially by vendor (**Fig. 1b**). Additionally, we did not observe large differences in Kp gut density based on the barrier of origin (**Supplementary Fig. 4a**). We next assessed Kp gut density as a function of individual sample dissimilarity. Projecting Kp density onto the ordination revealed no clear clustering by colonization density (**Supplementary Fig. 4b**). Next, we performed a correlation analysis between alpha diversity metrics and Firmicutes/Bacteroidetes (F/B) ratio and Kp gut density. Kp gut density did not significantly correlate with any metric, and all Spearman ρ values were < 0.25 (**Supplementary Fig. 4c**). Finally, we correlated Kp gut density with individual taxa relative abundance. Most correlations were weak and non-significant (**Supplementary Fig. 5**). Together, these analyses show that broad differences in baseline community structure do not explain Kp colonization density.

### Colonization outcomes are bimodal but remain poorly explained by conventional ecological features

Although no substantial differences between Kp gut colonization density were observed at the vendor or barrier level, colonization outcomes appeared bimodal. Hartigans’ dip test was used to assess the multimodality at each vendor stratum and supported a non-unimodal data distribution (*p*-value < 2.2 × 10^−16^). Bayesian Information Criterion favored a two-component model (**Fig. 1c**). We therefore repeated downstream analyses using a binary colonization outcome (low or high colonization). To this end, we binarized the data based on mean Kp gut colonization density for all samples (**Fig. 1d**). Only eight samples showed a posterior uncertainty > 0.2, (all “low colonization”, **Supplementary Fig. 6**), indicating high-confidence classification.

Following binarization, we compared gut community structure between the high and low colonization groups. Mapping low/high status onto the ordination revealed significant, but subtle, separation (1.5% of variation explained, **Fig. 1e**); however, no differences were detected at the vendor level (**Supplementary Fig. 7**). Next, we tested the association between alpha diversity metrics and F/B and high/low status. No significant differences in these metrics were detected between the high and low groups (**Supplementary Fig. 8**). Finally, we assessed the operational taxonomic unit (OTU) association network to determine assess relational ecological features of high/low samples. Overall, network analysis built on high- and low-colonization samples were similar (**Fig. 1f**), exhibiting no significant differences in modularity, edge density, or natural connectivity (**Supplementary Table 1**). This observation was not dependent on the vendor of origin (**Supplementary Fig. 9**). Thus, even after binarization, conventional ecological features remained minimally informative.

### 16S rRNA sequencing-based models poorly predict colonization status

Because univariate ecological metrics were minimally informative, we tested whether multivariate community composition better predicted colonization status. To directly test whether baseline microbiome composition contains predictive information about Kp colonization density, we next applied a supervised machine learning approach. Supervised elastic net regression models were trained on binary Kp colonization density data. Models trained on metadata exhibited low (mean < 0.7) areas under the receiver-operator characteristic curve (AUC) and area under the precision–recall curve (prAUC) (**Fig. 1f-g**). Consistently, none of the metadata features were found to be highly important for model performance (**Supplementary Fig. 10**). Interestingly, models trained on different taxonomic levels also performed poorly. Models trained on taxonomic features also performed poorly; although genus- and OTU-level models modestly outperformed metadata by prAUC, mean performance remained <0.7 (**Fig. 1f-g**), indicating poor model sensitivity and specificity at all levels.

### Higher-order ecological patterns are shared between mouse and human datasets

A longstanding and important question in gut microbial ecology research concerns the translatability of mouse model findings to humans. Although no study has been designed to explicitly address this question in the context of Kp colonization, we aimed to begin to address this knowledge gap. To this end, we leveraged a previously generated human 16S rRNA gene sequencing dataset^13^. After subsampling (see **Methods**), we trained species-specific elastic net regression models to predict Kp relative abundance and assessed cross-species performance. As expected, cross-species model performance was poor (RMSE > 2.9 for both models, **Fig. 2a**). Top predictive family-level features showed 0% directional concordance across species (**Fig 2b**.) We therefore focused on higher-order ecological features rather than taxa-level signals. In mouse samples, the gut microbial community structure was significantly associated with Kp relative abundance, but the effect size was extremely small (∼2% of variance, **Fig. 2c**). In human samples the gut microbial community structure was not significantly associated with Kp relative abundance, and the effect size was comparable to mice (**Fig. 2c**). Permutation of Kp relative abundance on ordination plots supported this finding, as Kp relative abundance was evenly distributed across the ordinations (**Supplementary Fig. 11**). Finally, Kp relative abundance was not associated with traditional ecology diversity metrics in either dataset (**Fig. 2d**).

**Figure 2.**
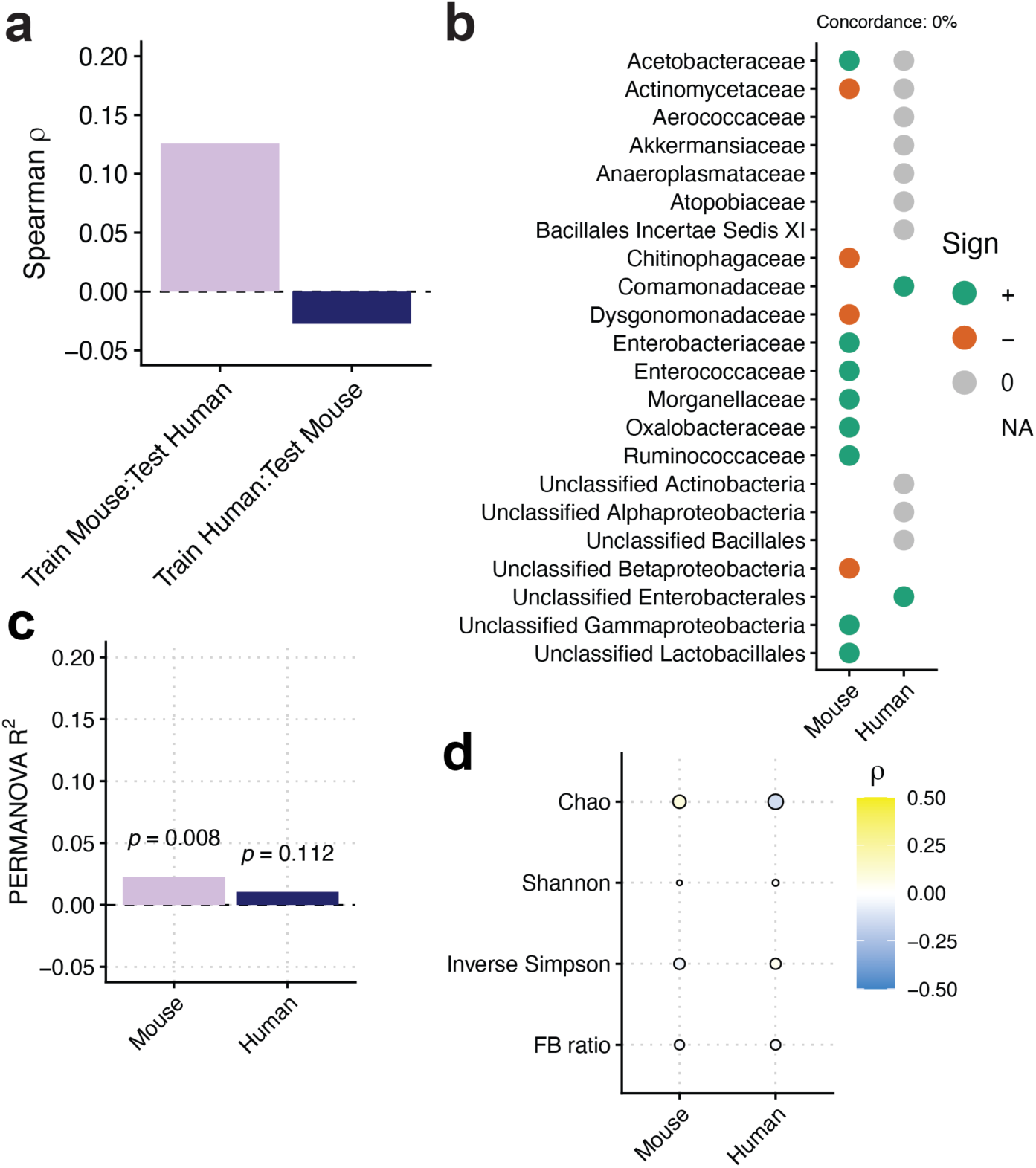
High-order ecological principles observed in mice are translatable to humans. Following subsampling (see **Methods**), an elastic net regression model was trained on family-level relative abundance data to predict logit-transformed Kp relative abundance in a species-specific manner, then tested cross-species (**a**). Sign concordance for the top 12 most important features in each model was compared (**b**). The x-axis of the concordance plot indicates the training dataset. PERMANOVA R^2^ values for logit transformed Kp relative abundance values as a function of sample dissimilarity calculated from center log ratio transformed family-level relative abundance values (999 permutations, **c**). Logit transformed Kp relative abundance correlated to α-diversity metrics and F/B (**d**).

Together, these analyses suggest that neither mouse nor human intact microbiomes contain a dominant compositional signature of Kp abundance, supporting the use of this model to study higher-order ecological principles. Importantly, poor transfer of taxonomic predictors between species does not necessarily imply that the underlying ecological relationship is species-specific. Instead, both datasets exhibited the same higher-order feature, wherein substantial variation in Kp abundance occurred without a dominant compositional signature. Thus, the conserved property was not the identity of taxa associated with Kp, but rather the limited explanatory power of community composition itself. This suggested that taxonomically distinct communities may converge on ecological states with similar consequences for Kp and motivated us to test whether community function better captured colonization-relevant variation.

### Kp fitness depends on microbiome integrity more than vendor-specific community composition

To test whether Kp fitness requirements were independent of gut community structure, we undertook a TnSeq study. Because the *in vivo* model imposes a narrow bottleneck^27^, we used an *ex vivo* approach, comparing fitness factors in *ex vivo* large intestinal contents from mice sourced from two different vendors. We also induced dysbiosis in samples from one vendor to compare to intact samples. Pre-inoculation communities differed markedly by vendor and dysbiosis status, and intact communities supported less Kp growth than dysbiotic contents (**Fig. 3a-b**). We identified 751 candidate fitness factors (|z-score| ≥ 1.25, FDR *p-*value ≤ 0.2), 501 of which were exhibited with lower fitness, and 250 that exhibited with enhanced fitness (**Supplementary Table 2**). Reduced-fitness mutants were enriched in intact communities, whereas increased-fitness mutants were enriched in dysbiotic contents (**Fig. 3c-e**). Consistent with a dominant effect of microbiome integrity, TnSeq reads clustered by intact versus dysbiotic status with many overlapping fitness factors intact samples (**Fig. 3f-g**). Next, we mapped mutant *z*-scores to the Kyoto Encyclopedia of Genes and Genomes^28, 29^ BRITE Database, limited to our Kp strain KPPR1 (organism code “kpt”). This analysis revealed that many similar pathways and protein families were required for fitness in intact communities but dispensable in dysbiotic contents (**Fig. 3h-k**). Together, these data suggest that the Kp fitness landscape is shaped primarily by whether the microbiome is intact, rather than by vendor-specific differences among intact communities.

**Figure 3.**
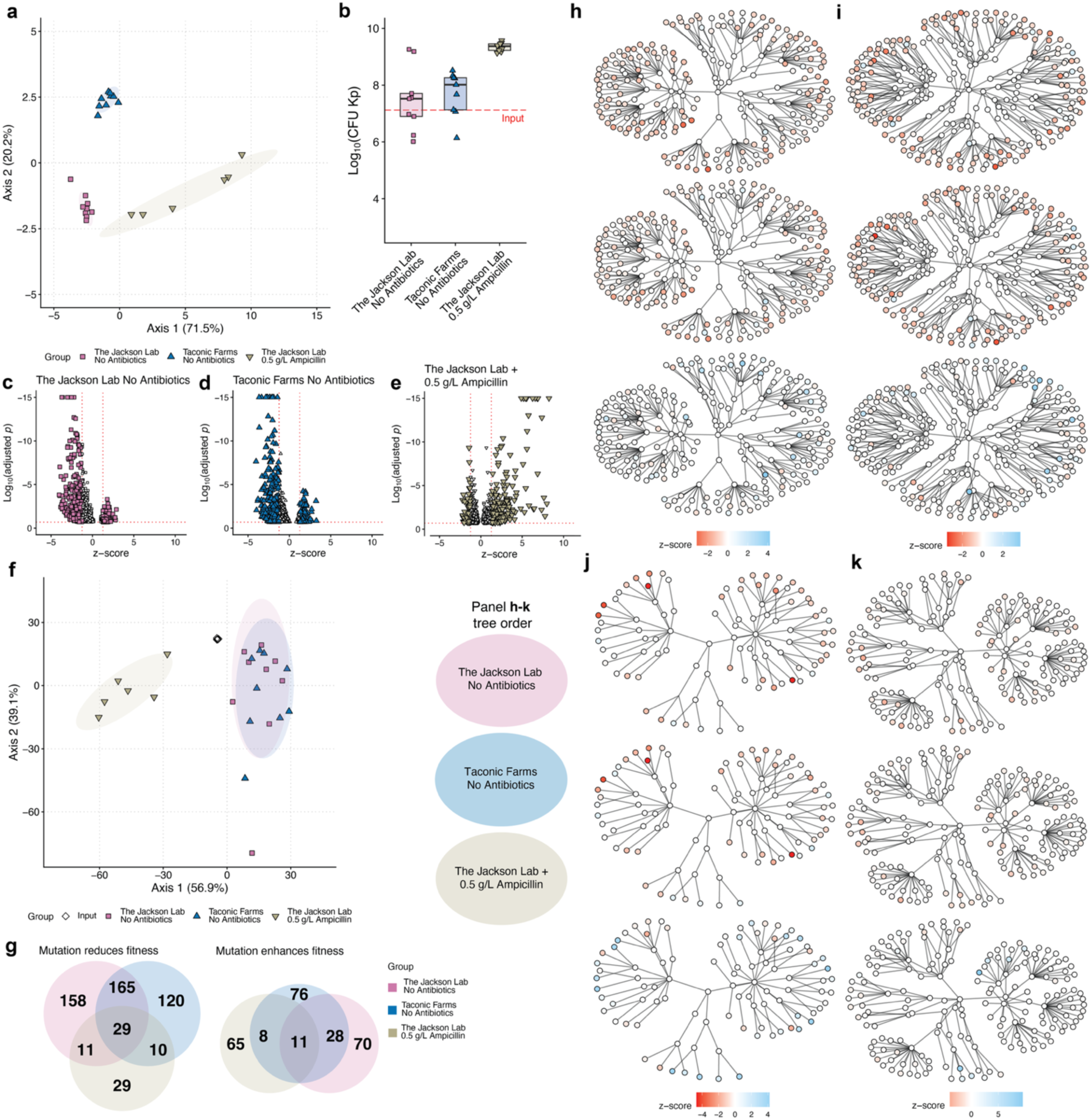
The Kp gut fitness landscape is determined by microbiome integrity rather than vendor-specific community composition. Pre-inoculation *ex vivo* homogenate was subjected to 16S rRNA gene sequencing to determine differences in fecal microbiome community structure. Robust Aitchison distance was used to assess the difference in β-diversity between groups (**a**). OTUs were used to measure dissimilarity. Kp transposon library density was measured after 48 hours (**b**), and resulting reads were mapped to the KPPR1 genome and summarized as *z*-scores from log_2_(FC_output/input_) values (**c-e**). Euclidean distance was used to assess the difference in β-diversity between groups (**f**). Overlaps in fitness factors identified in each condition are summarized in **g**. KPPR1 genes were annotated using Kyoto Encyclopedia of Genes and Genomes BRITE hierarchies and *z*-scores for each BRITE hierarchy parent (Orthologs and modules, **h**; Protein families: metabolism, **i**; Protein families: genetic information processing, **j**; Protein families: signaling and cellular processes, **k**). For **a-b**, **f**, each datapoint represents an individual sample. For **c-e**, each datapoint represents an individual gene, and red dotted lines indicate FDR *p*-value (≤ 0.2) and |z-score| (≥ 1.25) cutoffs. For **h-k**, each node and edge represent increasing levels of granularity and terminal nodes are filled based on z-score.

### Microbiome functional state tracks colonization outcome

As community composition alone inadequately explained colonization density and fitness, we profiled microbial transcripts to identify functions associated with colonization outcome. 42 samples were selected for bulk microbial RNAseq and resulting reads were taxonomically assigned using MetaPhlAn and mapped using HUMAnN^30^ and the UniRef90 database. Samples were selected to match the sex, vendor, and colonization density distribution in **Fig. 1** (**Supplementary Fig. 12**). RNA-derived taxonomic profiles agreed with 16S rRNA gene sequencing findings (**Supplementary Fig. 13**). Given that diverse taxa often encode conserved functions^31^, we expected a lower degree of dissimilarity between samples based on metabolic pathway relative abundance compared to taxonomic data. Indeed, as samples did not cluster as strongly by vendor based on metabolic pathway relative abundance (15% of variance explained, **Fig. 4a** versus 52% of variance explained, **Supplementary Fig. 13a**). Pathway profiles showed only minimal separation by high/low status (**Fig. 4b**), suggesting that global functional differences are highly dimensional and/or restricted to a subset of differential metabolic pathways. Therefore, we focused on individual pathways associated with Kp colonization density. We then selected pathways with |ρ| > 0.2 and regressed colonization density against pathway relative abundance, correcting for biological sex and vendor or origin. 52 pathways (19 positive, 33 negative) were correlated with Kp density (**Fig. 4c-d**). Finally, we segregated these pathways into high and low confidence bins. “High confidence” pathways had ≥75% of gene families with a ρ value that were directionally consistent with the pathway ρ (**Supplementary Fig. 14**). 20 were considered high confidence by this standard (**Fig. 4c-d**).

**Figure 4.**
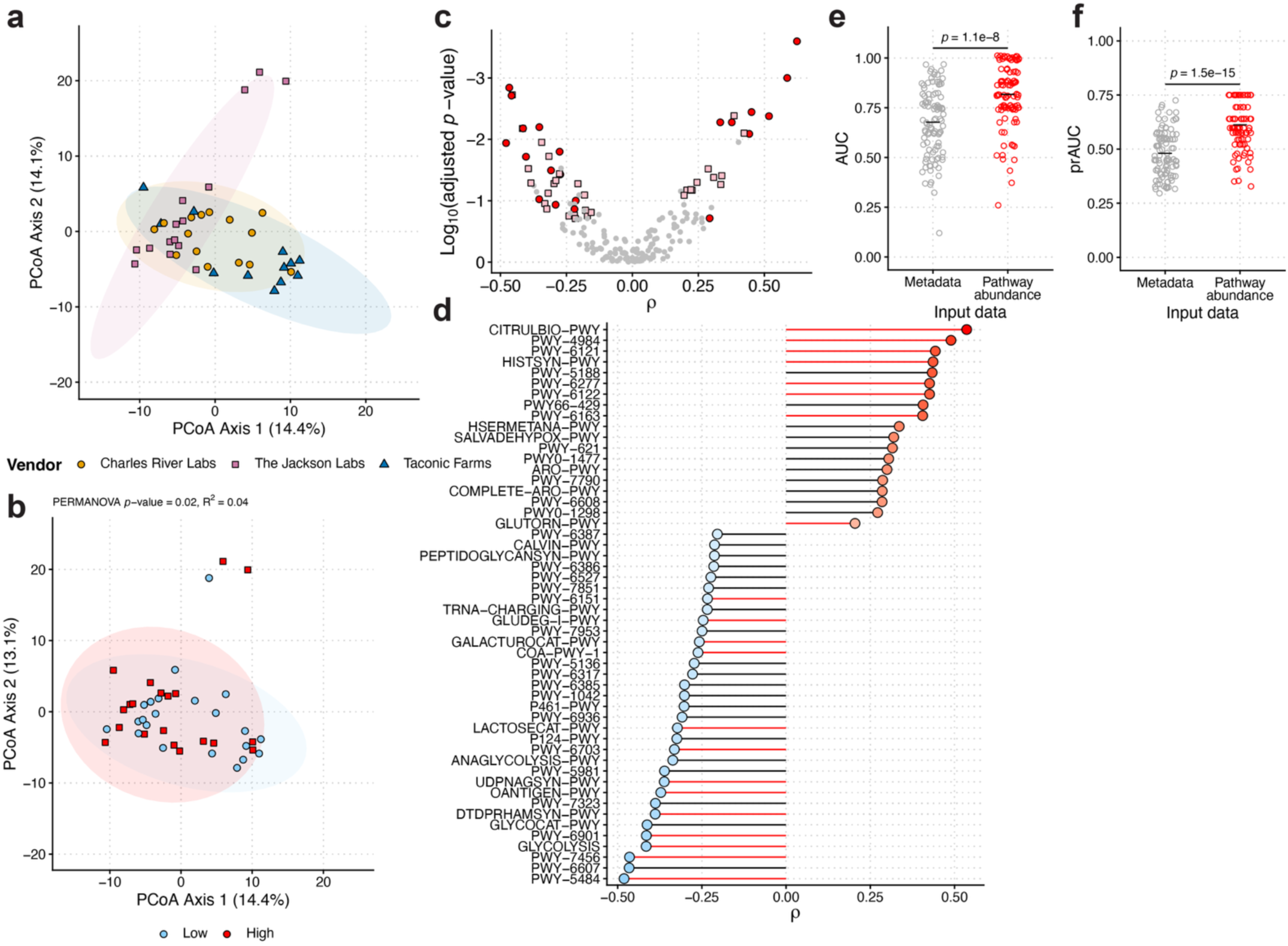
Gut microbial metatranscriptomics reveals metabolic pathways associated with Kp colonization success. Post-inoculation large intestinal contents from mice sourced for comparative colonization experiments were subjected to bulk RNAseq. Taxonomic profiles were constructed from RNAseq data to determine differences in gut microbial community structure (robust Aitchison distance, genus relative abundance, **a**). Samples were classified as “high” and “low” colonization groups, as per Fig. 1d. These groups were permutated onto the ordination plot from Fig. 1a and PERMANOVA (1,000 permutations) was used to assess differences between the “high” and “low” groups (**b**). Relative abundances of MetaCyc metabolic pathways were correlated to microbiologically assessed Kp gut density in each sample (**c**), and 52 pathways were determined to be significantly correlated (Spearman ρ, Benjamini-Hochberg adjusted *p-*value ≤ 0.2, **d**). AUC (**e**) and prAUC (**f**) for elastic net regression models trained on sample metadata and metabolic pathway abundance data. For **a-b**, each data point is an individual sample. In **c**, each datapoint is a metabolic pathway, dark red circles indicate significantly correlated, high confidence metabolic pathways, pink squares indicate significantly correlated, low confidence metabolic pathways, and grey circles indicate non-significant correlations. In **d**, stem color indicates high (red) versus low (black) confidence. For **e-f**, each datapoint represents a single model iteration, and horizontal lines indicate the mean of each dataset, and *p-*values represent Student’s *t*-test.

### High colonization is associated with a respiration-permissive, less fermentative gut environment

Interrogation of the 52 correlated pathways revealed some general themes regarding functions associated with colonization outcomes. Negatively correlated pathways are dominated by saccharolytic and glycolytic energy metabolism, including multiple glycolytic variants (ANAGLYCOLYSIS-PWY, GLYCOLYSIS, PWY-5484, PWY-1042), degradation of dietary and host-derived carbohydrates (PWY-6527, LACTOSECAT-PWY, GALACTUROCAT-PWY, GLYCOCAT-PWY, PWY-6901), and the Bifidobacterium shunt and hexitol fermentation pathways (P124-PWY, P461-PWY). In contrast, pathways positively associated with Kp density supported amino-acid biosynthesis (GLUTORN-PWY, CITRULBIO-PWY, HISTSYN-PWY, HSERMETANA-PWY, ARO-PWY, COMPLETE-ARO-PWY, PWY-6163), nucleotide metabolism (PWY-6121, PWY-6122, PWY-6277, PWY-7790, SALVADEHYPOX-PWY, PWY0-1298 PWY-6608), nitrogen handling (PWY-4984), and cofactor production (PWY-5188), consistent with a more respiration-permissive metabolic state characterized by enrichment of respiratory cofactors and cellular building blocks. Ethanolamine utilization (PWY0-1477) was also positively associated with Kp density, suggesting increased availability of host-derived carbon and nitrogen sources. Overall, the pattern supported by these 52 pathways is that low colonization is associated with a glycolytic, fermentation-oriented microbiome, whereas high colonization is associated with a community with increased amino-acid and nucleotide anabolism, urea/nitrogen recycling, and cofactor/tetrapyrrole biosynthesis, consistent with a more respiration-permissive ecosystem.

Additionally, a “Pathway contribution” score was calculated for each taxon-pathway combination. Most of the pathway contributions in our dataset were not assigned to a specific taxon; however, the taxa with the highest degree of contributions to pathways correlated with Kp gut density were *Lactobacillus* spp. and *Akkermansia muciniphila* (**Supplementary Fig. 15**).

One nuance of HUMAnN is the reference database used to assign sequences to gene families. In our initial analysis, we chose to use the UniRef90 database, as this database yields higher-confidence assignments of gene families, and thus, metabolic pathways, which is why we used this database for our primary analysis. One downside to using this database is that the more stringent protein sequence clustering results in lower mapping and integration rates compared to the less stringent UniRef50 database. Thus, we decided to re-analyze our data using the UniRef50 database.

Commensurate with their difference in stringency, we observed a high relative abundance of unmapped reads (53.9 ± 8.6%) when using the UniRef90 database compared to the UniRef50 database (41.8% ± 5.5%, unpaired *t-*test *p*-value < 0.0001). Using the same statical approach as before, we identified 46 pathways significantly correlated (Benjamini-Hochberg adjusted *p-*value < 0.2) with Kp gut density (**Supplementary Fig. 16**). Of these 46, 13 were overlapping between the two datasets (**Supplementary Table 4**), and effect directions were broadly concordant across databases. Importantly, the same higher-order metabolic pattern emerged despite differences in sequence-clustering stringency. Glycolytic, carbohydrate-catabolic, and fermentative pathways were again associated with lower Kp density, whereas nitrogen metabolism, nucleotide biosynthesis, TCA-associated functions, and cofactor metabolism were associated with higher density. UniRef50 therefore increased pathway resolution without altering the central ecological interpretation that fermentative community activity tracked colonization resistance, whereas a more biosynthetically active and respiration-permissive state tracked Kp expansion. The consistency of this signal across annotation strategies argues that the inferred functional axis is not an artifact of database choice.

Another nuance of HUMAnN is that it uses a conservative algorithm for identifying metabolic pathways active in a sample-set. Generally speaking, HUMAnN only selects pathways with high coverage, relatively high abundance, and prunes potentially redundant pathways. To determine whether biologically meaningful, through lower confidence, pathways were being missed by the HUMAnN-restricted UniRef90-based analysis, we next leveraged a reverse annotation approach. To this end, we limited our gene family dataset to those from pathways that did not pass HUMAnN’s internal filters and reconstructed pathways from these gene families. Then, we applied a text-based heuristic to remove clearly implausible functions for this system (engineered constructs, photosynthetic/light-dependent and strongly plant-specific pathways, and highly serotype-specific O-antigen and exotic antibiotic biosynthetic clusters). On this filtered background, we ranked gene families by their association with Kp gut density and performed gene set enrichment analysis using these non-HUMAnN pathways as candidate sets (**Supplementary Fig. 17**). This analysis independently recovered the same metabolic organization. Gene families associated with lower Kp density were enriched for fermentative, glycolytic, and lipid-associated functions, whereas those associated with higher density were enriched for amino-acid and nucleotide biosynthesis.

The repeated appearance of palmitate, oleate, and branched-chain fatty acid biosynthesis and β-oxidation pathways is consistent with a model in which gut microbial communities that maintain diverse membrane-lipid remodeling and fatty-acid catabolic capabilities are negatively associated with Kp gut density. Likewise, the negative enrichment of Entner-Doudoroff glycolysis, glycerol-to-butanol fermentation, and mixed fermentative routes supports the glycolytic and carbohydrate-degradation signals identified in the HUMAnN pathway set. The positively enriched arginine and lysine biosynthesis and UMP biosynthesis pathways mirror the positive association between amino-acid and nucleotide metabolism (e.g., citrulline/ornithine pathways) and Kp gut density identified in the HUMAnN pathway set. Thus, analyses performed at the HUMAnN pathway level, with an alternative UniRef database, and through gene-family-based enrichment converged on the same ecological contrast. This convergence supports a model in which Kp density is associated with a distributed community functional state rather than with any single annotated metabolic pathway.

Finally, we trained supervised elastic net regression models that were trained on metabolic pathway data. Given the substantially smaller sample set, training data was limited to vendor of origin, barrier of origin, biological sex, and the relative abundance of the 20 “high-confidence” metabolic pathways identified in UniRef90-based approach to avoid overfitting. Across resamples, models trained on pathway features exhibited consistently stronger performance than models trained on metadata for the sample subset. Pathway-based models achieved significantly higher mean AUC (**Fig. 4e**) and mean prAUC (**Fig. 4f**). Of note, pathway-trained models also outperformed microbial gut community-structure trained models (**Fig. 1g-h**). Interestingly, permutation-based feature importance estimates were frequently near zero for individual pathways (**Supplementary Fig. 18**), consistent with redundancy among correlated functional features, which reduce the apparent impact of removing any single predictor. The weak importance of individual features, despite improved overall model performance, further suggests that predictive information is distributed across correlated microbial functions rather than encoded by a single dominant pathway. Together with the concordant pathway analyses above, these findings support the existence of a community-level functional state that is more informative of Kp colonization outcome than taxonomic composition alone.

### KPPR1 transcriptional programs mirror the gut metabolic state

Next, we analyzed the transcripts that were mapped to the KPPR1 genome. Overall, read mapping significantly correlated with gut density (**Fig. 5a**). We therefore restricted transcript-level analyses to high-colonization samples (N = 20), as the correlation between read mapping and gut density suggests a strong compositional effect. Of the 5,081 total genes in the KPPR1 genome, we detected expression of 4,411 (86.8%) genes in at least one sample. Distribution of gene expression across the genome was largely uniform, with some stretches of high or low expression (**Supplementary Fig. 19**). Canonical virulence loci were not among the most highly expressed genes (**Supplementary Fig. 20**); however, many of these genes were microbiome-dependent fitness factors in our TnSeq study (**Supplementary Fig. 21**), suggesting some dissociation between level of gene expression and fitness.

**Figure 5.**
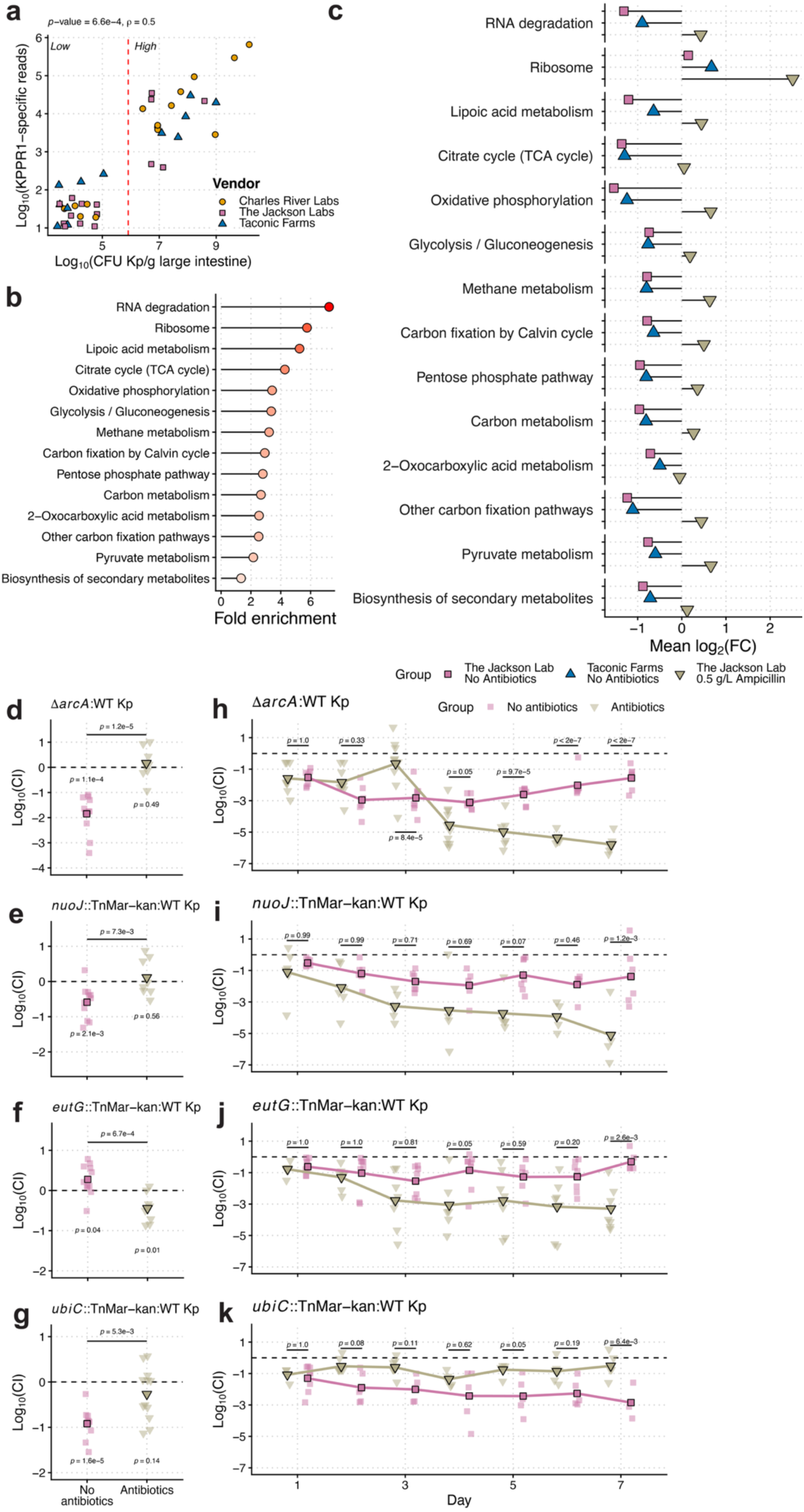
Kp transcriptional programs show that oxidative respiration coupled to active carbon flux dictate colonization success in an intact microbiome. Post-inoculation large intestinal contents from mice sourced for comparative colonization experiments were subjected to bulk RNAseq and KPPR1-mapped transcripts were subjected to analysis. Transcript mapping was significantly correlated with Kp gut density (**a**). Each data point is an individual sample, and the vertical red line indicates the mean for all samples from Fig. 1b, which was used to bin samples into “high” and “low” colonization groups. Enrichment analysis based on the KEGG pathway annotations for KPPR1, and fold enrichment was calculated as [(number of highly expressed genes in a pathway)/(number of highly expressed genes)]/[(number of total genes in a pathway)/(number of genes in all pathways)] (**b**). Log_2_(FC_output/input_) values from TnSeq studies for these pathways are in **c**. Only significantly enriched pathways (Benjamin-Hochberg corrected *p*-value ≤ 0.2) are shown. WT KPPR1 was competed with Δ*arcA* (**d**), *nuoJ*::TnMar-kan (**e**), *ubiC*::TnMar-kan (**f**), or *eutG*::TnMar-kan (**g**) in a 1:1 ratio in *ex vivo* large intestinal contents from six-to-eight-week-old C57BL/6J mice from barrier RB07 (The Jackson Labs) with and without antibiotic treatment in anaerobic conditions. Bacterial burden was measured after two days, and log_10_ competitive index of the mutant strain compared to the WT strain was calculated for each mouse strain (N = 6-11 per group). Six-to-eight-week-old C57BL/6J mice from barrier RB07 (The Jackson Labs) were colonized with 10^8^ CFUs of WT KPPR1 was competed with Δ*arcA* (**h**), *nuoJ*::TnMar-kan (**i**), *ubiC*::TnMar-kan (**j**), or *eutG*::TnMar-kan (**k**) with and without antibiotic treatment in a 1:1 ratio. Fecal bacterial burden was measured daily, and log_10_ competitive index of the mutant strain compared to the WT strain was calculated for each mouse strain (N = 8-10 per group). For **d-g**, each datapoint is individual mouse, and the large symbol connected indicates the mean each dataset, and *p-*values represent unpaired student’s *t*-test. For **h-k**, each datapoint is individual mouse, and the large symbol connected by lines indicates the mean each dataset, and *p-*values represent Tukey’s post-hoc multiple comparison test following two-way ANOVA.

To identify important biological functions, we performed an enrichment analysis based on the KEGG pathway annotations for KPPR1. Enrichment was categorized as a pathway that contained a significantly (FDR *p*-value ≤ 0.2) higher proportion of highly expressed genes (mean expression z-score ≥ 2, expression detected in ≥ 50% of samples, N = 205) than would be expected by chance for all pathways annotated in KPPR1. Pathway enrichment analysis of highly expressed genes identified a program enriched for oxidative respiration and active carbon flux, consistent with growth in a nutrient-accessible gut environment rather than metabolic quiescence or generalized stress (**Fig. 5b**). These findings were corroborated with our TnSeq study (**Fig. 5c**). To test whether the respiratory and carbon-utilization programs highlighted by our analyses reflect microbiota-dependent or host-preserved determinants of Kp gut fitness, we performed *ex vivo* and *in vivo* competition assays with *arcA*, *nuoJ*, *eutG*, and *ubiC*. The *arc, nuo,* and *ubi* loci were fitness factors in our TnSeq study, where the *eut* locus was not (**Supplementary Fig. 22**). ArcA regulates adaptation to anaerobic metabolism, NuoJ is part of respiratory complex I, EutG supports ethanolamine utilization, and UbiC contributes to ubiquinone biosynthesis. In *ex vivo* anaerobic large-intestinal contents, *arcA* and *nuoJ* exhibited microbiome-dependent fitness defects, whereas *in vivo* both mutants showed strong defects in intact and disrupted microbiomes, indicating that host-associated features preserve energetic constraints identified by TnSeq and RNA-seq after antibiotics (**Fig. 5d-e, h-i**). The *arcA* phenotype was complemented *in trans* (**Supplementary Fig. 23**). *eutG*, which showed limited support across the broader *eut* locus, was largely dispensable *ex vivo* in intact microbiota but deleterious after antibiotic treatment; similarly, it’s *in vivo* defect was modest in intact microbiomes and greater after disruption (**Fig. 5f, j**). In contrast, *ubiC* remained microbiome-dependent in both settings (**Fig. 5g, k**).

These phenotypes revealed distinct classes of environmental dependence. The strong *arcA* and *nuoJ* defects in both intact and antibiotic-treated mice indicate that energetic constraints identified in the intact microbiome remain important *in vivo* even after community disruption, consistent with contributions from host-associated features not preserved in the anaerobic *ex vivo* system. In contrast, *ubiC* showed a microbiome-dependent requirement in both settings, identifying ubiquinone biosynthesis as a fitness determinant imposed specifically by the intact community. *eutG* exhibited the opposite pattern, becoming more important after microbiome disruption, consistent with increased access to substrates liberated in the disrupted gut environment. Thus, these genes do not simply represent independent gut fitness factors.

### Gut environmental perturbation promotes sustained high-density Kp colonization

Our metatranscriptomic and genetic analyses implicated respiratory metabolism as a determinant of Kp fitness in the gut. We therefore hypothesized that manipulating the intestinal environment to increase respiratory opportunity would promote Kp colonization in an otherwise restrictive microbiome. To test this, we colonized Charles River (barrier H44) mice with Kp and stratified animals into high- and low-colonization groups based on fecal bacterial density one day after inoculation. Low-colonization mice were subsequently assigned to mock treatment or a combination of low-dose dextran sulfate sodium (DSS), nitrate, and fumarate, while high-colonization mice served as untreated comparators (**Fig. 6a, Supplementary Fig. 24a**). This approach allowed us to determine whether environmental perturbation altered the persistence of established Kp populations.

**Figure 6.**
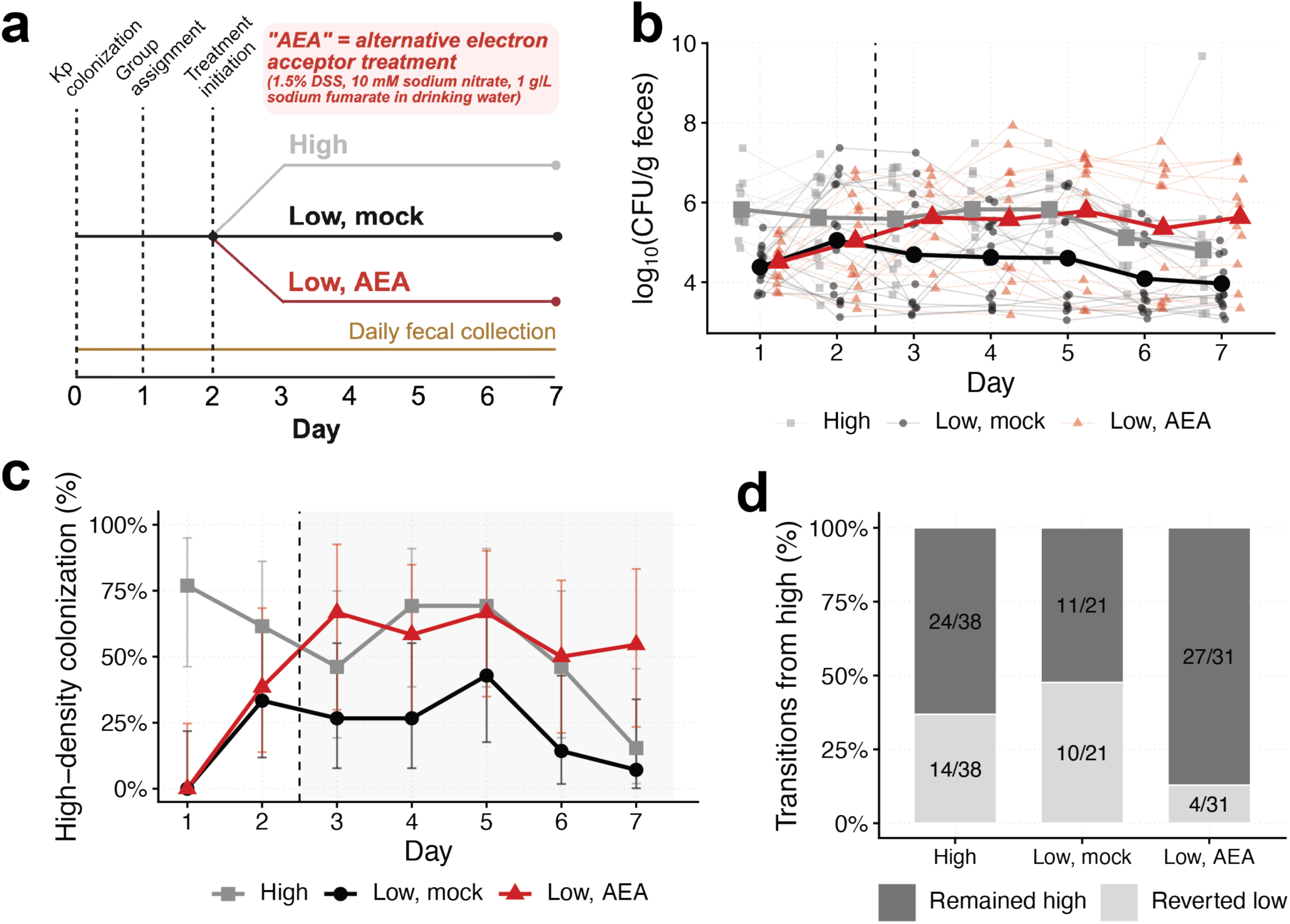
Intestinal environmental perturbation promotes sustained high-density Kp colonization. Six-to-eight-week-old C57BL/6NCrl mice (barrier H44) were colonized with Kp and stratified into high- and low-colonization groups one day after inoculation. Low-colonization mice were subsequently mock-treated or administered low-dose DSS, nitrate, and fumarate in drinking water, while high-colonization mice served as untreated comparators (**a**, N = 13 high/untreated, N = 15 low/mock, and N = 13 low/treated mice). Fecal Kp density was monitored over seven days, with days 3-7 as the treatment-response period (**b**). The vertical dashed line indicates treatment initiation. The proportion of mice exhibiting high-density colonization (≥10^5.5^ CFU/g) was calculated for each day and compared between groups (**c**). Consecutive-day high-to-high and high-to-low colonization transitions were quantified to assess colonization-state stability (**d**). Panel **a** was created in BioRender. Lab, V. (2026) https://BioRender.com/rygqr1g. For **b**, individual mouse trajectories and group means with 95% confidence intervals are shown and the day 7 *p*-value represents Welch’s unpaired *t*-test. For **c**, symbols indicate observed proportions, and the odds ratio was calculated using a binomial generalized estimating equation (GEE) adjusted for experimental replicate, categorical day, and day 2 Kp density, with mouse as the repeated-measures cluster. For **d**, high-to-low transitions were calculated from consecutive observed days (day 2 to day 7), and adjusted odds ratios were estimated using mouse-clustered binomial GEE accounting for experimental replicate and day. Transition denominators represent observed consecutive-day pairs rather than independent animals. Missing observations were excluded from the relevant comparisons.

Prior to the treatment-response period, Kp density was comparable between low/mock and low/treated mice (**Fig. 6b, Supplementary Fig. 24b**, day 2: 5.05 and 5.03 log_10_ CFU/g, respectively). However, during days 3–7, bacterial density remained comparatively elevated in treated mice while gradually declining in mock-treated controls (**Fig. 6b**). By day 7, Kp density was approximately 46-fold greater in treated mice compared with mock controls (5.63 versus 3.97 log_10_ CFU/g). Relative to day 1, treated mice exhibited a mean increase of 1.19 log_10_ CFU/g, whereas mock-treated mice exhibited a mean decrease of 0.41 log_10_ CFU/g (**Supplementary Fig. 24c**). Interestingly, untreated high-colonization mice also exhibited declining Kp density toward the end of the experiment, suggesting that naturally occurring high-density colonization was not uniformly maintained (**Fig. 6b, Supplementary Fig. 24d**).

We next asked whether treatment altered the probability of occupying a high-colonization state. To this end, we classified longitudinal observations using a threshold of ≥10^5.5^ CFU/g. Across the treatment period, treated mice exhibited significantly greater odds of high-density colonization than mock-treated mice after accounting for experimental replicate, time, baseline density, and repeated measurements (OR = 6.19, 95% CI = 1.65-23.18, *p* = 0.0068; **Fig. 6c**). By day 7, 54.5% of treated mice exceeded this threshold, compared with 7.1% of mock-treated mice (**Supplementary Fig. 24d**, Fisher’s exact test, *p* = 0.021). Notably, only 15.4% of high-colonization mice remained above this threshold at the same time point, and this conclusion was maintained across a degress of colonization thresholds (**Supplementary Fig. 24e**).

To distinguish increased entry into the high-colonization state from enhanced persistence within that state, we analyzed consecutive-day transitions. Treatment did not significantly increase the odds of transitioning from low to high colonization. Rather, treated mice exhibited fewer high-to-low transitions than either mock-treated or naturally high-colonization mice (12.9%, 47.6%, and 36.8%, respectively; **Fig. 6d, Supplementary Fig. 24f**). After accounting for experimental replicate, time, and repeated observations, the odds of reverting to low colonization were significantly lower in treated mice than naturally high-colonization controls (OR = 0.21, *p* = 0.03), whereas mock-treated mice did not differ significantly from naturally high controls. Together, these findings demonstrate that environmental perturbation promotes sustained Kp colonization, supporting a model in which colonization outcome depends on the physiological conditions encountered by the pathogen. Collectively, our study data demonstrates that the requirements for Kp fitness change with environmental context and reflect overlapping microbiome- and host-derived constraints (**Fig. 7**).

**Figure 7.**
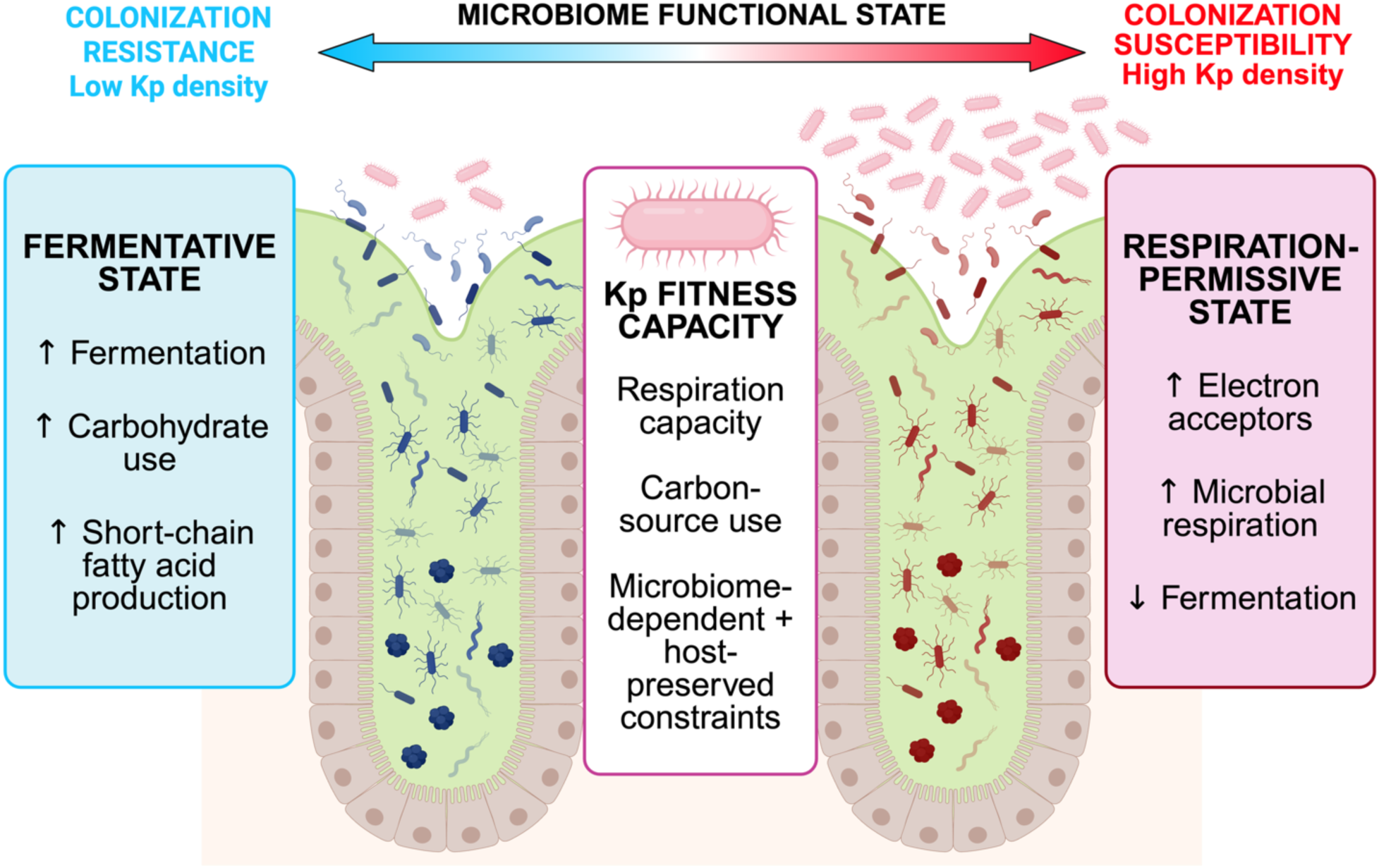
Microbiome functional state governs Kp colonization resistance. Our data support a model in which Kp colonization density is shaped by microbiome functional state rather than by dominant taxonomic predictors. Low-density communities were associated with fermentative metabolism, carbohydrate utilization, and short-chain fatty acid production, consistent with colonization resistance. In contrast, high-density communities were associated with a respiration-permissive state marked by increased electron acceptor availability, microbial respiratory activity, and reduced fermentation. Across these states, Kp fitness depended on respiratory capacity, carbon-source use, and pathways constrained by both the microbiome and host environment, highlighting conserved higher-order ecological principles that structure colonization outcomes. Created in BioRender. Lab, V. (2026) https://BioRender.com/d2ewf3k.

## Discussion

Our data suggest that taxonomically distinct microbiomes can generate similar colonization fitness landscapes for Kp, consistent with functional redundancy across gut communities^31^. Broadly, these findings support a model in which colonization resistance is not an intrinsic property of the microbiome alone, but an emergent property of the interaction between community function and pathogen physiology. Taxonomically distinct communities can converge on similar metabolic states, while the consequence of those states depends on whether the colonizing bacterium possesses the factors required to exploit available nutrients and respiratory opportunities or withstand environmental constraints. This framework helps reconcile why large differences in community composition were poorly informative for colonization, whereas community functional profiles were more predictive and intact communities imposed overlapping bacterial fitness requirements across distinct microbiota. Colonization outcome therefore reflects the interaction between the ecological state generated by the resident community and the fitness capacity of the colonizing strain. In this model, neither microbiome composition nor pathogen genotype is sufficient to predict colonization success in isolation.

Our perturbation experiment extends this framework by showing that the gut environment can influence colonization after a Kp population has already become established. Despite comparable pretreatment densities, low-colonization mice receiving DSS, nitrate, and fumarate maintained higher bacterial burdens and had greater odds of high-density colonization than mock-treated controls. Our transition analyses suggest that this effect was more closely associated with persistence within a high-density state than with increased entry into that state. Moreover, mice initially classified as naturally high colonizers often declined toward lower densities during follow-up. These observations argue against viewing high and low colonization as fixed properties determined at the initial encounter between the pathogen and microbiome. Rather, colonization density remains responsive to changing environmental pressures, and the processes governing the transition to high-density carriage may differ from those governing its maintenance.

This distinction also informs the interpretation of the bimodal colonization distribution observed in our initial experiments. Although colonization outcomes separated into high- and low-density categories, the longitudinal data indicate that individual animals can move between these categories. Thus, population-level bimodality may not necessarily imply two stable ecological equilibria. Instead, colonization-state occupancy may reflect a balance between pathogen expansion and the environmental pressures favoring population restriction. This result also provides an experimental complement to the metabolic associations and pathogen fitness analyses. Low Kp density was associated with fermentative and carbohydrate-catabolic community functions, whereas high density tracked with nitrogen metabolism, biosynthetic activity, and functions compatible with greater respiratory opportunity. In parallel, *ex vivo* TnSeq identified overlapping fitness requirements across compositionally distinct intact microbiomes, and mutant competition experiments demonstrated that the importance of respiratory regulation, electron transport, and substrate utilization depended on microbiome integrity and the *in vivo* environment. The combined evidence is consistent with a model in which the functional state of the gut sets energetic constraints that Kp must satisfy to maintain high population density.

This framework has implications for microbiome-based decolonization. Engraftment of a therapeutic consortium may be insufficient if the resulting community does not establish a functional state that constrains the targeted pathogen, whereas taxonomically distinct communities could provide similar protection if they generate equivalent metabolic pressures. Conversely, the same community state may not restrict all potentially colonizing strains equally if strains differ in the fitness requirements necessary to exploit that environment. As donor-derived microbiota therapies show variable efficacy across studies and donors, our findings suggest that this variability may reflect differences in the ability of transplanted communities to restore a conserved colonization-resistant functional state. Notably, our validation suggests that this state includes overlapping microbiota- and host-derived pressures, which may persist even after microbiome disruption. Our model suggests that the ecological determinants of high-density colonization should be considered in terms of both the probability of occupying a given state and the stability of that state over time.

More broadly, our findings help explain why opportunistic pathogen carriage can occur in microbiomes without overt signs of dysbiosis. A community can appear compositionally intact yet differ in functions relevant to bacterial growth, while shifts in nutrient use, respiratory opportunity, or host-derived constraints could support pathogen expansion without wholesale community collapse. The marked decline in density among some initially high-colonizing mice also cautions against interpreting a single fecal measurement as a stable colonization phenotype. Longitudinal sampling may therefore be important when relating microbiome features to pathogen burden, treatment response, and subsequent infection risk. Our mouse-human comparison further supports the broader relevance of looking beyond taxonomic signatures, although the shared weakness of compositional associations does not establish that identical metabolic mechanisms determine colonization in both hosts.

A technical note from our work is that our 16S rRNA gene sequencing sensitivity data clearly show that a culture-based approach is favorable for measuring Kp colonization in an intact microbiome, as there were several low-colonization samples where Kp reads were not detected despite culture-based confirmation of colonization (**Supplementary Fig. 25**). Interestingly, we observed a similar phenomenon in humans, wherein many samples had no detectable Kp reads despite culture-based confirmation^13^. This raises questions about the usability of 16S rRNA gene sequencing as a high-confidence molecular approach to detect Kp, and potentially other opportunistic pathogens, in a healthy gut microbiome compared to culture-based techniques. This suggests that molecular techniques may suffer from high false-negative rates, which is in accordance with other studies^32^, underestimation of true colonization rates, and therein, true infection risk.

Our study is not without limitations. First, as this is a 16S rRNA gene sequencing-based study, we inherently miss more complex features of the microbiome, and our transcriptomic interrogation is limited to a smaller sample set, which may bias our findings toward positive results. A larger transcriptomic study of Kp gut colonization may refine our findings. Second, we limited our analyses in the mouse to a single Kp strain. Given the breadth of the genetic diversity within the *K. pneumoniae* species complex, it may be the case that the conclusions drawn from this study are not translatable to other Kp strains. Third, our model of choice (6-to-8-week-old specific pathogen free C57BL/6 mice) represents a state of optimal health and highly controlled environmental exposures. Thus, our findings may not be generalizable to models that represent an unhealthier state or biologically relevant environmental exposures. Finally, the perturbation intervention combined low-dose DSS with nitrate and fumarate. DSS can alter epithelial and inflammatory physiology, while the supplied compounds may affect both Kp and other community members. As such, these experiments do not directly assess the benefit of these exact alternative electron acceptors or demonstrate increased Kp respiratory flux, but rather, are supportive of our overall model. Ideally, future studies combining alternative -omics approaches, additional longitudinal sampling, modulation of health status and environmental exposures, and integration of Kp genetics will define the factors that most strongly influence Kp colonization. Moreover, experimental validation with defined microbial communities is necessary to convert associative signatures into mechanistic understanding and to guide the rational design of targeted microbiome-based interventions to reduce colonization density and infection risk.

Together, these findings support a model wherein colonization resistance is a continuously maintained ecological constraint rather than a static attribute of community composition. Identifying how microbial community function, host-derived conditions, and pathogen fitness capacity jointly determine the stability of colonization will provide a mechanistic basis for therapies designed not simply to change the microbiome, but to make sustained opportunistic pathogen colonization less favorable.

## Methods

### Ethics statement

This study was performed strictly in accordance with the recommendations in the *Guide for the Care and Use of Laboratory Animals*^33^. The Indiana University Institutional Animal Care and Use Committee approved this research (protocols #22114 and #25101, PI: Jay Vornhagen). Murine intestinal contents used for *ex vivo* TnSeq experiments were collected from experiments approved by The University of Michigan Institutional Animal Care and Use Committee (protocol #PRO00007474, PI: Michael A. Bachman).

### Material, media, and bacterial strains

All chemicals and reagents were purchased through Sigma-Aldrich unless otherwise indicated. *K. pneumoniae* KPPR1^34^ and mutants were cultured in Luria-Bertani (LB, Miller Broth, Thermo Fisher Scientific) at 37° C with shaking or at 27° C on LB-agar with appropriate antibiotics. Generation of the isogenic ArcA mutant and complement strain and the *ubiC*, *nuoJ,* and *eutG* transposon mutants are described elsewhere^35, 36^.

### Kp gut colonization model

Six- to 8-week-old mice (C57BL/6J, Taconic C57BL/6NTac, and C57BL/6NCrl) were used for the colonization model, as previously described with minor modifications^22, 37^. KPPR1 was cultured in LB broth overnight at 37° C with shaking. Overnight Kp cultures were pelleted, resuspended, and diluted in sterile phosphate-buffered saline (PBS). A pre-inoculation fecal pellet was collected from each mouse immediately before inoculation with 10^8^ CFU KPPR1 in 250 μL. Mice were euthanized 48 hours post-inoculation, and large intestinal contents were collected, weighed, and homogenized in sterile PBS. Tissue homogenates were dilution plated on LB-agar at 27° C with 30 mg/L rifampicin to determine Kp load. For competitive infections, competitions were conducted at a 1:1 mix of WT to mutant strain. Fecal samples were collected up to 7 days post-inoculation. For gut environmental perturbation experiments, mice were colonized as above, then stratified into “high” or “low” groups based on day 1 colonization outcomes. Stratification was performed to yield an approximately 1:2 ratio of high and low groups. Then, ½ of the low group was randomly assigned to the treatment (1.5% DSS, 10 mM sodium nitrate, 1 g/L sodium fumarate in drinking water) or mock (standard water) study arms, ensuring equal distribution of gut density between arms. Water consumption, body weight, and stool consistency were monitored throughout the experiment. Mice with no fecal Kp detected at day 2 were excluded from the study. Fecal samples were collected up to 7 days post-inoculation. After indicated experimental timing, mice were euthanized and large intestinal contents were collected. Feces and large intestinal contents were homogenized and centrifuged, then the supernatant was serially diluted for cross-plating on rifampicin (30 mg/L, selects all Kp) and kanamycin (40 mg/L, selects mutant Kp) to assess bacterial load and competitive index. All animals were monitored daily for signs of distress, including hunched posture, ruffled fur, decreased mobility, and dehydration, and euthanized if they exhibited excess distress.

### *Ex vivo* TnSeq and data processing

Six- to 8-week-old mice (C57BL/6J barrier RB07, Taconic C57BL/6NTac barrier 50301) were used for these experiments. A subset of C57BL/6J barrier RB07 mice were treated with 0.5 g/L ampicillin for four days. Mice were euthanized, and whole large intestinal contents were collected into 2 mL sterile PBS. A small volume of each sample was preserved for downstream 16S rRNA gene sequencing. These samples were inoculated with 2.5 × 10^7^ CFU of a saturated KPPR1 library and incubated under static anaerobic conditions at 37° for 48 hours. Construction of this library is described elsewhere^38^. After 48 hours, samples were gently centrifuged to remove intestinal solids, then the entire sample was plated on selective medium (30 mg/L rifampicin, 40 mg/L kanamycin) and transposon mutants were recovered at 37°C. Resulting bacterial lawns were scraped off plates, and whole DNA was extracted using a Qiagen DNeasy UltraClean kit per manufacturer’s instructions. Additionally, DNA from the transposon library input was extracted in quadruplicate in parallel. Extracted genomic DNA was prepared and sequenced using the Palani method on an Illumina NovaSeq and resulting 150 bp paired-end reads were processed and mapped to the KPPR1 genome as in^38, 39^. Only transposon reads that mapped to the first 80% of the open reading frame were used for downstream analysis. *Ex vivo* competition assays in mouse large intestinal contents were performed as above, using a 1:1 mix of KPPR1 and the competitor mutant strains at an inoculation density 2.5 × 10^7^ CFU (biological sex evenly distributed). Competitive cultures were incubated in anaerobic conditions for two days, and bacteria were quantified by serially dilution on rifampicin (30 mg/L, selects all Kp) and kanamycin (40 mg/L, selects mutant Kp) to assess bacterial load and competitive index.

### *Ex vivo* TnSeq data analysis

For each sample, insertion-level read counts were retained for mapped insertion sites and summarized to gene-level counts by summing reads across insertion positions within each gene. To evaluate overall similarity among input and output transposon libraries, insertion-mapping data were merged across all retained samples and converted to a gene-by-sample matrix using gene-level insertion read counts. Missing values were set to zero. Dissimilarity among libraries was assessed using Euclidean distance.

For differential fitness analysis, insertion-level counts were reformatted for TnseqDiff^40^ by concatenating gene identifier and insertion position into unique insertion-site features. Separate count matrices were then generated for each output condition by pairing the shared four input libraries with condition-specific output samples. Differential abundance of insertion mutants between input and output pools was estimated using TnseqDiff with condition specified as input versus output and a single pool designation for all samples. Genes lacking valid insertion statistics were removed and resulting nominal *p*-values were FDR adjusted.

To restrict hit calling to adequately represented genes, genes were first required to have an average input read count of at least 50 reads across the four input libraries. For each comparison, gene-level fitness effects were standardized by converting fold changes to z-scores, calculated from log_2_(FC_output/input_) values across all genes in that condition. Only genes meeting an adjusted *p*-value threshold of 0.2 were retained for hit calling. Genes were then classified as depleted (“low”) or enriched (“high”) when their |z-score| was ≥ 1.25; all other genes were classified as non-hits. Hit calls from the three experimental conditions were integrated to define microbiome-independent hits (shared across all conditions), microbiome-dependent hits (shared between the two microbiota backgrounds but absent during antibiotic treatment), and condition-specific hit classes unique to the C57BL/6J barrier RB07, Taconic C5BL/6NTac barrier 50301, or C57BL/6J barrier RB07 + 0.5 g/L Ampicillin conditions.

To place gene-level fitness effects into functional context, KPPR1 genes were mapped to KEGG pathways using organism-specific KEGG links. Pathway metadata were retrieved from KEGG in batches, parsed into hierarchical pathway levels, and joined to KPPR1 locus tags. Missing higher-level pathway annotations were reassigned to default metabolism-related categories when necessary. For each pathway hierarchy and condition, mean *z*-scores were calculated across all genes assigned to that pathway.

In addition to pathway mapping, KPPR1 genes were annotated using KEGG BRITE hierarchies downloaded from the KEGG REST API. BRITE categories unlikely to be relevant to the bacterial genome under study, including eukaryote- or organelle-associated categories, were excluded. Gene-level *z*-scores from each experimental condition were mapped onto these BRITE annotations, permitting calculation of mean z-scores. BRITE categories were visualized as graph-based hierarchical networks.

All analyses were performed in RStudio/2026.01.0+392 “Apple Blossom”^41^. The R packages used for the above analyses were dplyr^42^, ggraph^43^, ggtext^44^, ggplot2^45^, igrap^46^, KEGGREST^47^, readxl^48^, tidyverse^49^, TnseqDiff^40^, and VennDiagram^50^.

### 16S rRNA gene sequencing and data processing

Microbial community composition was profiled by sequencing the V4 region of the 16S rRNA gene from *ex vivo* and fecal samples collected prior to inoculation and large intestinal samples collected 48 hours post-inoculation. Samples were extracted using the Qiagen DNeasy 96 PowerSoil Pro QIAcube HT Kit (#47021). Prior to extraction, samples were lysed using MagMAX Microbiome bead beating tubes. Amplicon libraries were prepared using the Zymo Quick-16S Plus NGS Library Prep Kit (#D6421), which uses unique dual indexes, and samples were sequenced on an Illumina NextSeq2000 platform using a 600-cycle flow cell kit to produce 2 x 300 bp paired reads (SeqCoast Genomics, Portsmouth, NH, USA). 17 pre-inoculation samples and one post-inoculation sample failed the initial PCR step but were successfully amplified after repeating the PCR step. Human rectal swab 16S rRNA gene sequences were downloaded from the NCBI Sequence Read Archive BioProjects PRJNA789565. Demultiplexed paired-end FASTQ files were processed using mothur^51^ following a modified MiSeq SOP^52^. Briefly, paired reads were merged, and sequences with ambiguous bases were removed, with additional length filters applied (maxlength=750) to accommodate differences in read length between sequencing runs. Reads were dereplicated, and sequences were aligned to the SILVA reference alignment (v132)^53^. Taxonomic classification was performed using the RDP training set (trainset18_062020) with an 80% bootstrap cutoff, and non-bacterial lineages (chloroplast, mitochondria, archaea, eukaryota, unknown) were removed. Feature tables and taxonomy were generated at the 0.03 distance level by taxonomy-aware splitting and clustering, and consensus taxonomies were computed for OTUs.

### 16S rRNA gene sequencing data analysis

OTU tables were imported from mothur shared files and merged with sample metadata. To control for uneven sequencing depth, pre-inoculation and post-inoculation samples were rarefied by subsampling to the lowest-depth sample (19,026 and 20,204 reads, respectively) per sample^54^, and downstream community analyses were performed on the resulting subsampled data. Relative abundances were calculated per sample and summarized across taxonomic ranks by summing counts within each rank and converting to percent relative abundance.

Alpha diversity metrics were computed from the subsampled OTU table using mothur and included Chao richness, Shannon diversity, and Simpson diversity (reported as inverse Simpson, 1/Simpson). Firmicutes:Bacteroidetes (F/B) ratios were calculated from phylum-level relative abundances. Group comparisons (e.g., vendor) were evaluated using ANOVA with Tukey HSD post-hoc testing on log_10_-transformed metrics when appropriate.

Beta diversity was assessed using a robust Aitchison distance on count tables. Ordinations were computed by principal coordinates analysis and visualized with 95% confidence ellipses. Community-level differences were tested using PERMANOVA with 1,000 permutations, stratifying comparisons as needed (e.g., across all vendors, or within vendor subsets).

Differentially abundant taxa across vendors were identified at each taxonomic level using *t*-tests on relative abundance with Benjamini–Hochberg false discovery rate correction. To reduce sparsity, taxa below a prespecified mean relative abundance cutoff were pooled into an “Other” category prior to testing and plotting. Associations between microbial features and colonization density were evaluated using Spearman correlations between taxon relative abundance and log_10_(CFU/g), with multiple-testing correction (BH/FDR). For binary analyses, samples were categorized as “low” vs “high” colonization using the mean log_10_(CFU/g) as the cutoff.

Predictive models linking microbiome composition to colonization density were trained using multiple feature sets (metadata and taxonomic ranks). Supervised machine learning was performed on preprocessed data using colonization status (“high” or “low”) as the outcome. Input data were split 80:20 into train and test groups and optimal models were trained using 100x 5-fold cross-validation and performance was evaluated using the test data. Hyperparameter selection was semi-automated, as previously described^13^. Hyperparameters that yielded the best performance were used to evaluate model performance using the test data. This process was parallelized 100 times, using 100 different seeds to determine the train:test data split, and feature importance and weight was determined for all variables. Model performance metrics were area under the receiver-operating characteristic curve (AUC) and area under the precision-recall curve (PRAUC), wherein a value 0.5 is random classification of outcomes and 1.0 is perfect classification of outcomes.

OTU networks were constructed with Sparse InversE Covariance estimation for Ecological Association and Statistical Inference (SpeicEasi) using OTUs that has ≥ 5,000 total reads in our dataset, and networks were compared by permutation test with 100 permutations.

As the human cohort was Kp colonized, we used endpoint samples from our mouse cohort, as they were also Kp colonized. To determine if the two datasets were comparable in terms of Kp relative abundance, we subjected endpoint large intestinal samples from mice colonized with Kp to 16S rRNA gene sequencing. We observed that overall gut community structure was similar to pre-inoculation samples, largely aggregating by vendor of origin (**Supplementary Fig. 25A**). The distribution of Kp relative abundance ranged from approximately 0%-10%, which strongly correlated with our CFU data (**Supplementary Fig. 25B**). Many of our samples, all of which were in the “low” colonization group, were below the limit of detection for 16S rRNA gene sequencing despite microbiological confirmation of colonization. Given that the human cohort exhibited a wider range of Kp relative abundance (0%-100%), we subsampled the human cohort to match the relative abundance range of our mouse samples (**Supplementary Fig. 26A**).

Next, because our mouse samples were heavily skewed to Kp relative abundance values of 0%, we subsampled our mouse dataset to match the Kp relative abundance distribution of the human dataset (**Supplementary Fig. 26B**). We excluded Kp reads from the datasets, so as to only test Kp relative abundance as a function of gut microbial community structure. Then, we selected family-level data to optimize cross-species transfer, as it optimally balances taxonomic reliability and ecological specificity. Relative to genus, it is less sparse and species-dependent, but avoids over-aggregation at a high taxonomic level, such as order.

Finally, human Kp relative abundance was adjusted for variables associated with study outcomes in our prior studies using this cohort^10, 12, 13^, which included age, sex, weighted Elixhauser comorbidity score, depression, prior diuretic use, vitamin D use, pressors/inotrope use, high-risk antibiotic use^55^, and low albumin. Of these, only age and sex were significantly associated with gut microbial community structure; however, the effect sizes were extremely small (1.4% and 1.7% of variance, *p*-value = 0.017 and 0.004, respectively).

To make mouse and human cohorts comparable with respect to *Klebsiella* signal, a strict subsampling procedure selected a subset of mouse samples whose *Klebsiella* relative abundance distribution matched the human adjusted *Klebsiella* relative abundance distribution, including matching the zero fraction and matching the distribution among positive samples by rank-binned sampling with caps based on available mouse samples. Alpha and beta-diversity calculations were performed as above; however, family-level beta diversity was computed by applying a small pseudocount, transforming relative abundance to center-log ratio (CLR), and calculating Euclidean distances. Because *Klebsiella* signal includes both detection and abundance among positives, a two-part modeling framework was applied using the first 10 components of the CLR-transformed family table, beginning with logistic regression for *Klebsiella* presence, followed by beta regression for *Klebsiella* relative abundance among positive samples, including human clinical covariates. Finally, to evaluate generalizability of microbiome-*Klebsiella* associations across species, elastic-net models (alpha=0.5; 10-fold CV) were trained to predict logit *Klebsiella* relative abundance from CLR family features in one cohort and evaluated in the other using shared features only. Training used presence-aware importance weighting to better align *Klebsiella* relative abundance distributions between cohorts.

All analyses were performed in RStudio/2026.01.0+392 “Apple Blossom”^41^. The R packages used for the above analyses were betreg^56^, broom^57^, compositions^58^, dplyr^42^, diptest^59^, ggtext^44^, ggplot2^45^, glmnet^60^, glue^61^, mclust^62^, mikropml^63^, NetCoMi^64^, purrr^65^, rootSolve^66, 67^, readxl^48^, scales^68^, tidyverse^49^, vegan^69^, and yardstick^70^.

### RNA sequencing and data processing

Bulk metatranscriptomic sequencing was performed on a subset of endpoint large-intestinal content samples (N = 42). Total RNA was extracted sequencing using the Qiagen AllPrep PowerFecal Pro Kit (#80254). Libraries were prepared for sequencing using the Illumina Stranded Total RNA Prep Ligation Kit with Ribo-Zero Plus Microbiome (#20072063) with Illumina Unique Dual Indexes. Sequencing was performed on the Illumina NextSeq2000 platform using a 300-cycle XLEAP-SBS flow cell kit to produce 2 x 150 bp paired reads. 1-2% PhiX control was spiked into the run to support optimal base calling (SeqCoast Genomics, Portsmouth, NH, USA). 8 samples failed to reach the target of 50 million reads per sample and were re-sequenced. Reads resulting from both sequencing runs were combined, after which all samples exceeded 50 million reads. RNA integrity number (RIN) values ranged from 4.4-8.4. Raw reads were assessed with FastQC and summarized with MultiQC. Adapter and quality trimming were performed using fastp (minimum length 50 bp; minimum qualified Phred score 20; adapter detection for paired-end). All samples exceeded 40 million post-trimmed reads. Host reads were removed by aligning trimmed reads to the mouse reference genome (mm39) using Bowtie2 in local mode (--fast-local), retaining only unmapped read pairs as “microbial” reads. Technical replicates were merged at the host-filtered stage by concatenating read pairs. Taxonomic profiling was performed on host-filtered merged reads using MetaPhlAn (v4.1.0)^30^ with the mpa_vJun23_CHOCOPhlAnSGB_202307 database. To minimize downstream confounding by the inoculated organism, reads were separated by alignment to the KPPR1 reference genome using Bowtie2 (--very-sensitive), generating KPPR1-mapped read sets and KPPR1-depleted microbial read sets for functional profiling. Functional profiling was performed with HUMAnN (v3.9)^30^ on Kp-depleted reads, using the MetaPhlAn profile for stratification and the ChocoPhlAn nucleotide and UniRef DIAMOND protein databases (both UniRef50 and UniRef90). Per-sample HUMAnN outputs were merged across samples, renormalized to relative abundance, and gene families were regrouped to KEGG ontology-level features.

### RNA sequencing data analysis

MetaPhlAn profiles were merged across samples and collapsed to genus level. HUMAnN pathway abundance and KO-level gene family tables were imported from merged, renormalized outputs. To reduce sparsity, pathway features were retained only if detected in at least one-third of samples, and small pseudocounts were added prior to log_10_ transformation.

Community-level structure based on MetaPhlAn genus profiles, HUMAnN pathway profiles, and gene family profiles was evaluated using robust Aitchison distances. PERMANOVA (1,000 permutations) was used to test for differences by vendor and by colonization state. For targeted feature discovery, associations between functional features and colonization density were first screened using Spearman correlations between log_10_(relative abundance) and log_10_(CFU/g). Candidate pathways passing an effect-size screen (absolute ρ ≥ 0.2) were then modeled using multivariable linear regression of log_10_(relative abundance) as a function of colonization density while adjusting for sex and vendor of origin. *p*-values were corrected using Benjamini–Hochberg FDR, and pathways with adjusted *p*-value ≤ 0.2 were retained as significant candidates for downstream annotation and visualization. Gene families were mapped to pathways using MetaCyc/HUMAnN annotation tables, enabling evaluation of directional consistency between pathway-level associations and constituent gene family correlations.

Gene-set enrichment analyses were performed to identify pathway-level functional programs associated with colonization density. Gene families were ranked by the regression test statistic for the colonization density term (with a minimal jitter added to break ties), and pathway gene sets were defined as the set of gene families annotated to each pathway. Enrichment was computed using a minimum set size of five genes, with FDR correction (adjusted *p*-value ≤ 0.2) used to define significant enriched pathways.

KPPR1-specific transcriptional activity was quantified from genome-mapped reads. Mapped reads were summarized to gene-level counts using Bowtie2^71^ and annotated. For each sample, library sizes were computed, relative abundances were calculated, and transcripts per million (TPM) values were derived from gene lengths. For enrichment of highly expressed KPPR1 genes, genes meeting detection and expression thresholds were tested for KEGG pathway over-representation, using the full KPPR1 gene set and FDR correction (adjusted *p*-value ≤ 0.2).

Predictive models linking pathway relative abundance to colonization density were built and performed as described in **16S rRNA gene sequencing data analysis**; however, training data was limited to vendor of origin, sex, and relative abundance of the 20 metabolic pathways described above.

All analyses were performed in RStudio/2026.01.0+392 “Apple Blossom”^41^. The R packages used for the above analyses were broom^57^, clusterProfiler^72^, dplyr^42^, fgsea^73^, ggtext^44^, ggplot2^45^, glue^61^, KEGGREST^47^, mikropml^63^, purrr^65^, readxl^48^, tidyverse^49^, and vegan^69^.

## Data availability

All new sequencing data generated in this study have been deposited in the Sequence Read Archive (SRA) database under accession PRJNA1479384, and historical sequencing data are present in SRA BioProjects PRJNA789565 and PRJNA464397. All other source data and code are available at https://github.com/jayvorn/Gut-microbial-function-shapes-the-Klebsiella-pneumoniae-fitness-landscape-in-healthy-microbiomes and 10.5281/zenodo.24352402.

## Acknowledgements

The authors would like to acknowledge Dr. Caitlyn Holmes and the members of her lab for their thoughtful insight into this project. The authors also acknowledge the Indiana University Pervasive Technology Institute for providing supercomputing resources that have contributed to the research results reported within this manuscript.

## Contributions

Conceptualization: JV, CW, JPR

Methodology: JV

Investigation: NLA, MN, KT

Visualization: NLA, JV

Funding acquisition: JV Project

administration: JV Supervision: JV

Writing – original draft: NLA, MN, KT, JV

Writing – review & editing: All authors

## Use of AI

ChatGPT-5o was used to edit the R scripts associated with this manuscript to enhance their accessibility following human-driven drafting and analysis. Functionality of all edited scripts was confirmed prior to publication.

## Supplementary Information

### Supplementary Figures

**Supplementary Figure 1.**
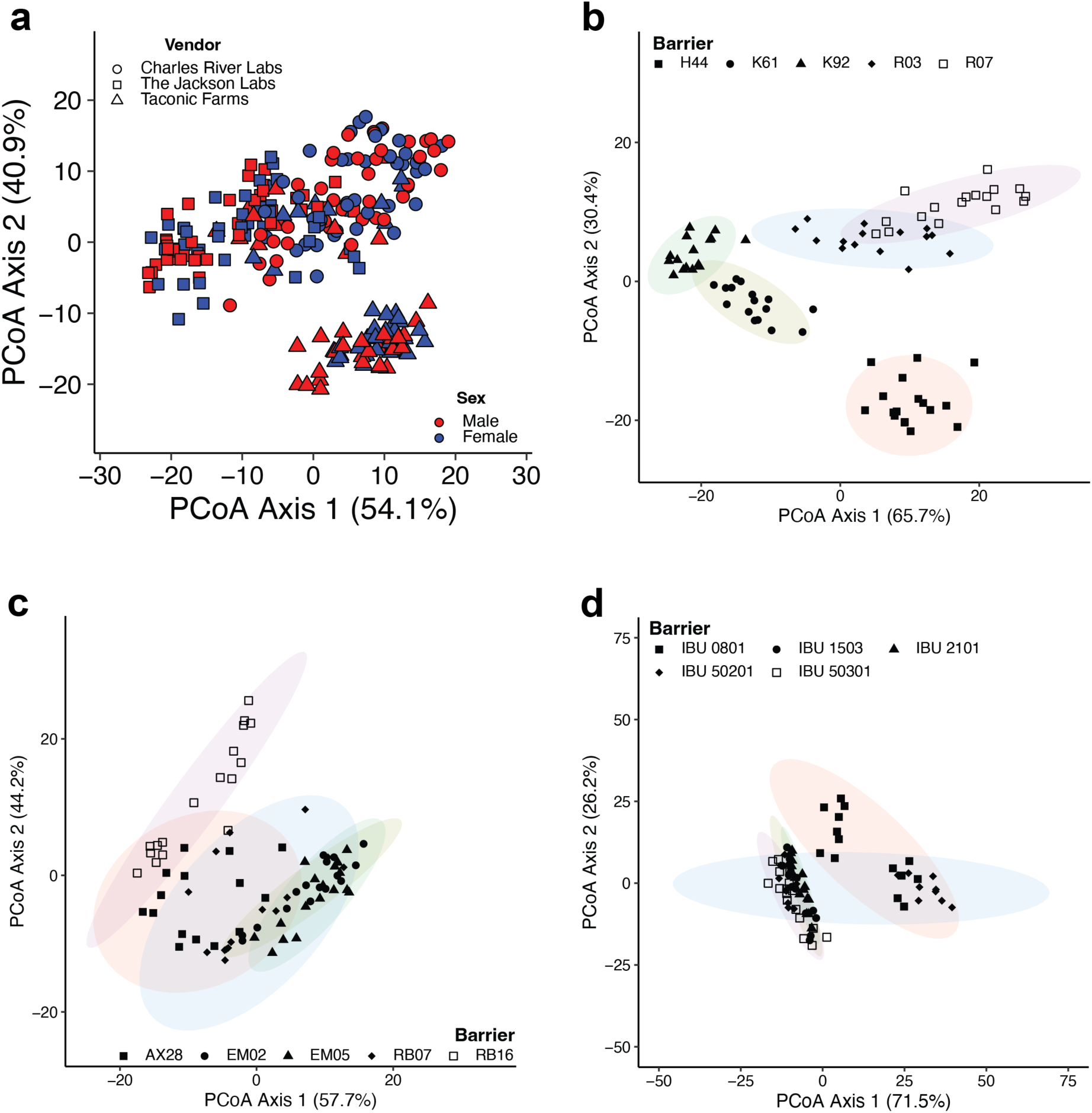
Gut microbial community structure of experimental cohort based on biological sex and barrier. Pre-inoculation fecal pellets from mice sourced for comparative colonization experiments were subjected to 16S rRNA gene sequencing to determine differences in microbiome community structure (robust Aitchison distance, operational taxonomical units), stratified by biological sex (**a**) and barrier of origin from Charles River (**b**), The Jackson Labs (**c**), and Taconic Farms (**d**). Each data point is an individual sample.

**Supplementary Figure 2.**
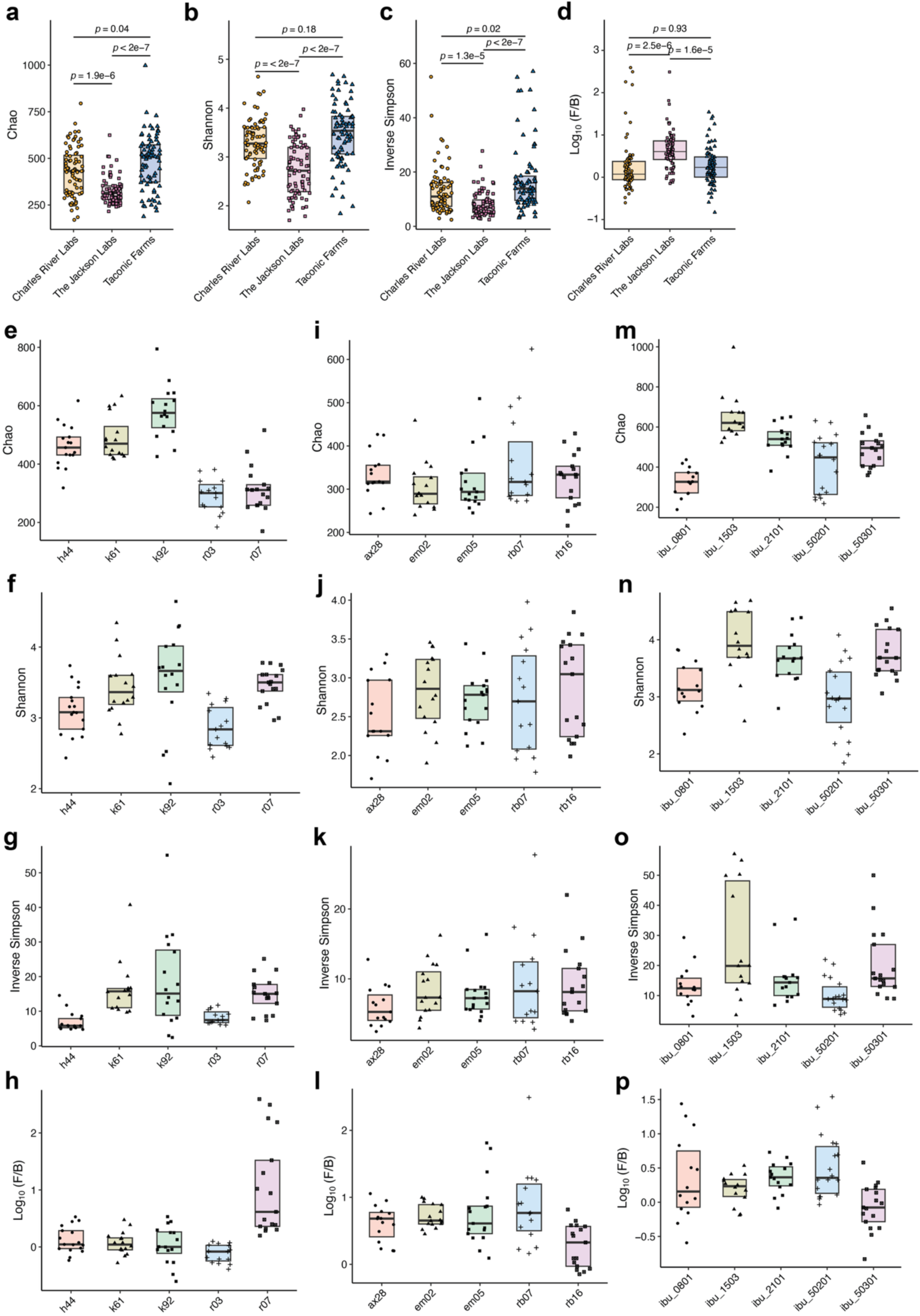
Summary of baseline alpha-diversity and F/B ratio metrics for pre-inoculation samples. Chao (**a, e, i, m**), Shannon (**b, f, j, n**), Inverse Simpson (**c, g, k, o**), and F/B (**d, h, l, p**) indices were calculated for all pre-inoculation samples and compared across all vendors (**a-d**) or stratified by barrier of origin from Charles River (**e-h**), The Jackson Labs (**i-l**), and Taconic Farms (**m-p**). Each data point is an individual sample, and boxplots represent the interquartile range and median. For **a-d**, *p-*values represent Tukey multiple comparison correction following one-way ANOVA.

**Supplementary Figure 3.**
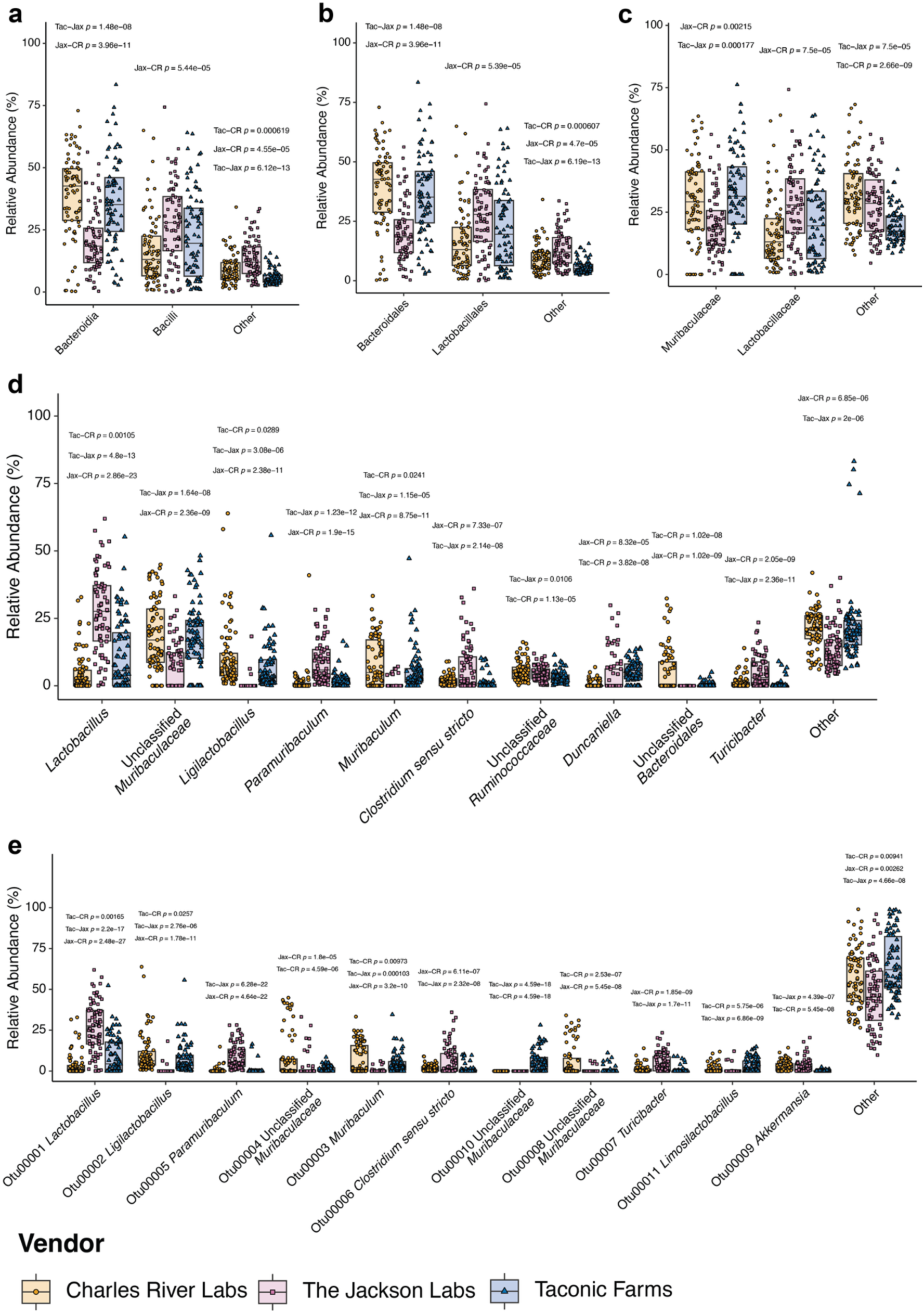
Summary of baseline relative abundance differences between pre-inoculation samples. Th relative abundance values of significant different taxa at the phylum (**a**), class (**b**), order (**c**), family (**d**), genus (**e**), and OTU (**f**) levels. For each taxonomic level, taxa below relative abundance cutoffs (phylum = 10%, class = 10%, order = 10%, family = 10%, genus = 5%, OTU = 2.5%) were pooled into “Other.” Each data point is an individual sample, boxplots represent the interquartile range and median, and *p-*values represent Tukey multiple comparison correction following one-way ANOVA.

**Supplementary Figure 4.**
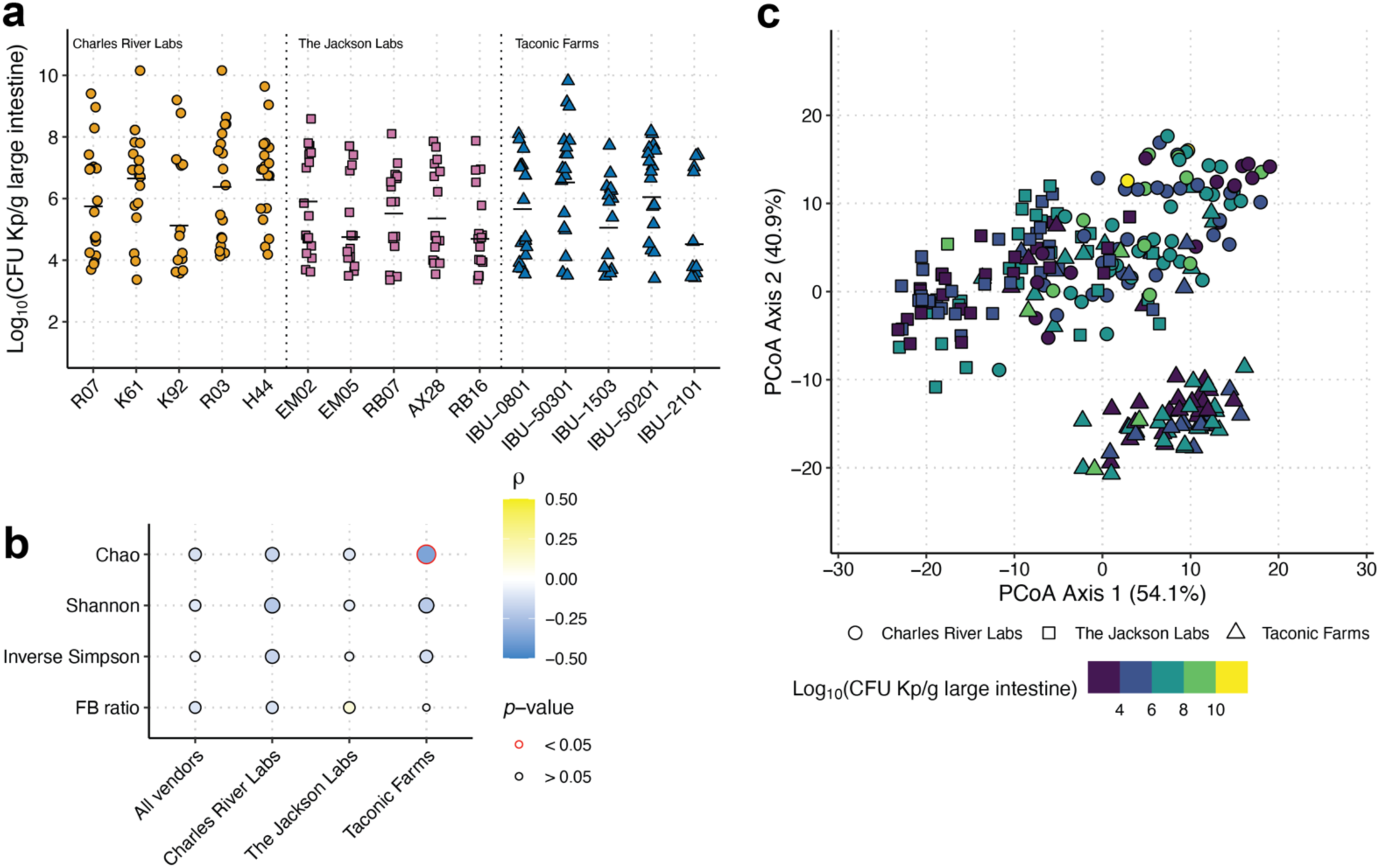
Barrier of origin and conventional diversity metrics do not explain Kp colonization. Kp colonization density in the large intestines at 48 hours post-inoculation and stratified by barrier (**a**). Kp colonization density was correlated to alpha diversity metrics and F/B ratio (**b**) and permutated onto the ordination plot from Fig. 1a (**c**). Horizontal lines indicate the mean of each dataset in **a**, and for **a** and **c**, each data point is an individual sample.

**Supplementary Figure 5.**
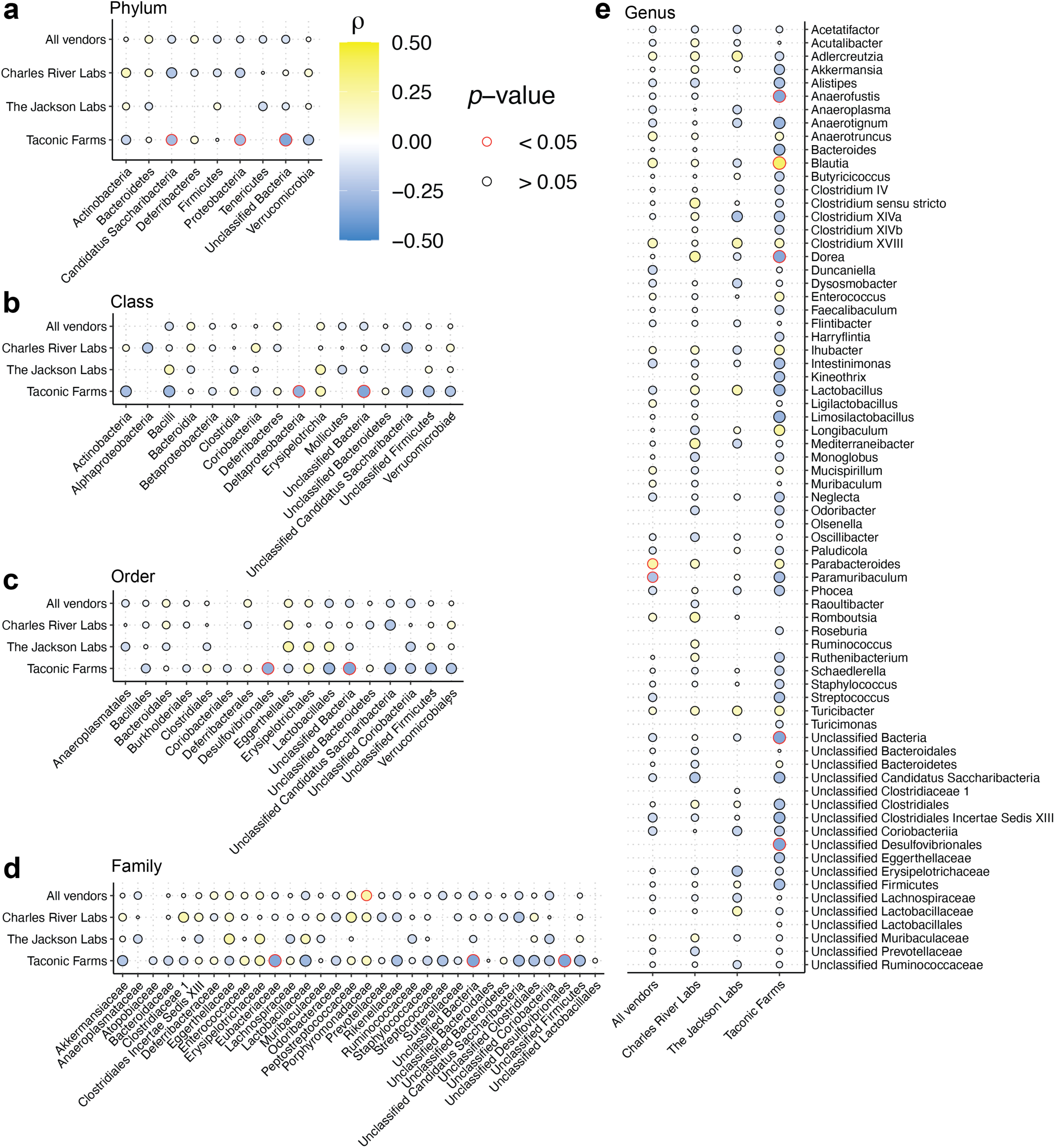
Summary of correlations between Kp gut colonization density and taxa relative abundances in pre-inoculation samples. Kp colonization density was correlated to relative abundance values at the phylum (**a**), class (**b**), order (**c**), family (**d**), genus (**e**), and OTU (**f**) levels. Datapoint sizes are scaled by ρ.

**Supplementary Figure 6.**
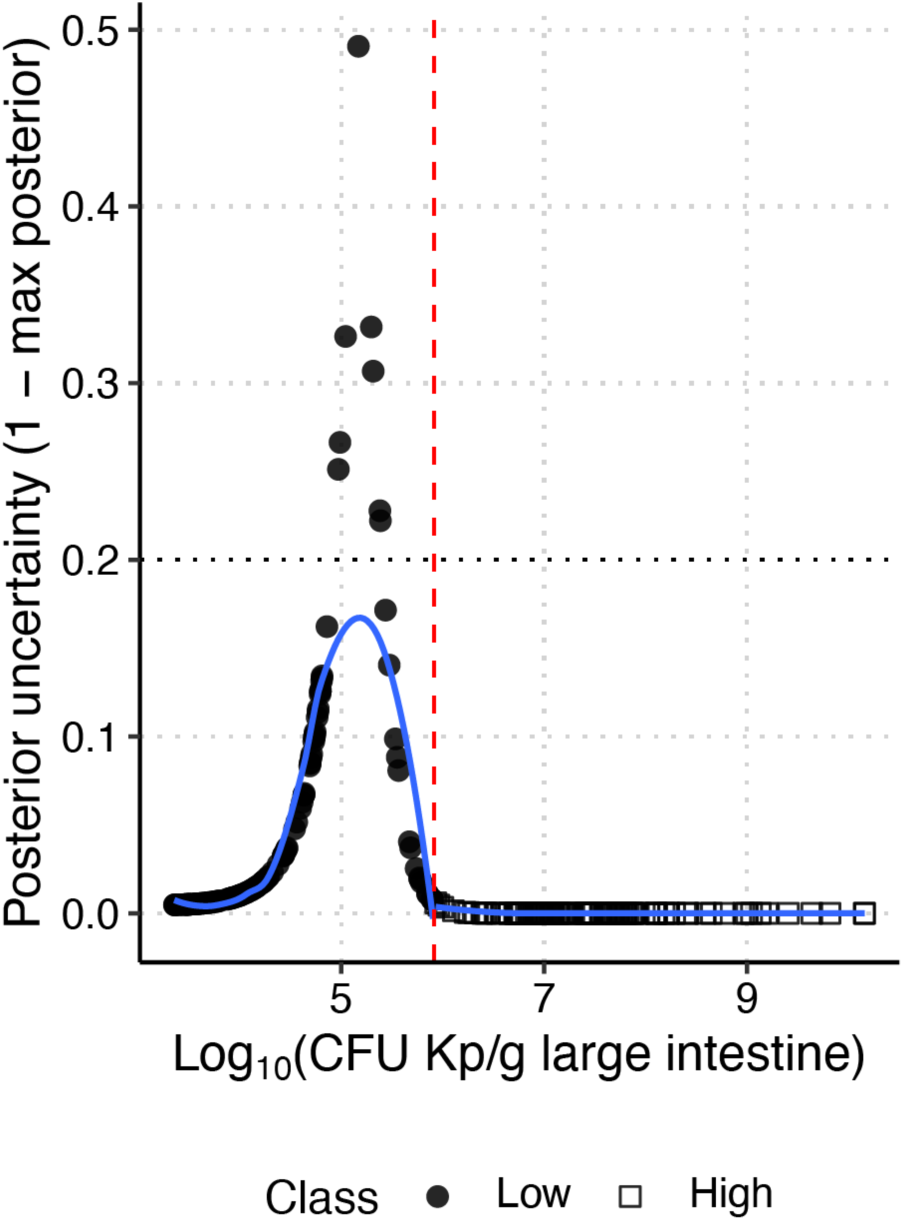
Assessment of posterior uncertainty following binary classification into “high” and “low” colonization groups. Each data point is an individual sample, and the blue line is the LOESS regression of all posterior uncertainty values. The vertical red line indicates the mean of all samples, which was used to classify each sample, and the black horizontal line indicates the threshold for acceptable posterior uncertainty.

**Supplementary Figure 7.**
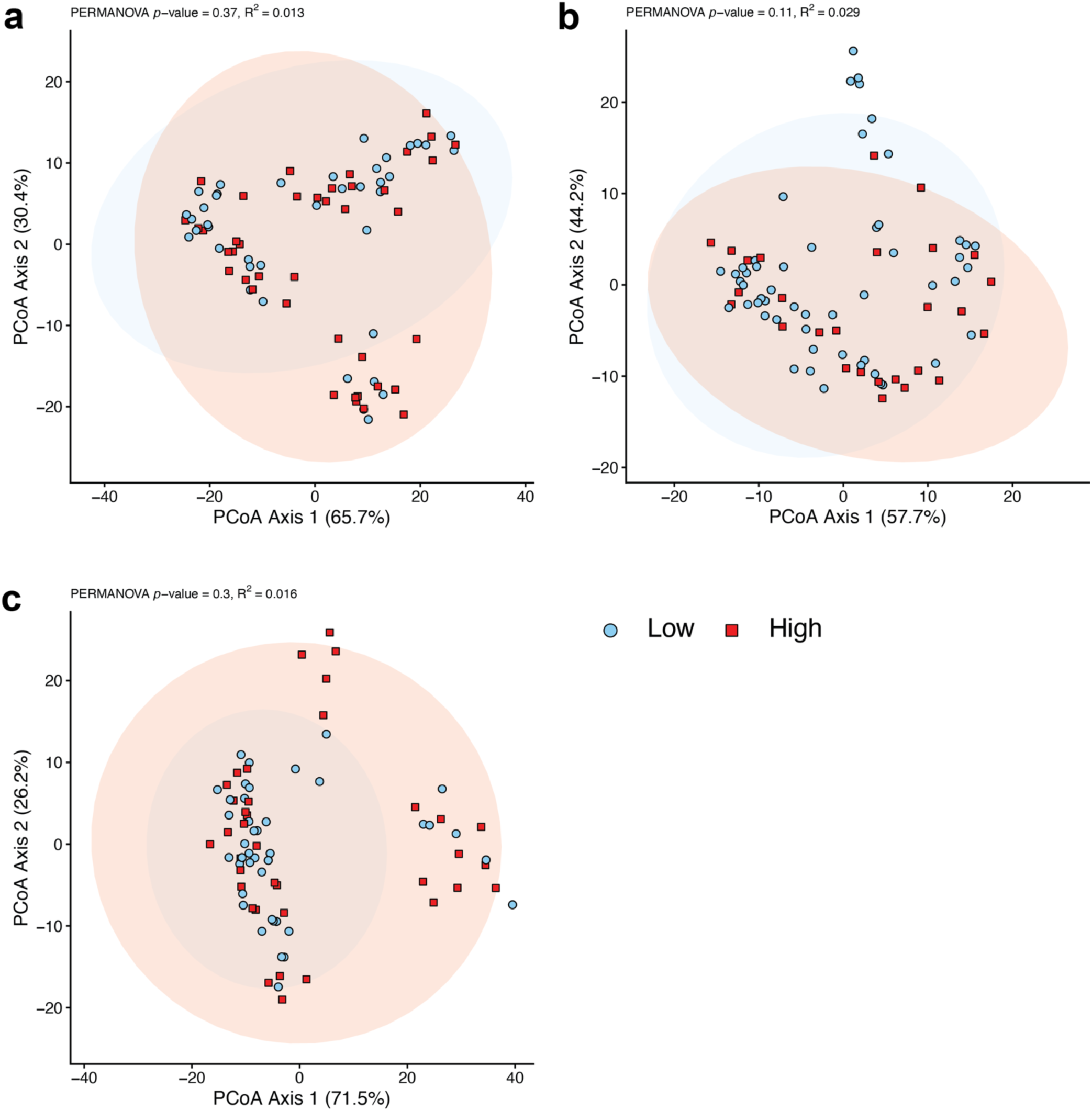
Permutation of colonization group onto gut community structure after stratification by vendor. Pre-inoculation 16S rRNA gene sequencing data was used ordinate gut microbial community structure (robust Aitchison distance, OTUs) after stratification by vendor of origin (Charles River, **a**; The Jackson Labs, **b**; Taconic Farms, **c**). Then “high” and “low” colonization groups were permutated onto the ordination plots PERMANOVA (1,000 permutations) was used to assess differences between groups. Each data point is an individual sample.

**Supplementary Figure 8.**
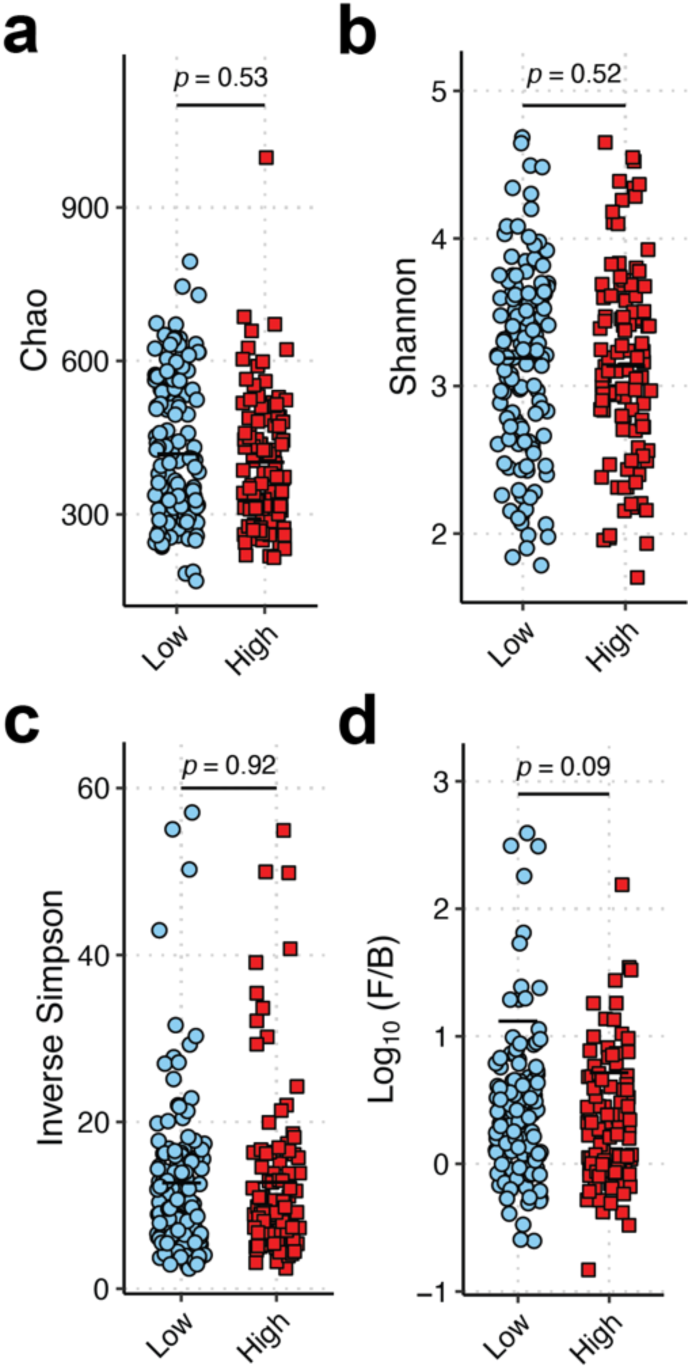
Conventional diversity metrics do not differ by colonization status. Alpha diversity metrics and F/B ratio was compared between the “high” and “low” colonization groups from Fig. 1d (**a-d**). Each data point is an individual sample, *p-*values represent unpaired *t*-test, and horizontal lines indicate the mean of each dataset.

**Supplementary Figure 9.**
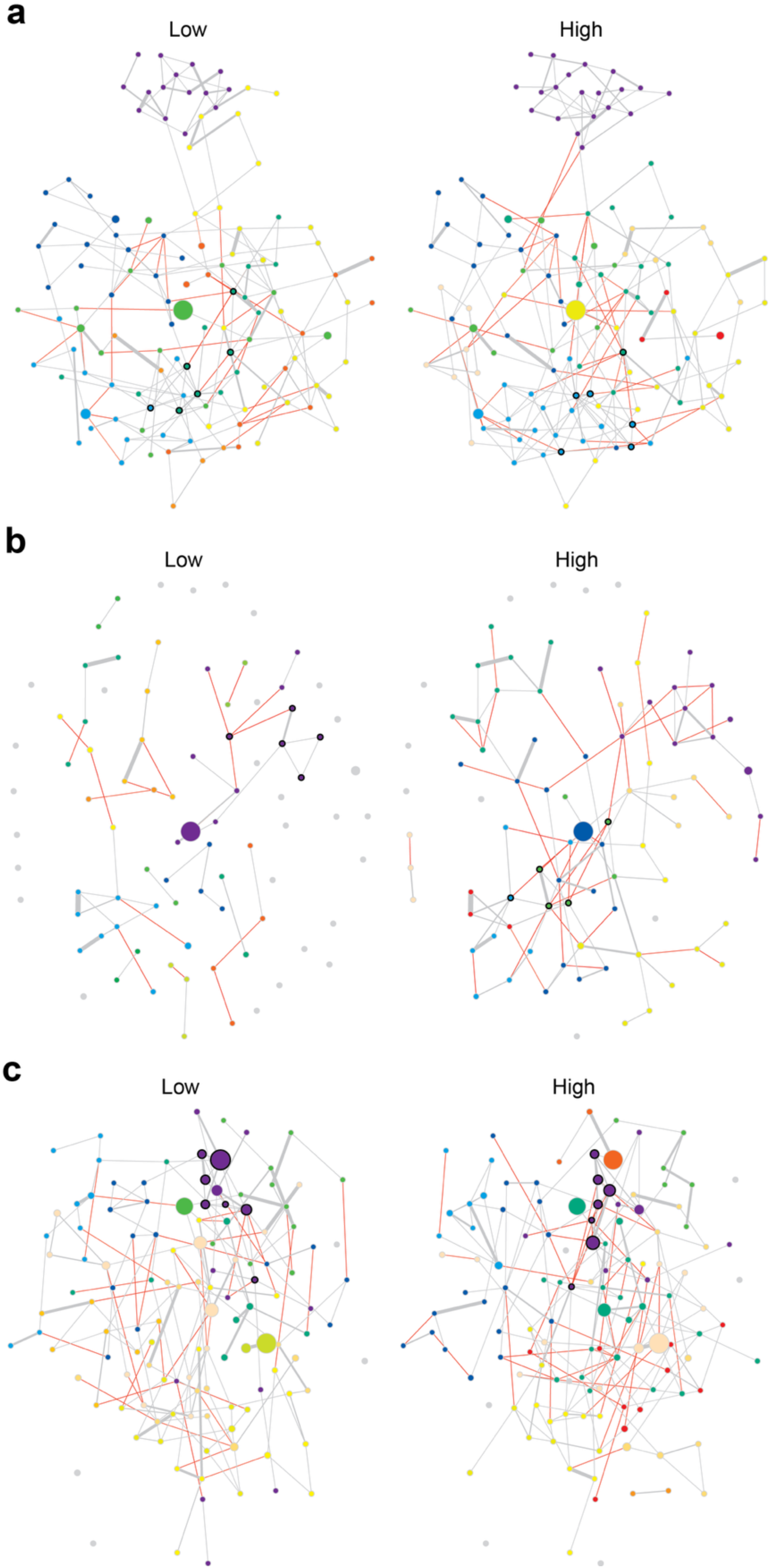
SPIEC-EASI networks stratified by vendor of origin. OTU-OTU association networks constructed split into “high” and “low” colonization groups were constructed after stratification by vendor (Charles River, **a**; The Jackson Labs, **b**; Taconic Farms, **c**). Nodes are scaled to relative abundance and colored by cluster.

**Supplementary Figure 10.**
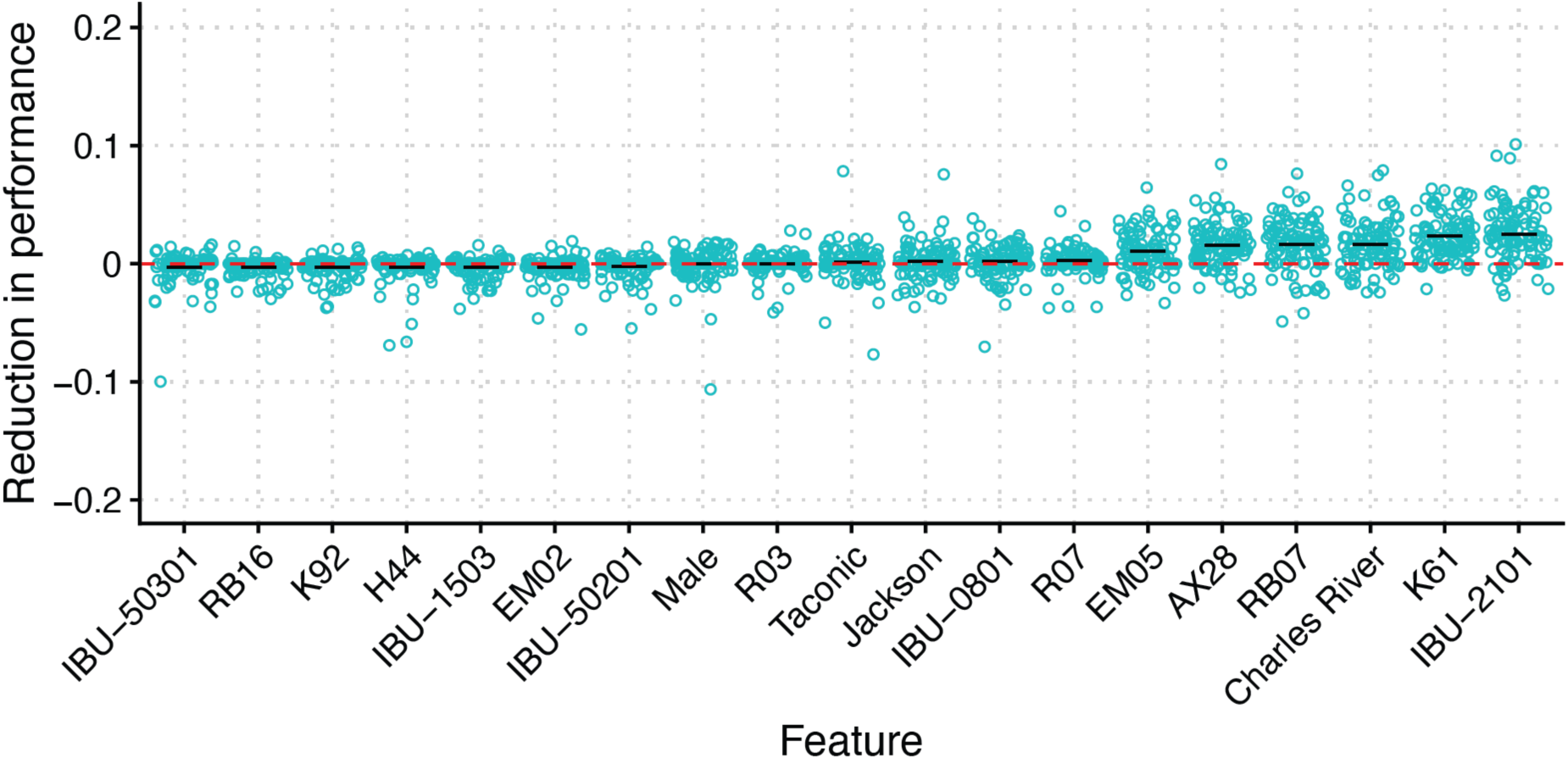
Metadata features are not important determinants in predicting high/low colonization status. Metadata feature performance, summarized as reduction in feature performance (model AUC - model AUC with feature removed) is shown in Fig. 1f.

**Supplementary Figure 11.**
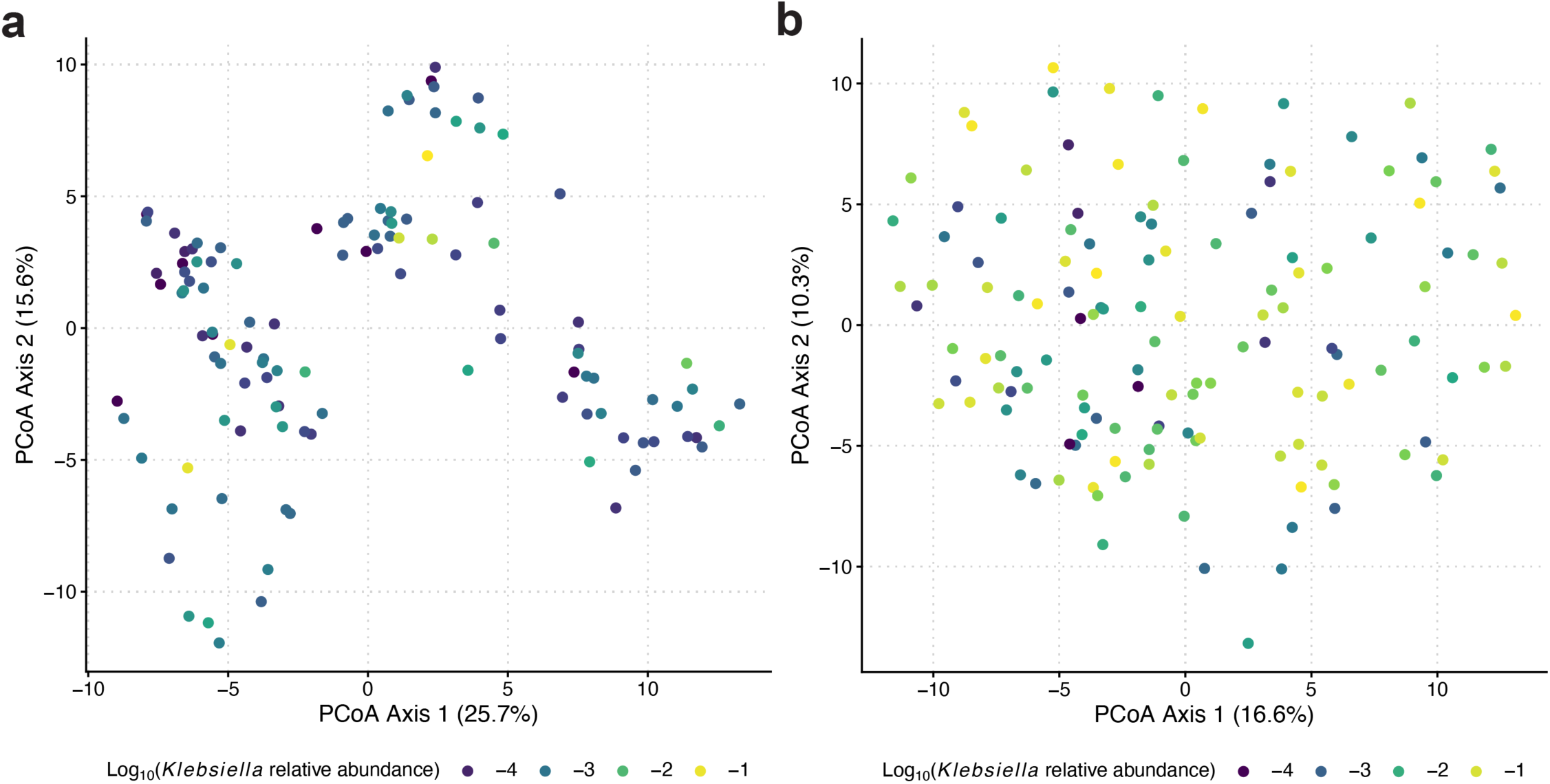
Permutation of Kp relative abundance based on gut microbial community structure. Kp relative abundance was permutated onto ordination plots to assess clustering by gut microbial community structure (robust Aitchison distance, family) for mice (**a**) and human (**b**) samples following subsampling. Each data point is an individual sample.

**Supplementary Figure 12.**
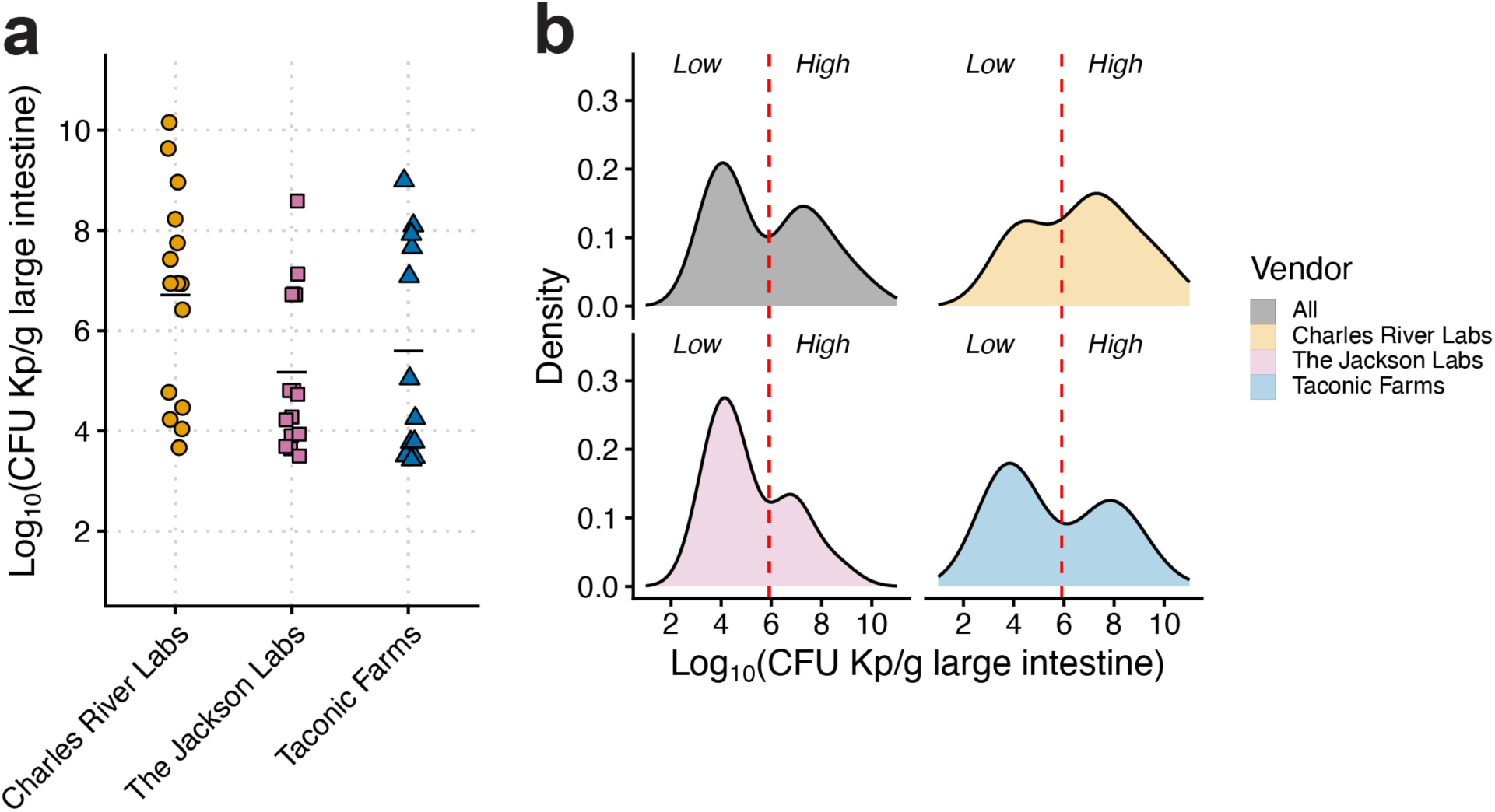
Kp gut colonization density of large intestinal samples selected for gut metatranscriptomics. Colonization density is shown in (**a**), and data distribution is shown in (**b**), stratified by vendor. The vertical red line indicates the mean for all samples, which was used to bin samples into “high” and “low” colonization groups.

**Supplementary Figure 13.**
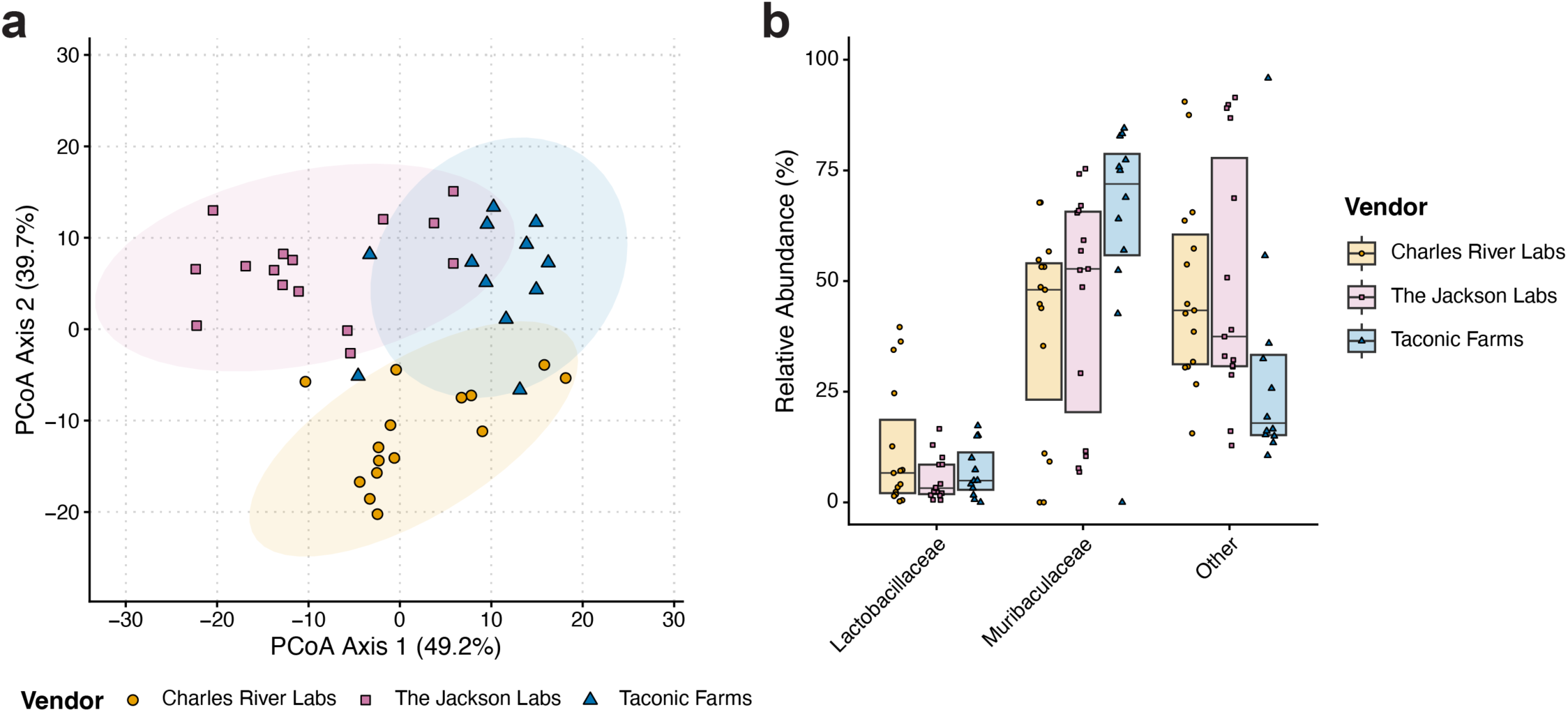
Interrogation of post-inoculation large intestinal sample MetaPhlAn profiles. Post-inoculation large intestinal contents from Kp colonized were subjected to bulk RNA sequencing, taxa relative abundance was determined from MetaPhlAn profiles, and differences in gut microbial community structure were assessed (robust Aitchison distance, genus-level relative abundance, **a**). The relative abundance of the Lactobacillaceae and Muribaculaceae was also assessed (**b**). For **a-b**, each data point is an individual sample and for **b**, boxplots represent the interquartile range and median.

**Supplementary Figure 14.**
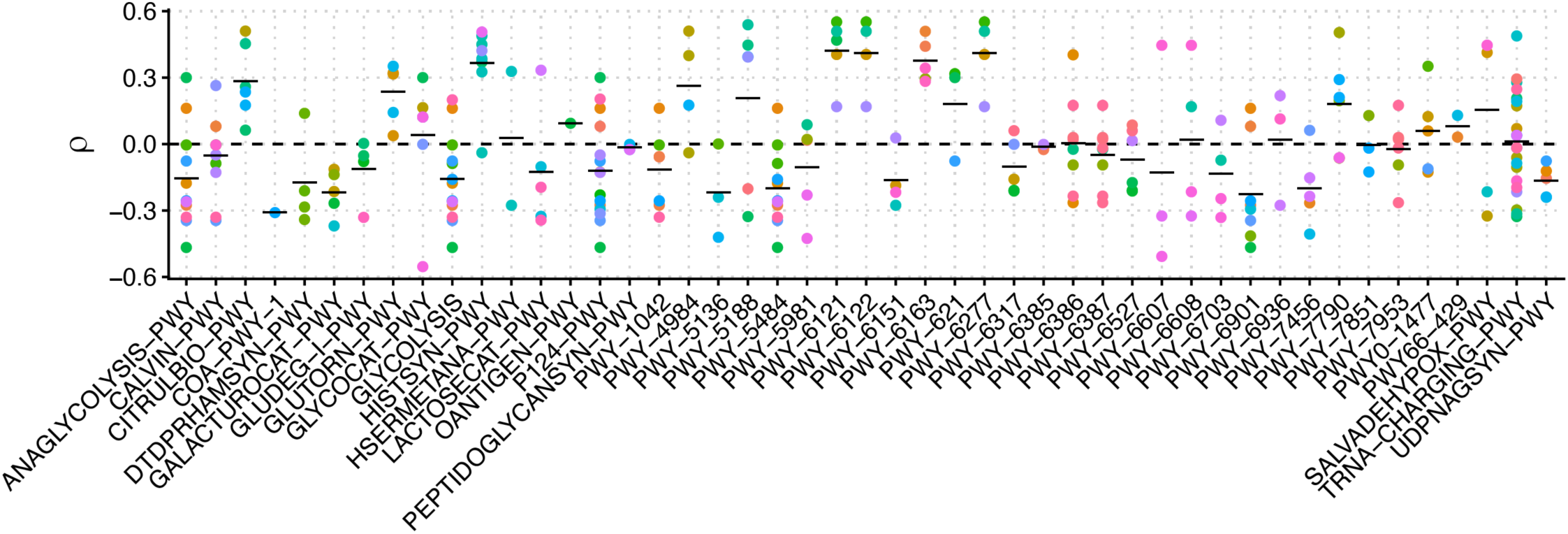
Pathway-level analysis of the correlation between gene families and Kp gut colonization density. Gene family relative abundance was correlated to Kp gut colonization density within each pathway. Each datapoint is an individual gene family, and bars represent mean ρ values for each pathway.

**Supplementary Figure 15.**
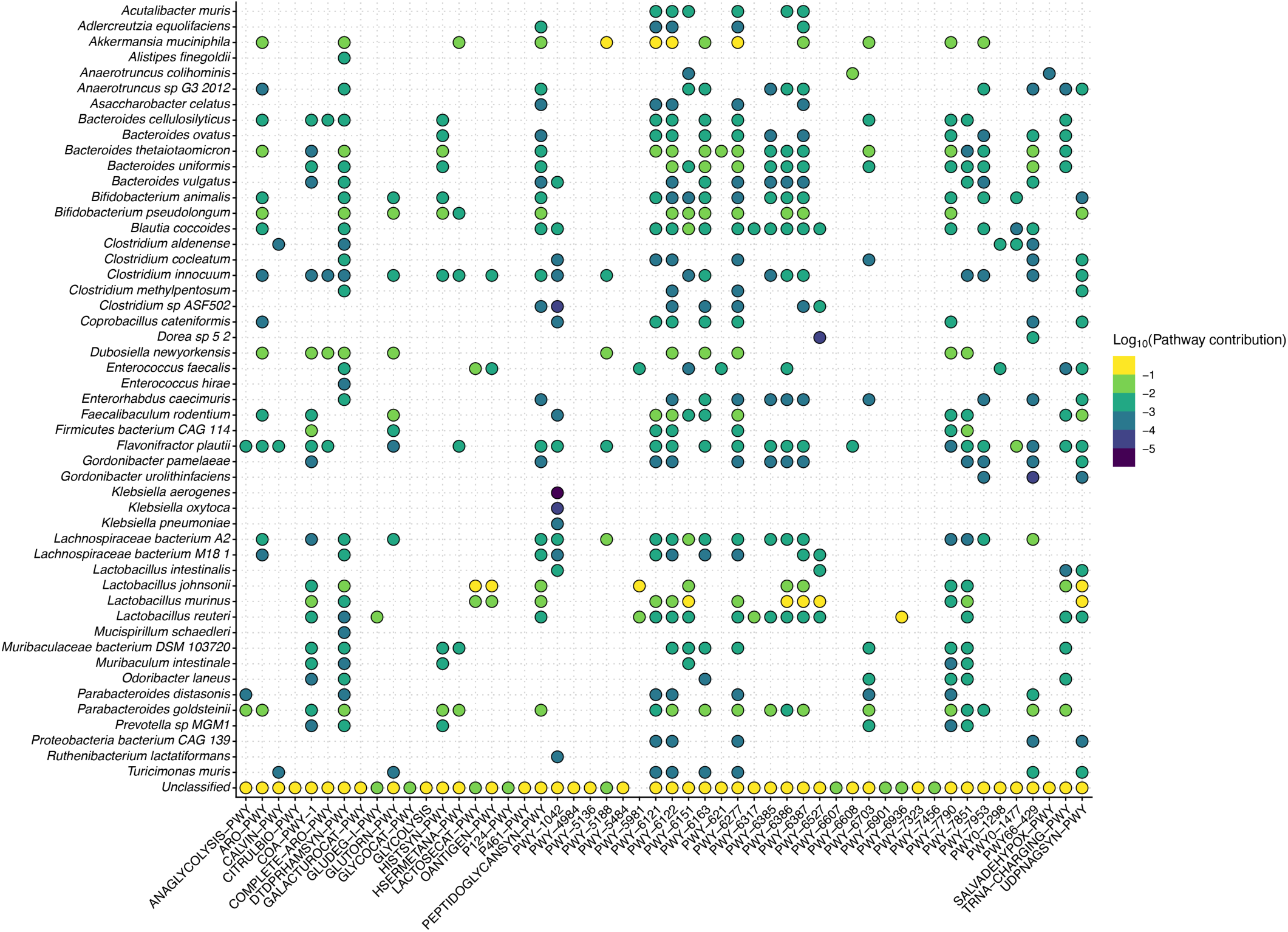
Taxonomical assignment of KEGG pathway relative abundances. A pathway contribution score was calculated for each pathway and taxa by measuring the proportion of each taxonomy-specific pathway relative abundance to the total pathway relative abundance, summarized as the mean across all samples (“Pathway contribution”).

**Supplementary Figure 16.**
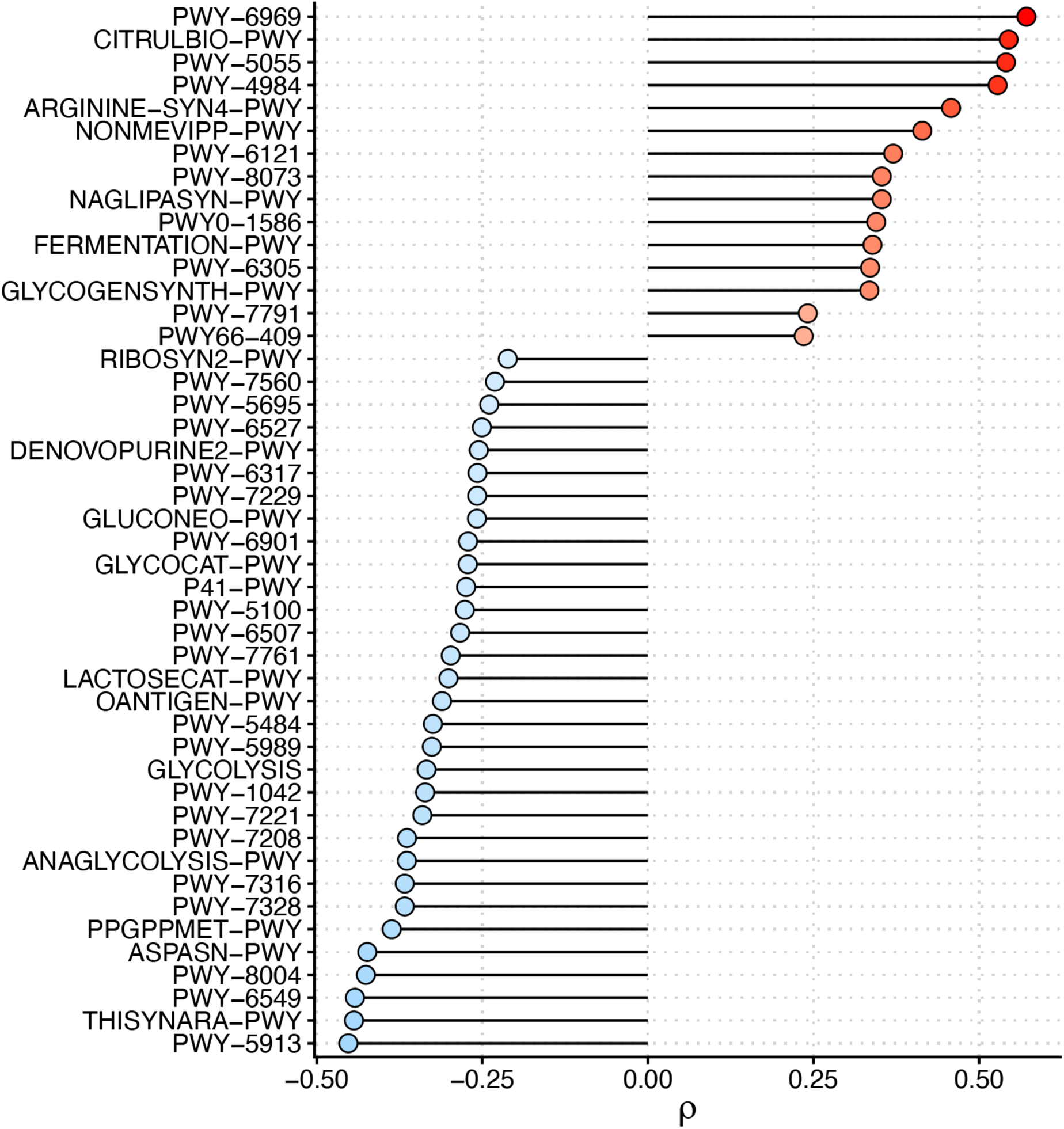
Pathways correlated with Kp gut density using a UniRef50-based approach. Relative abundances of MetaCyc metabolic pathways were correlated to microbiologically assessed Kp gut density in each sample and 46 pathways were determined to be significantly (Spearman ρ, Benjamini-Hochberg adjusted *p-*value < 0.2) correlated.

**Supplementary Figure 17.**
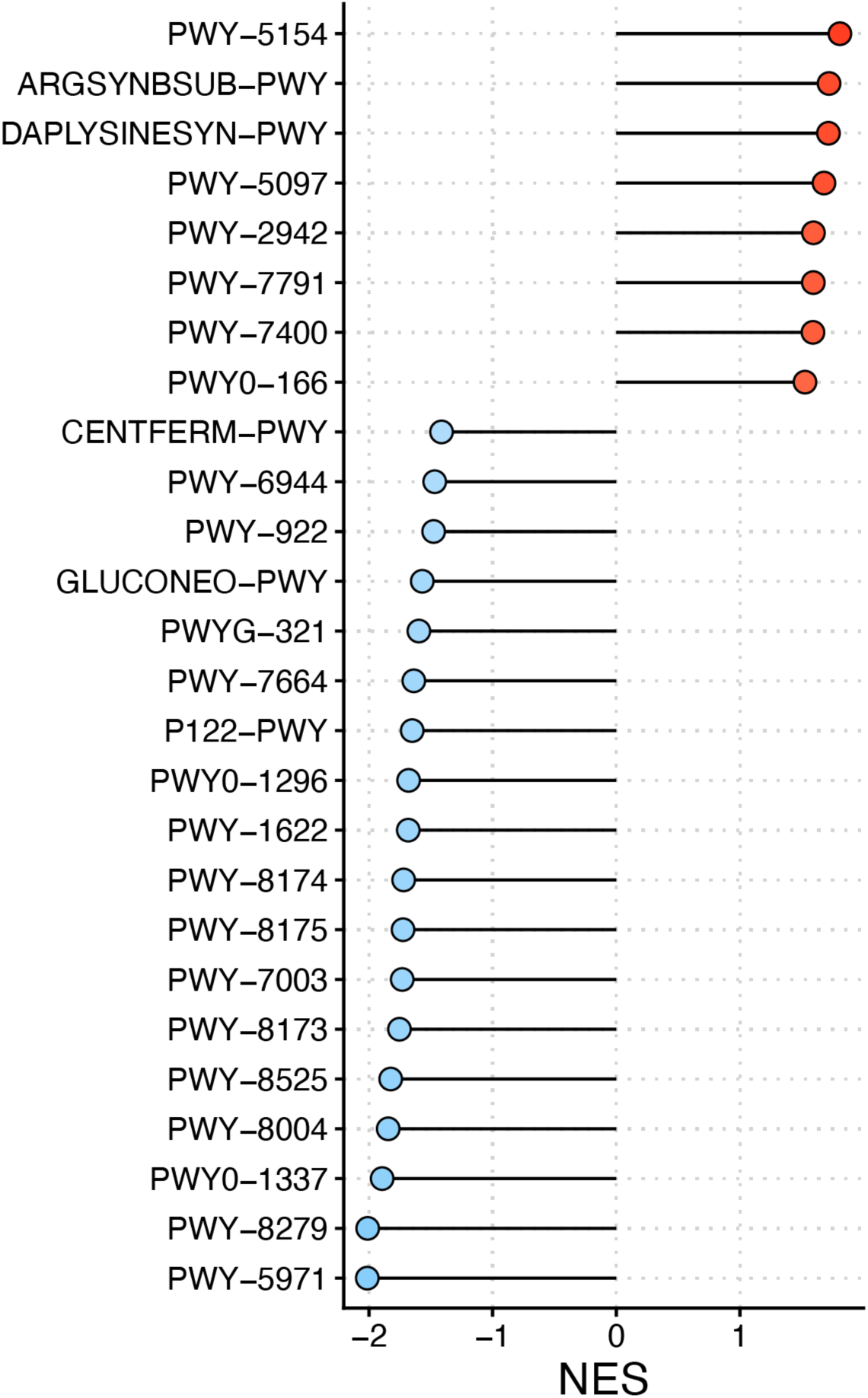
Gene set enrichment analysis of pathways not captured by HUMAnN. Normalized enrichment scores (NES) of enriched (Benjamini-Hochberg adjusted *p-*value < 0.2) metabolic pathways not captured by HUMAnN.

**Supplementary Figure 18.**
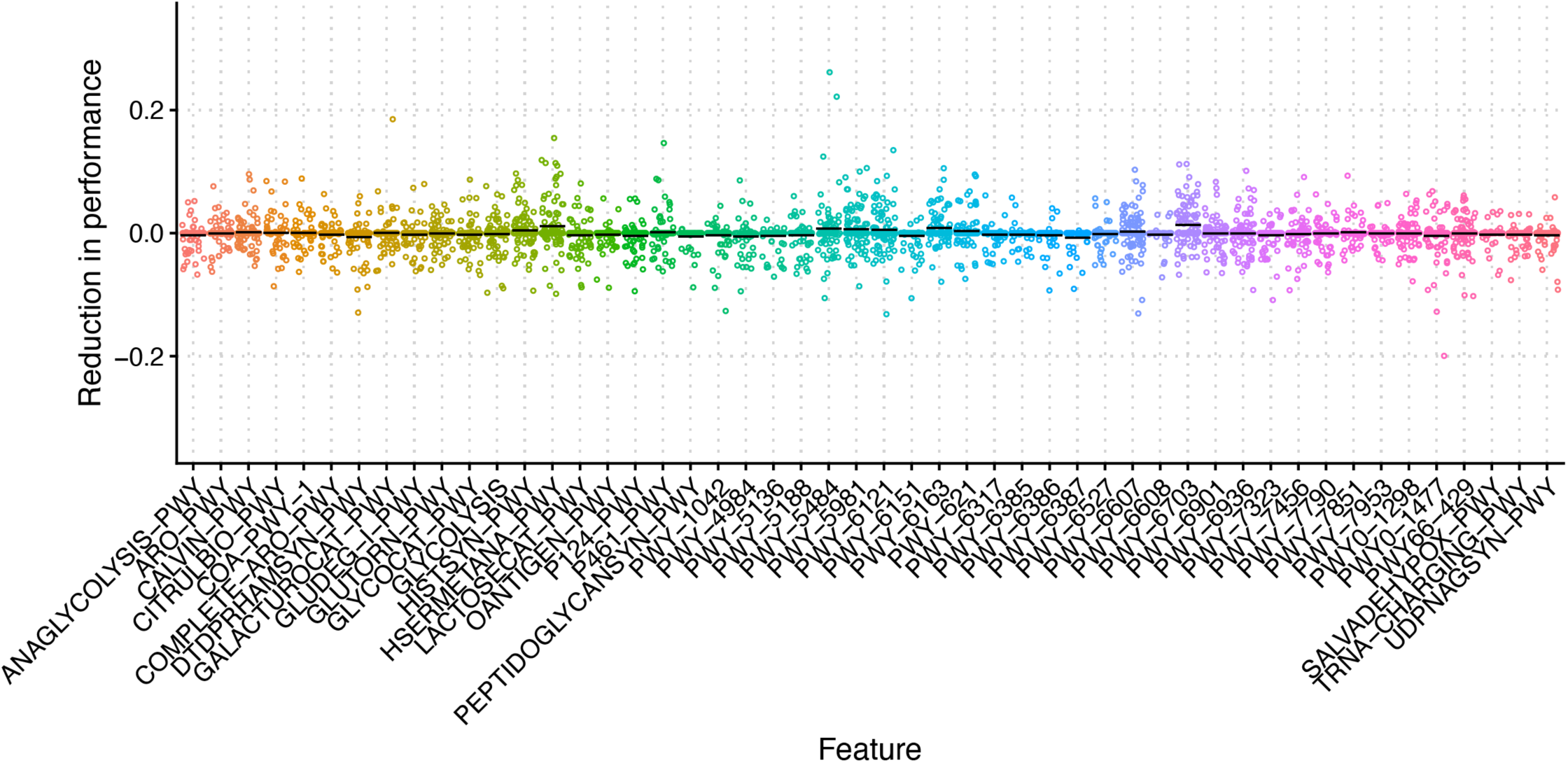
Metabolic pathway features do not individually impact model performance. Metabolic pathway (as assigned by HUMAnN) feature performance, summarized as reduction in feature performance (model AUC - model AUC with feature removed) from Figure 6E. Each datapoint represents a single model iteration, and horizontal lines indicate the mean of each dataset.

**Supplementary Figure 19.**
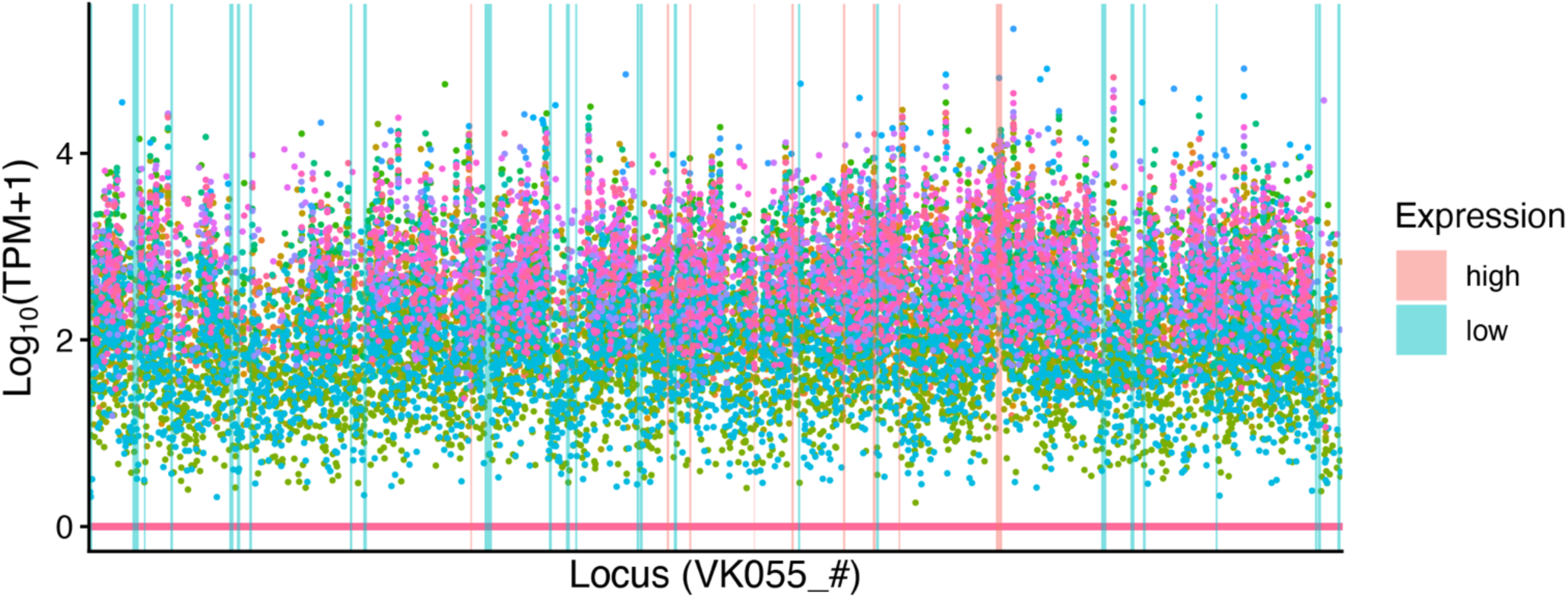
Expression of genes across the KPPR1 genome in the gut. Transcripts per million for each KPPR1 gene (VK055 locus) was plotted across the genome. Each datapoint is an individual sample, and rectangles represent high and low expression stretches of the genome. High and low expression stretches were defined as ≥ 10 kb stretches where all genes were expressed in the top or bottom 25% of all genes.

**Supplementary Figure 20.**
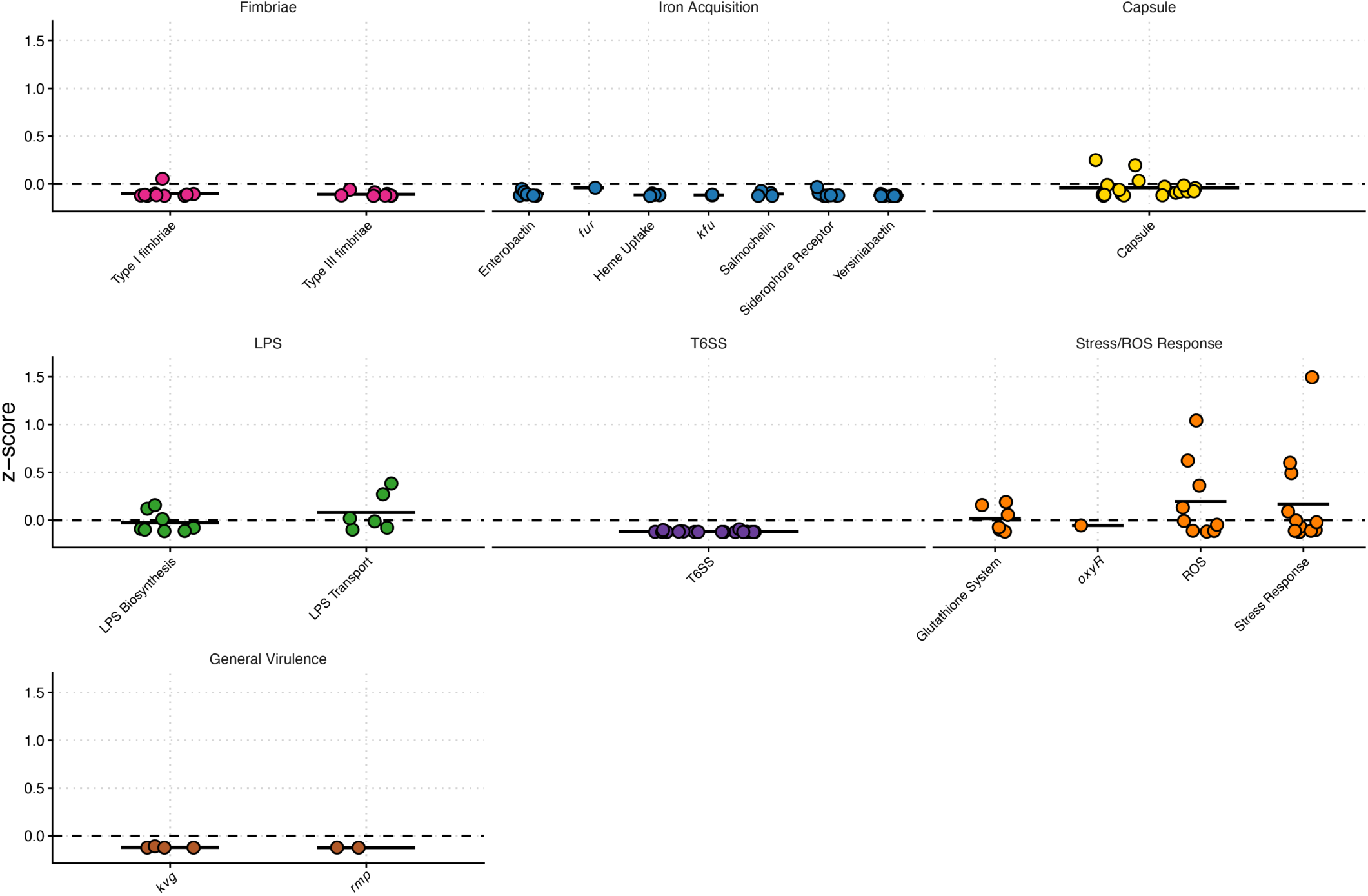
Canonical Kp virulence factors are not highly expressed in the gut. *z*-scores summarizing Kp gene expression in the gut was grouped by the functional categories: fimbriae, iron acquisition, capsule, lipopolysaccharide (LPS), type VI secretion system (T6SS), stress/reactive oxygen species (ROS) response, and general virulence. Each datapoint is an individual gene, and the dashed line in each graph represents the mean relative abundance of the genes within that functional category. Genes included in each functional category are in **Supplementary Table 3**.

**Supplementary Figure 21.**
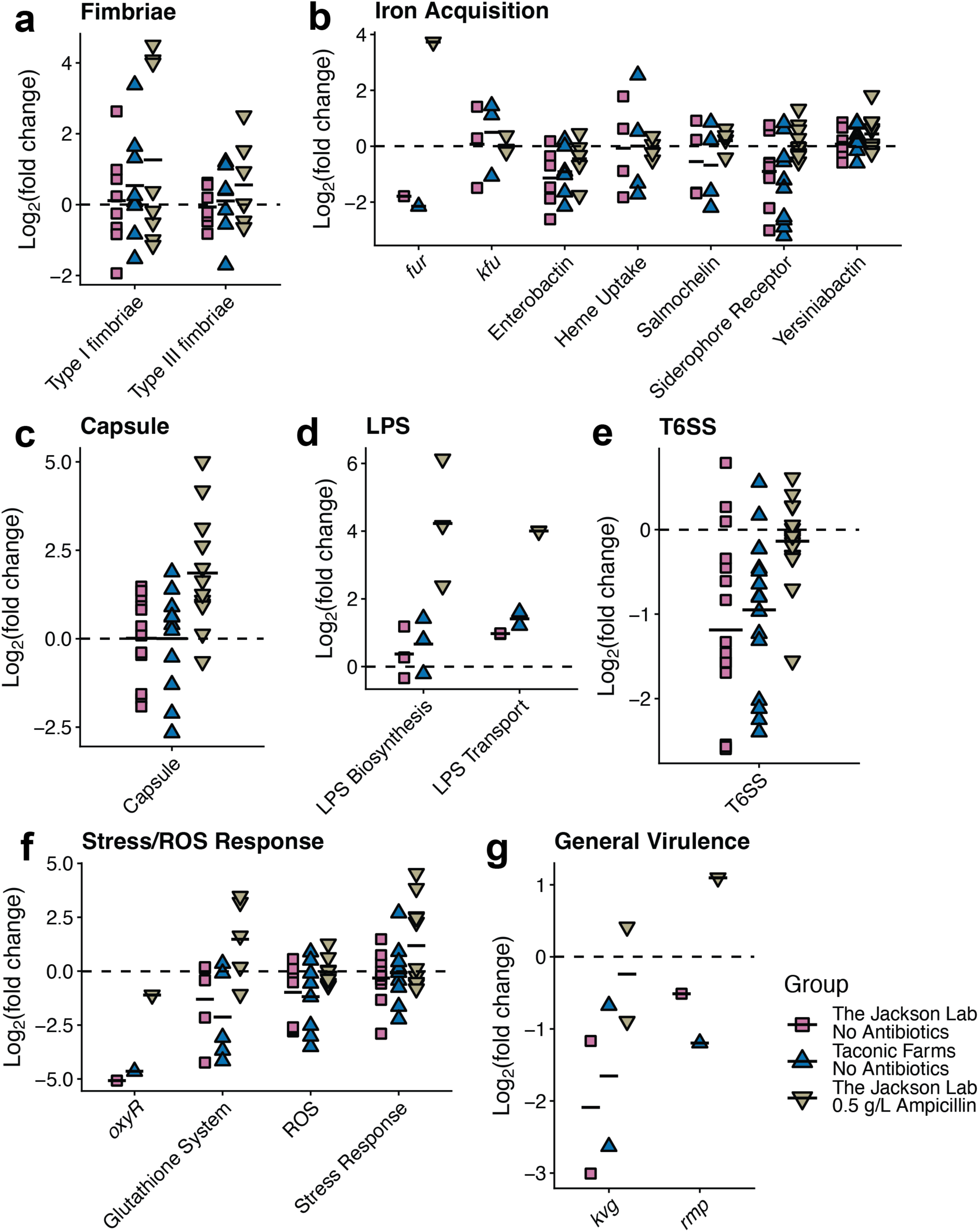
Canonical Kp virulence factors have minimal impact on gut fitness. The log_2_(FC_output/input_) values summarizing Kp fitness was grouped by the functional categories: fimbriae (**a**), iron acquisition (**b**), capsule (**c**), lipopolysaccharide (LPS, **d**), type VI secretion system (T6SS, **e**), stress/reactive oxygen species (ROS) response (**f**), and general virulence (**g**). Each datapoint is an individual gene, and the dashed line in each graph represents the mean log_2_(FC_output/input_) of the genes within that functional category. Genes included in each functional category are in **Supplementary Table 3**.

**Supplementary Figure 22.**
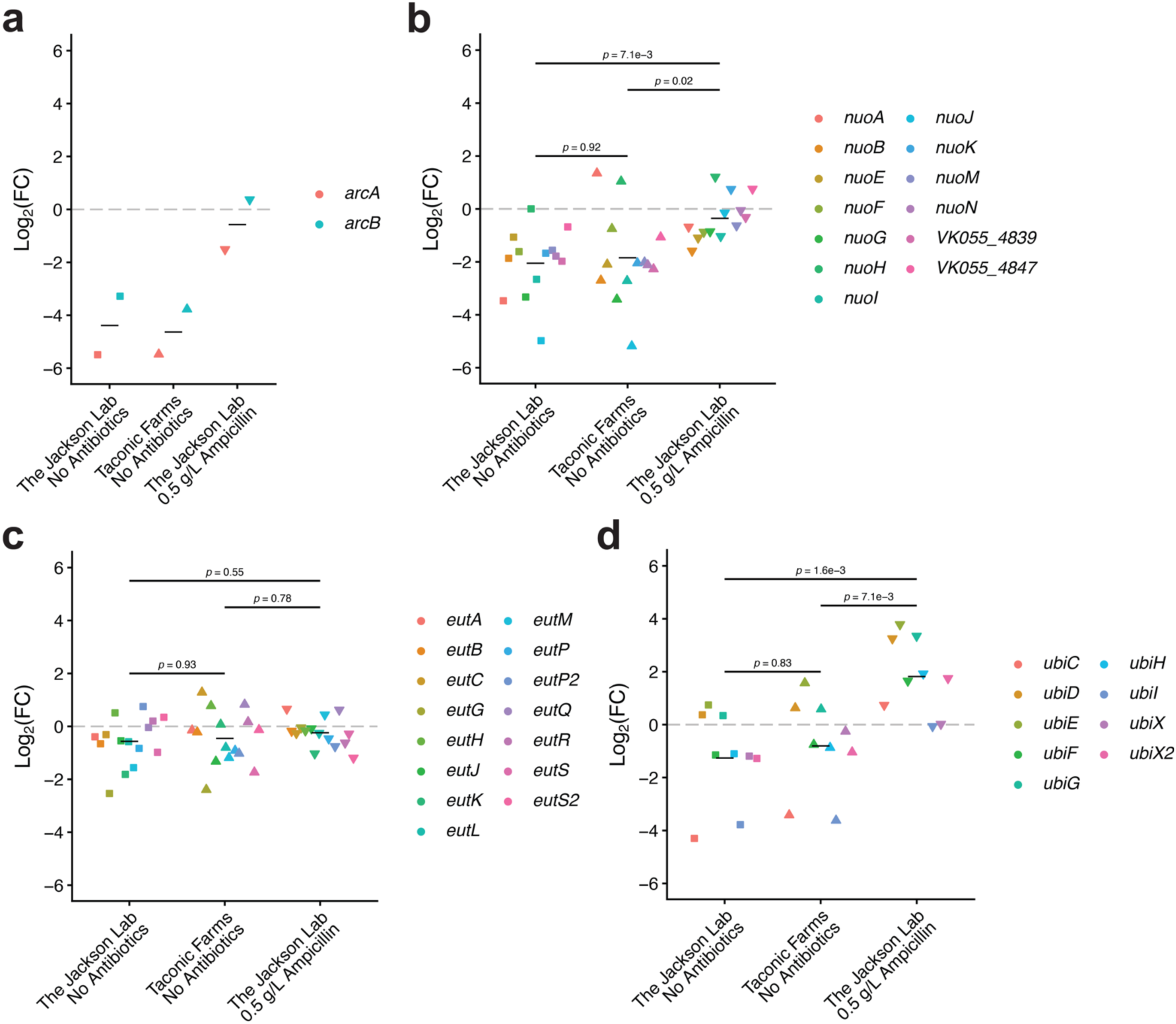
Metabolic Kp factors are important for gut fitness. The log_2_(FC_output/input_) values summarizing Kp fitness was grouped by locus: *arc* (**a**), *nuo* (**b**), *eut* (**c**), and *ubi* (**d**). Each datapoint is an individual gene, and *p-*values represent Tukey’s post-hoc multiple comparison test following two-way ANOVA.

**Supplementary Figure 23.**
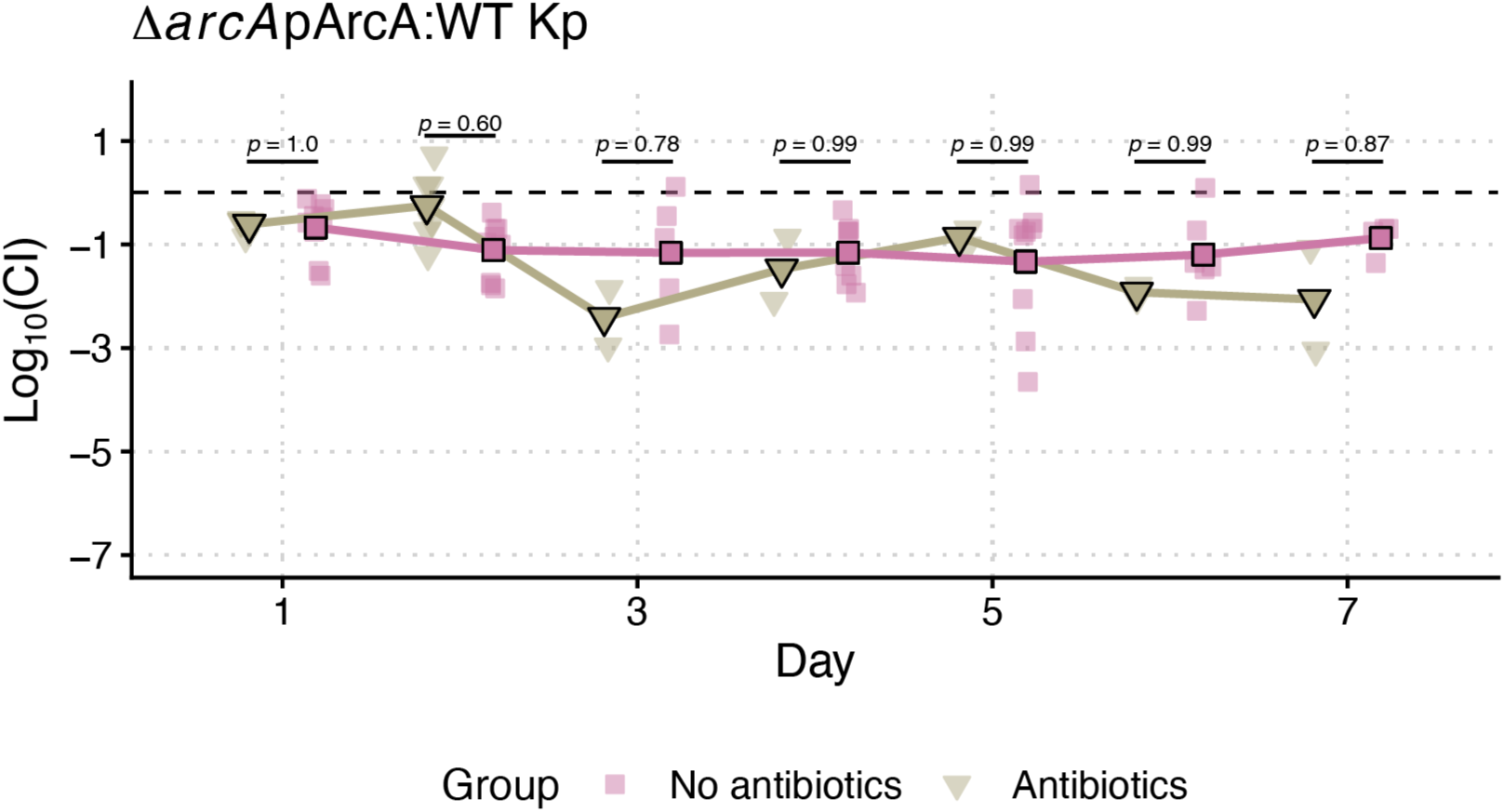
Complementation of *arcA in vivo*. Six-to-eight-week-old C57BL/6J mice from barrier RB07 (The Jackson Labs) were colonized with 10^8^ CFUs of WT KPPR1 competed with Δ*arcA*pArcA with and without 0.5 g/L ampicillin treatment in a 1:1 ratio. Fecal bacterial burden was measured daily, and log_10_ competitive index of the mutant strain compared to the WT strain was calculated for each mouse strain (N = 8-10 per group). Each datapoint is individual mouse, and the large symbol connected by lines indicates the mean each dataset, and *p-*values represent Tukey’s post-hoc multiple comparison test following two-way ANOVA.

**Supplementary Figure 24.**
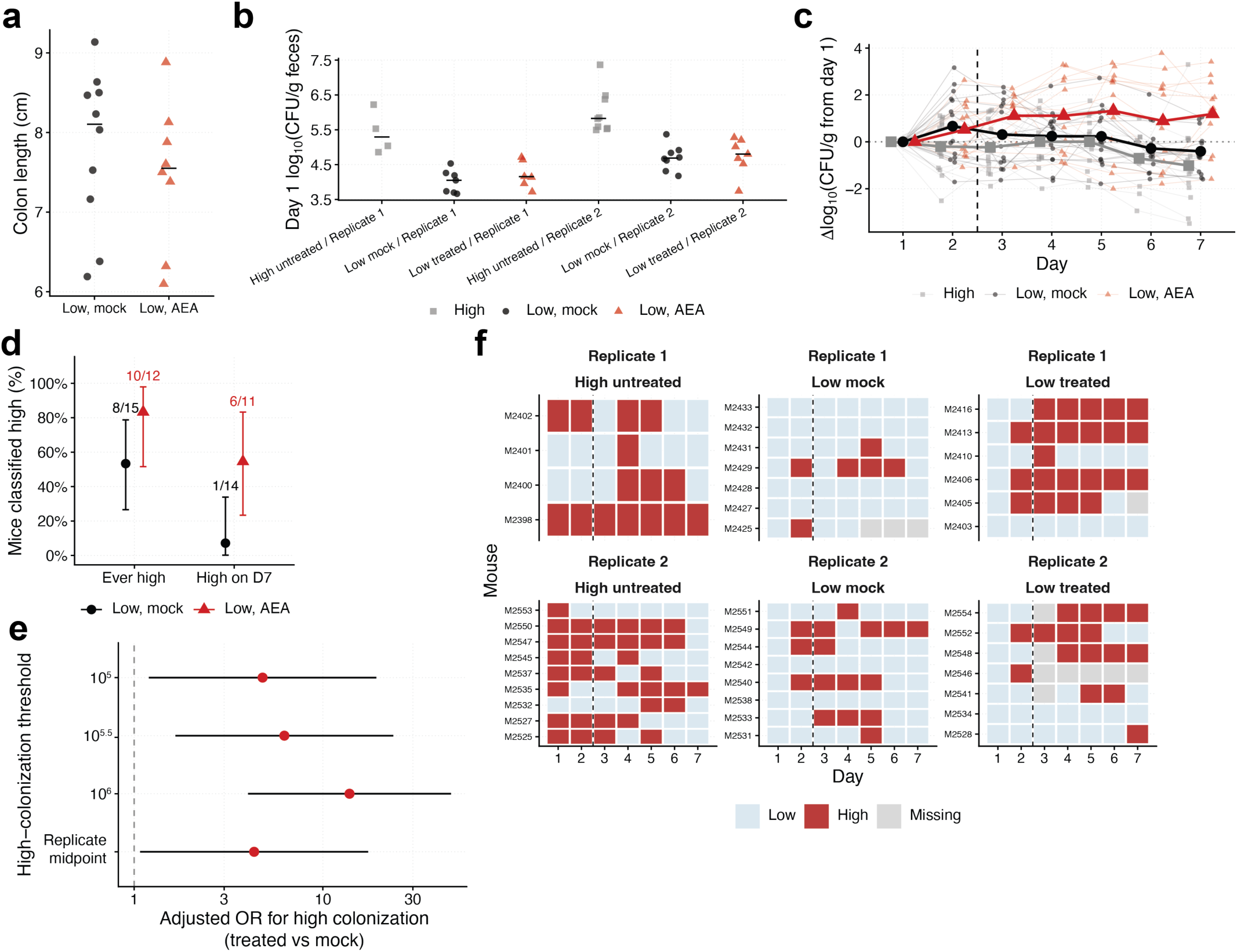
Longitudinal and sensitivity analyses of environmentally induced changes in Kp colonization. Six-to-eight-week-old C57BL/6NCrl mice (barrier H44) were colonized with Kp and assigned to high- or low-colonization groups one day after inoculation. Low-colonization mice were mock-treated or administered low-dose DSS, nitrate, and fumarate during the treatment-response period (days 3-7). Day 1 Kp colonization density is shown by experimental replicate and initial colonization group (**b**). Longitudinal Kp density was normalized to each mouse’s day 1 abundance and expressed as the difference in log_10_ CFU/g (**c**). The proportion of initially low-colonization mice that reached the high-colonization threshold at any point during days 3–7 was compared with the proportion remaining above the threshold on day 7 (**d**). Sensitivity of the longitudinal treatment effect to alternative high-colonization thresholds (≥10^5^, ≥10^5.5^, and ≥10^6^ CFU/g) and replicate-specific classification thresholds (**e**). Individual-mouse colonization states were classified as high (≥10^5.5^ CFU/g) or low and displayed longitudinally, with mice grouped by treatment and experimental replicate (**f**). Missing data are due to lack of sample or death. For **b**, each data point represents an individual mouse. For **c**, individual trajectories and group means with 95% confidence intervals are shown. For **d**, proportions represent the number of mice meeting the indicated criterion divided by the number with available observations, and group comparisons were assessed using Fisher’s exact test. For **e**, odds ratios and 95% confidence intervals were estimated using binomial GEE accounting for repeated observations within mice, experimental replicate, time, and baseline colonization density. For **f**, individual rows represent mice, columns represent experimental days, and missing observations are indicated separately.

**Supplementary Figure 25.**
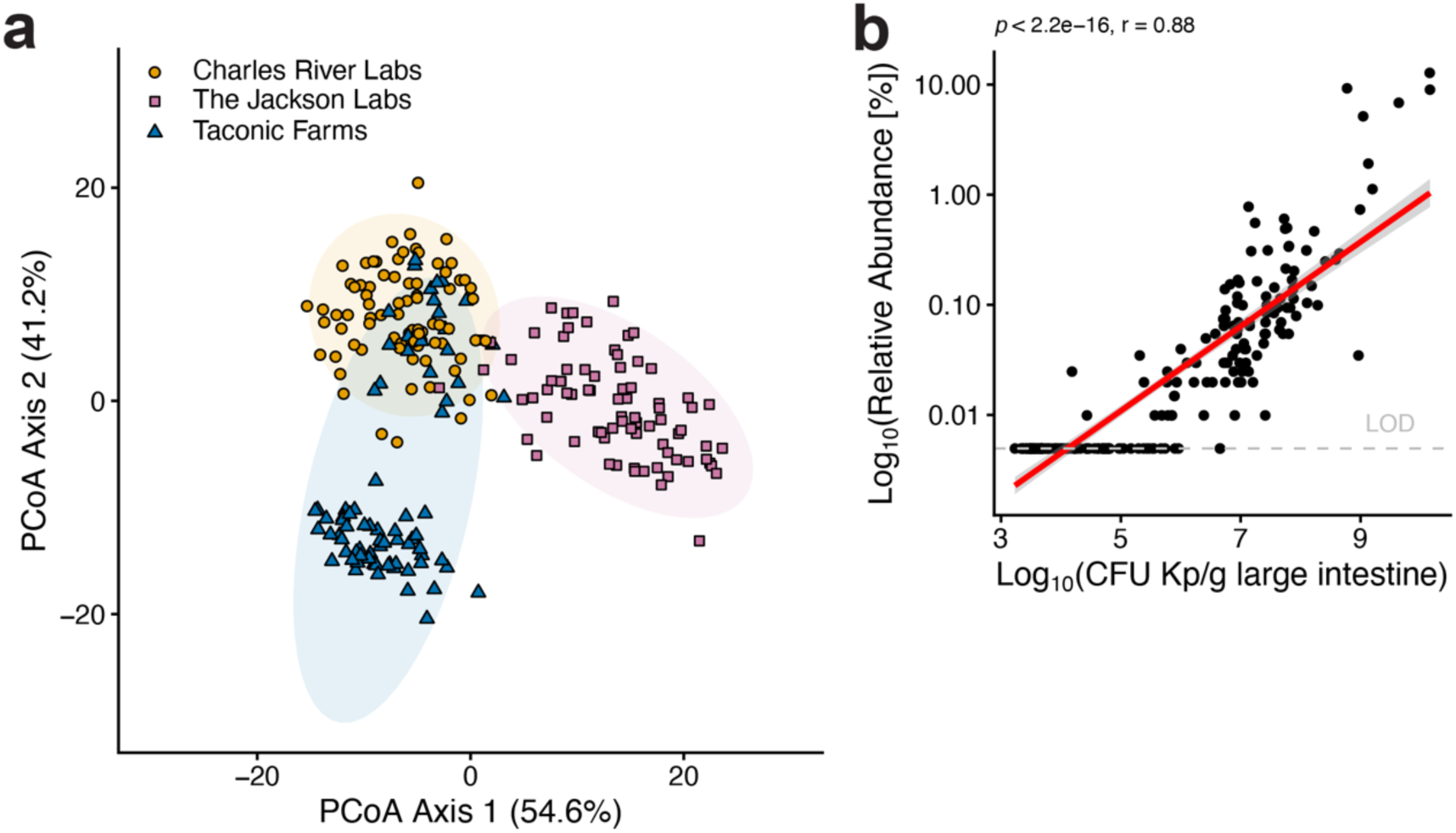
Interrogation of post-inoculation large intestinal samples for cross-species comparison. Post-inoculation large intestinal contents from Kp colonized were subjected to 16S rRNA gene sequencing to determine differences in gut microbial community structure (robust Aitchison distance, OTUs, **a**). Kp relative abundance in these samples was correlated to culture-based measurements of Kp gut colonization density (Spearman, **b**). Each data point is an individual sample.

**Supplementary Figure 26.**
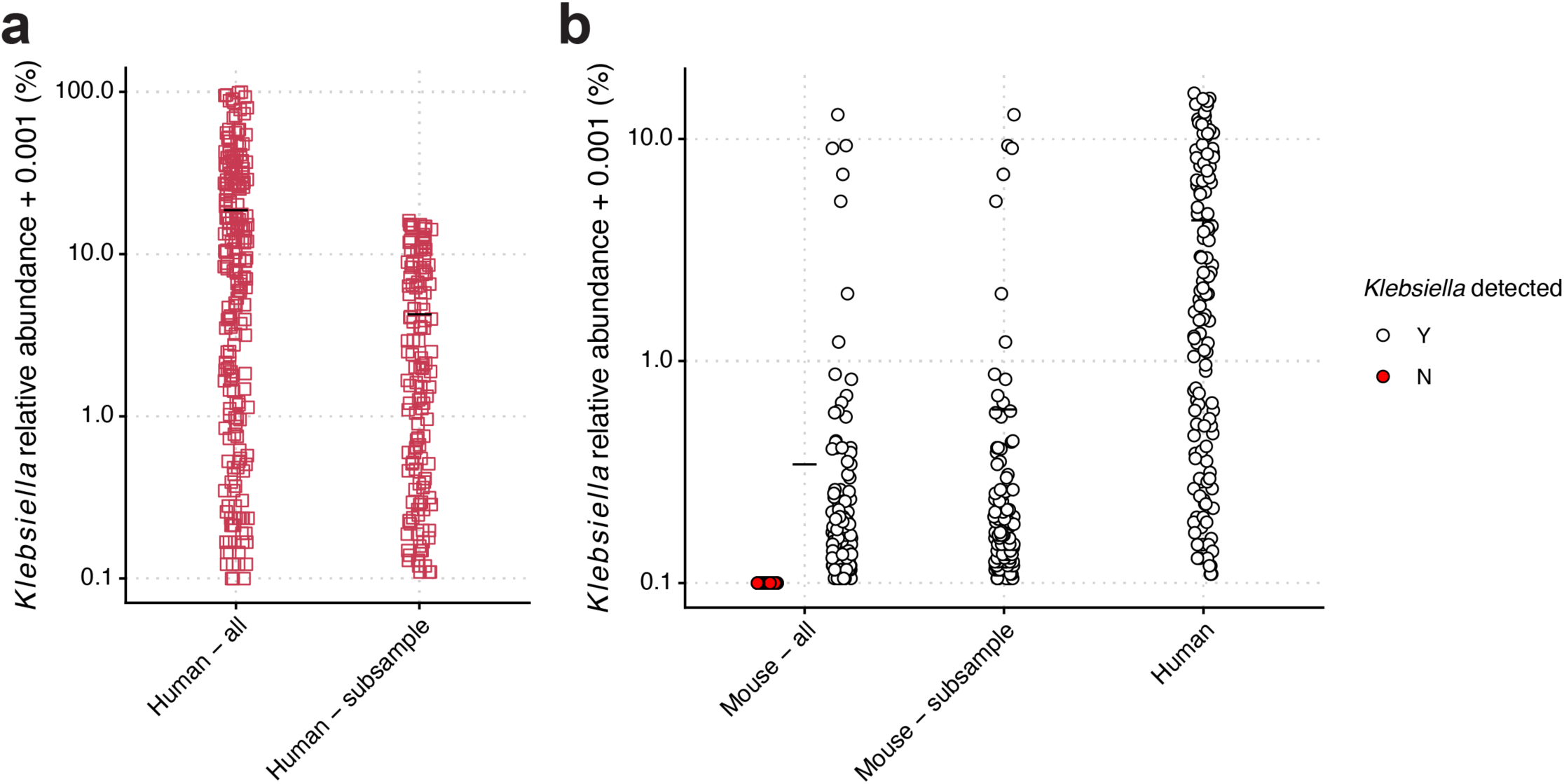
Summary of human and mouse subsampling for cross-species comparisons. Kp relative abundance for human (**a**) and mouse (**b**) pre- and post-subsampling. Each data point is an individual sample, and horizontal lines indicate the mean of each dataset.

### Supplementary tables

**Supplementary Table 1.** Network statistics.

| *Vendor* | *Metric* | *Low* | *High* | *p-value* |
|---|---|---|---|---|
| *All* | Clustering coefficient | 0.16 | 0.20 | 0.20 |
|  | Modularity | 0.54 | 0.53 | 0.64 |
|  | Positive edge percentage | 75.45 | 71.76 | 0.17 |
|  | Edge density | 0.04 | 0.04 | 0.31 |
|  | Natural connectivity | 0.01 | 0.01 | 0.29 |
| *Charles River* | Clustering coefficient | 0.17 | 0.11 | 0.29 |
|  | Modularity | 0.66 | 0.62 | 0.27 |
|  | Positive edge percentage | 84.10 | 78.87 | 0.13 |
|  | Edge density | 0.03 | 0.03 | 0.24 |
|  | Natural connectivity | 0.01 | 0.01 | 0.48 |
| *The Jackson Labs* | Clustering coefficient | 0.21 | 0.19 | 0.87 |
|  | Modularity | 0.82 | 0.67 | 0.74 |
|  | Positive edge percentage | 65.31 | 59.62 | 0.76 |
|  | Edge density | 0.01 | 0.03 | 0.97 |
|  | Natural connectivity | 0.01 | 0.01 | 0.90 |
| *Taconic Farms* | Clustering coefficient | 0.13 | 0.21 | 0.18 |
|  | Modularity | 0.67 | 0.65 | 0.72 |
|  | Positive edge percentage | 79.55 | 77.27 | 0.58 |
|  | Edge density | 0.02 | 0.03 | 0.23 |
|  | Natural connectivity | 0.01 | 0.01 | 0.31 |

**Supplementary Table 2.**

| *Locus* | *Type* | *Class* | *Gene* | *The Jackson Labs No Antibiotics Log<sub>2</sub>(FC)* | *Taconic Farms No Antibiotics Log<sub>2</sub>(FC)* | *The Jackson Labs + 0.5 g/L Ampicillin Log<sub>2</sub>(FC)* |
|---|---|---|---|---|---|---|
| *VK055_0012* | Low | Microbiome dependent |  | -2.78 | -3.26 | -1.35 |
| *VK055_0015* | High | Microbiome dependent |  | 1.29 | 1.46 | -0.22 |
| *VK055_0018* | High | Taconic Farms No Antibiotics |  | 1.20 | 1.87 | 0.23 |
| *VK055_0022* | Low | The Jackson Labs No Antibiotics |  | -3.78 | -1.72 | -0.53 |
| *VK055_0028* | High | The Jackson Labs No Antibiotics |  | 0.97 | 0.96 | -0.06 |
| *VK055_0038* | Low | Microbiome dependent | *dapA2* | -2.49 | -3.22 | -0.70 |
| *VK055_0054* | Low | The Jackson Labs No Antibiotics | *otsB* | -2.67 | -1.68 | -0.39 |
| *VK055_0062* | Low | Taconic Farms No Antibiotics | *cmoB* | -2.18 | -3.21 | -0.60 |
| *VK055_0063* | Low | Microbiome dependent | *cmoA* | -3.46 | -4.04 | -0.88 |
| *VK055_0065* | Low | Microbiome dependent |  | -2.30 | -2.29 | -0.41 |
| *VK055_0066* | Low | Microbiome dependent |  | -3.30 | -2.98 | 0.22 |
| *VK055_0073* | Low | Microbiome dependent |  | -2.73 | -3.50 | -0.69 |
| *VK055_0074* | Low | Microbiome dependent |  | -2.65 | -3.20 | -0.25 |
| *VK055_0077* | Low | Microbiome independent | *msbB* | -2.47 | -3.44 | -2.69 |
| *VK055_0086* | Low | Taconic Farms No Antibiotics |  | -2.08 | -3.73 | -1.01 |
| *VK055_0091* | Low | Taconic Farms No Antibiotics |  | -1.76 | -2.63 | -0.42 |
| *VK055_0095* | Low | The Jackson Labs No Antibiotics |  | -4.26 | -2.61 | -0.74 |
| *VK055_0106* | Low | Microbiome dependent | *kdgR* | -2.61 | -3.74 | -0.38 |
| *VK055_0108* | Low | The Jackson Labs No Antibiotics | *mgrB* | -2.31 | -1.93 | 1.51 |
| *VK055_0111* | High | Taconic Farms No Antibiotics | *ftsI* | 0.36 | 1.24 | 0.21 |
| *VK055_0128* | High | The Jackson Labs + 0.5 g/L Ampicillin | *fadD* | -0.61 | 0.03 | 2.04 |
| *VK055_0131* | High | The Jackson Labs + 0.5 g/L Ampicillin | *minD* | -0.33 | -0.14 | 1.90 |
| *VK055_0132* | High | The Jackson Labs + 0.5 g/L Ampicillin | *minC* | -0.09 | -0.26 | 2.11 |
| *VK055_0134* | Low | The Jackson Labs No Antibiotics | *fahHD1* | -2.41 | -1.88 | -0.35 |
| *VK055_0152* | Low | The Jackson Labs No Antibiotics |  | -3.35 | 0.77 | 0.11 |
| *VK055_0168* | High | Taconic Farms No Antibiotics |  | 0.55 | 1.34 | 0.97 |
| *VK055_0179* | Low | The Jackson Labs No Antibiotics |  | -3.68 | -2.28 | -0.19 |
| *VK055_0210* | Low | The Jackson Labs No Antibiotics | *sulP* | -3.25 | -1.90 | -1.17 |
| *VK055_0217* | Low | Microbiome independent | *prmC* | -5.50 | -5.22 | -2.59 |
| *VK055_0227* | High | The Jackson Labs + 0.5 g/L Ampicillin |  | -0.12 | -0.12 | 1.74 |
| *VK055_0228* | Low | Taconic Farms No Antibiotics |  | -2.12 | -3.00 | -0.11 |
| *VK055_0236* | High | Microbiome independent | *narK* | 0.93 | 1.42 | 2.91 |
| *VK055_0239* | High | The Jackson Labs No Antibiotics | *narH* | 1.18 | 0.71 | 1.43 |
| *VK055_0246* | High | Taconic Farms No Antibiotics | *purU* | -0.50 | 1.53 | 0.58 |
| *VK055_0254* | High | The Jackson Labs + 0.5 g/L Ampicillin | *adhE* | 0.06 | 0.27 | 3.44 |
| *VK055_0265* | Low | Taconic Farms No Antibiotics | *cls* | -1.31 | -2.19 | 1.12 |
| *VK055_0270* | Low | Microbiome dependent |  | -2.29 | -2.31 | 0.57 |
| *VK055_0273* | Low | The Jackson Labs No Antibiotics |  | -3.01 | -3.48 | -0.33 |
| *VK055_0288* | Low | The Jackson Labs No Antibiotics | *metQ* | -3.16 | -1.89 | -0.36 |
| *VK055_0295* | Low | Microbiome dependent | *ydiA* | -2.35 | -2.80 | -0.02 |
| *VK055_0307* | Low | Microbiome dependent |  | -2.61 | -2.76 | -1.03 |
| *VK055_0328* | Low | Taconic Farms No Antibiotics |  | -1.98 | -3.10 | -0.70 |
| *VK055_0334* | High | Taconic Farms No Antibiotics |  | -0.72 | 1.80 | 0.07 |
| *VK055_0337* | High | The Jackson Labs + 0.5 g/L Ampicillin |  | 0.86 | 0.61 | 1.88 |
| *VK055_0343* | High | The Jackson Labs + 0.5 g/L Ampicillin |  | -0.04 | 0.01 | 1.99 |
| *VK055_0354* | High | The Jackson Labs No Antibiotics |  | 1.23 | -0.10 | 0.02 |
| *VK055_0362* | Low | The Jackson Labs No Antibiotics |  | -2.29 | -1.48 | -0.23 |
| *VK055_0365* | Low | The Jackson Labs No Antibiotics | *artP* | -2.54 | -2.07 | -1.04 |
| *VK055_0366* | High | Taconic Farms No Antibiotics |  | 0.74 | 1.21 | 0.59 |
| *VK055_0377* | Low | The Jackson Labs No Antibiotics |  | -3.62 | -2.06 | -0.70 |
| *VK055_0409* | High | Taconic Farms No Antibiotics |  | -1.80 | 1.26 | 0.52 |
| *VK055_0418* | High | The Jackson Labs No Antibiotics |  | 0.89 | 1.09 | -0.21 |
| *VK055_0439* | High | Taconic Farms No Antibiotics |  | 0.88 | 1.02 | 0.71 |
| *VK055_0441* | High | The Jackson Labs No Antibiotics |  | 1.34 | 0.91 | 0.23 |
| *VK055_0442* | Low | The Jackson Labs No Antibiotics |  | -2.69 | -0.88 | 0.31 |
| *VK055_0455* | High | The Jackson Labs No Antibiotics |  | 0.90 | 0.16 | 0.38 |
| *VK055_0466* | High | The Jackson Labs No Antibiotics |  | 1.00 | 1.46 | 1.30 |
| *VK055_0469* | Low | The Jackson Labs No Antibiotics |  | -2.25 | -1.80 | -0.19 |
| *VK055_0480* | Low | Microbiome dependent |  | -2.91 | -2.75 | -0.16 |
| *VK055_0481* | High | The Jackson Labs No Antibiotics |  | 1.19 | -0.05 | 0.27 |
| *VK055_0504* | Low | The Jackson Labs No Antibiotics | *bphK* | -3.47 | -2.29 | -0.33 |
| *VK055_0515* | High | The Jackson Labs No Antibiotics |  | 1.16 | 0.69 | 0.47 |
| *VK055_0535* | Low | Taconic Farms No Antibiotics |  | -2.21 | -3.19 | -0.23 |
| *VK055_0559* | Low | Microbiome dependent |  | -2.50 | -2.55 | -1.18 |
| *VK055_0562* | Low | Taconic Farms No Antibiotics |  | -1.77 | -2.65 | -0.08 |
| *VK055_0563* | High | The Jackson Labs No Antibiotics |  | 1.06 | 0.48 | 0.32 |
| *VK055_0564* | High | Taconic Farms No Antibiotics |  | 1.14 | 1.34 | 0.28 |
| *VK055_0578* | Low | Microbiome dependent |  | -3.09 | -2.56 | -0.32 |
| *VK055_0583* | High | The Jackson Labs + 0.5 g/L Ampicillin |  | -0.04 | -0.01 | 1.89 |
| *VK055_0586* | Low | Taconic Farms No Antibiotics |  | -0.46 | -2.15 | -0.56 |
| *VK055_0588* | Low | The Jackson Labs No Antibiotics | *pptA* | -2.96 | -1.71 | -0.14 |
| *VK055_0599* | Low | The Jackson Labs No Antibiotics |  | -2.52 | -2.07 | -0.17 |
| *VK055_0600* | Low | Microbiome dependent | *narI2* | -2.46 | -2.26 | -0.37 |
| *VK055_0631* | Low | Microbiome dependent |  | -2.66 | -2.34 | 0.28 |
| *VK055_0635* | High | Microbiome dependent |  | 1.16 | 1.43 | 0.63 |
| *VK055_0659* | High | Taconic Farms No Antibiotics |  | 0.50 | 1.80 | 0.07 |
| *VK055_0662* | High | Taconic Farms No Antibiotics |  | -0.14 | 1.50 | -0.03 |
| *VK055_0670* | Low | The Jackson Labs No Antibiotics |  | -3.83 | -0.02 | -0.49 |
| *VK055_0680* | Low | The Jackson Labs No Antibiotics |  | -2.51 | -1.12 | -0.67 |
| *VK055_0689* | Low | The Jackson Labs No Antibiotics |  | -2.68 | -1.93 | -0.43 |
| *VK055_0690* | Low | The Jackson Labs No Antibiotics |  | -2.96 | 0.37 | -0.12 |
| *VK055_0705* | High | The Jackson Labs + 0.5 g/L Ampicillin |  | -2.04 | -1.57 | 8.08 |
| *VK055_0723* | Low | Microbiome dependent |  | -2.49 | -2.35 | -0.19 |
| *VK055_0724* | Low | The Jackson Labs No Antibiotics |  | -2.65 | -2.30 | -0.20 |
| *VK055_0740* | High | Microbiome dependent |  | 0.89 | 1.18 | 0.96 |
| *VK055_0749* | High | The Jackson Labs No Antibiotics |  | 0.84 | 0.28 | -0.16 |
| *VK055_0750* | High | The Jackson Labs No Antibiotics | *alsE* | 1.18 | 0.97 | 1.56 |
| *VK055_0757* | High | The Jackson Labs No Antibiotics |  | 1.31 | 0.15 | 1.20 |
| *VK055_0784* | Low | Taconic Farms No Antibiotics |  | -2.27 | -3.18 | -0.79 |
| *VK055_0807* | Low | Taconic Farms No Antibiotics |  | -1.68 | -2.19 | 0.38 |
| *VK055_0817* | High | The Jackson Labs + 0.5 g/L Ampicillin |  | 0.38 | 1.00 | 3.03 |
| *VK055_0818* | High | Taconic Farms No Antibiotics |  | 0.53 | 1.10 | 0.14 |
| *VK055_0837* | High | Microbiome dependent |  | 1.55 | 1.19 | 0.22 |
| *VK055_0850* | Low | Taconic Farms No Antibiotics | *uxaB* | -0.52 | -2.21 | -0.05 |
| *VK055_0864* | Low | The Jackson Labs No Antibiotics | *gyaR* | -2.42 | -1.57 | -0.12 |
| *VK055_0866* | Low | Taconic Farms No Antibiotics |  | -1.17 | -2.37 | 0.24 |
| *VK055_0872* | Low | Microbiome dependent | *marB* | -2.56 | -2.12 | -0.85 |
| *VK055_0889* | Low | The Jackson Labs No Antibiotics |  | -2.22 | -1.85 | 0.28 |
| *VK055_0908* | Low | The Jackson Labs No Antibiotics |  | -2.96 | -2.39 | -1.01 |
| *VK055_0933* | High | The Jackson Labs No Antibiotics |  | 1.20 | 0.85 | 0.06 |
| *VK055_0944* | Low | The Jackson Labs No Antibiotics |  | -2.47 | -0.72 | 0.57 |
| *VK055_0952* | Low | The Jackson Labs No Antibiotics |  | -3.01 | -2.14 | -0.83 |
| *VK055_0954* | Low | Taconic Farms No Antibiotics |  | -1.91 | -2.15 | 0.04 |
| *VK055_0963* | High | The Jackson Labs + 0.5 g/L Ampicillin | *pcaF* | -0.51 | 0.62 | 1.86 |
| *VK055_0967* | High | The Jackson Labs + 0.5 g/L Ampicillin |  | 0.12 | 0.09 | 2.26 |
| *VK055_0970* | Low | Taconic Farms No Antibiotics |  | -1.85 | -2.19 | 0.45 |
| *VK055_0971* | High | Microbiome dependent | *ydaH* | 0.89 | 1.35 | 0.75 |
| *VK055_0978* | Low | The Jackson Labs + 0.5 g/L Ampicillin | *pntA* | -1.88 | -1.50 | -1.67 |
| *VK055_0979* | High | The Jackson Labs No Antibiotics |  | 1.49 | 1.70 | -0.47 |
| *VK055_0981* | Low | Microbiome dependent |  | -2.27 | -3.19 | 0.74 |
| *VK055_0992* | Low | Taconic Farms No Antibiotics |  | -0.91 | -3.13 | 1.15 |
| *VK055_0993* | Low | Microbiome dependent |  | -3.05 | -3.21 | -0.06 |
| *VK055_1004* | Low | The Jackson Labs No Antibiotics |  | -2.63 | -1.69 | -0.38 |
| *VK055_1006* | Low | The Jackson Labs No Antibiotics | *gap* | -2.43 | -1.36 | 0.01 |
| *VK055_1018* | High | Taconic Farms No Antibiotics | *gdhA* | 0.25 | 1.34 | 0.85 |
| *VK055_1019* | High | Taconic Farms No Antibiotics |  | 0.70 | 1.56 | -0.47 |
| *VK055_1025* | Low | The Jackson Labs No Antibiotics |  | -2.61 | -1.82 | -0.35 |
| *VK055_1029* | High | Taconic Farms No Antibiotics | *paaY* | -0.77 | 1.18 | -0.46 |
| *VK055_1036* | Low | Taconic Farms No Antibiotics |  | -0.61 | -2.27 | 1.06 |
| *VK055_1051* | Low | Taconic Farms No Antibiotics |  | -1.68 | -2.16 | -0.31 |
| *VK055_1063* | Low | Microbiome dependent |  | -3.10 | -3.03 | -0.21 |
| *VK055_1070* | Low | The Jackson Labs No Antibiotics |  | -2.30 | -1.12 | -0.57 |
| *VK055_1074* | Low | The Jackson Labs No Antibiotics |  | -2.26 | -0.49 | -0.48 |
| *VK055_1079* | Low | Microbiome dependent |  | -2.38 | -2.78 | -0.79 |
| *VK055_1082* | Low | Taconic Farms No Antibiotics |  | 0.82 | -2.30 | -0.30 |
| *VK055_1087* | High | Taconic Farms No Antibiotics |  | 1.26 | 1.54 | -0.38 |
| *VK055_1105* | Low | Microbiome dependent | *impC2* | -2.58 | -2.25 | -0.30 |
| *VK055_1142* | High | Taconic Farms No Antibiotics | *tyrR* | 0.60 | 1.06 | 1.33 |
| *VK055_1152* | Low | The Jackson Labs No Antibiotics | *pspF* | -2.42 | -1.49 | -0.04 |
| *VK055_1156* | High | The Jackson Labs No Antibiotics |  | 1.27 | 0.23 | 0.28 |
| *VK055_1161* | High | The Jackson Labs + 0.5 g/L Ampicillin | *sapF* | 0.05 | 0.46 | 2.56 |
| *VK055_1181* | Low | The Jackson Labs No Antibiotics | *cysB* | -2.42 | -1.42 | -0.18 |
| *VK055_1191* | High | The Jackson Labs + 0.5 g/L Ampicillin |  | -0.48 | -0.44 | 2.67 |
| *VK055_1193* | High | Taconic Farms No Antibiotics | *trpE* | -0.09 | 1.23 | 0.68 |
| *VK055_1202* | Low | Taconic Farms No Antibiotics |  | -2.02 | -2.49 | 0.45 |
| *VK055_1206* | High | Taconic Farms No Antibiotics |  | 0.45 | 1.85 | 0.73 |
| *VK055_1210* | Low | The Jackson Labs No Antibiotics |  | -2.81 | -1.89 | -0.71 |
| *VK055_1212* | High | The Jackson Labs + 0.5 g/L Ampicillin | *ispZ* | 0.83 | 0.62 | 2.38 |
| *VK055_1224* | Low | Taconic Farms No Antibiotics |  | -1.62 | -3.21 | -1.04 |
| *VK055_1233* | Low | The Jackson Labs No Antibiotics | *astE2* | -2.21 | -1.60 | -0.33 |
| *VK055_1236* | High | Taconic Farms No Antibiotics | *astA2* | 0.57 | 1.03 | 0.43 |
| *VK055_1245* | Low | Taconic Farms No Antibiotics |  | -1.89 | -2.72 | -0.03 |
| *VK055_1251* | High | Taconic Farms No Antibiotics |  | 0.04 | 1.05 | 1.42 |
| *VK055_1268* | High | The Jackson Labs No Antibiotics |  | 1.01 | -0.11 | -0.02 |
| *VK055_1269* | Low | Taconic Farms No Antibiotics |  | -1.83 | -3.12 | -0.54 |
| *VK055_1288* | High | The Jackson Labs No Antibiotics |  | 1.54 | 1.08 | -0.22 |
| *VK055_1293* | High | The Jackson Labs No Antibiotics |  | 2.61 | 1.04 | 0.21 |
| *VK055_1294* | High | Taconic Farms No Antibiotics |  | 0.49 | 1.34 | -0.28 |
| *VK055_1302* | Low | The Jackson Labs No Antibiotics |  | -3.55 | -2.32 | -0.33 |
| *VK055_1310* | High | The Jackson Labs No Antibiotics | *yciE2* | 1.13 | 0.92 | 0.48 |
| *VK055_1313* | Low | The Jackson Labs No Antibiotics |  | -2.89 | -2.15 | -0.86 |
| *VK055_1326* | Low | Microbiome dependent |  | -2.77 | -2.10 | -0.91 |
| *VK055_1336* | High | The Jackson Labs + 0.5 g/L Ampicillin | *tkt* | -1.39 | -1.32 | 1.88 |
| *VK055_1337* | High | Taconic Farms No Antibiotics | *tal* | 0.05 | 1.21 | 0.45 |
| *VK055_1354* | High | The Jackson Labs No Antibiotics | *ycfR* | 1.26 | 1.28 | -0.35 |
| *VK055_1357* | Low | Taconic Farms No Antibiotics |  | -0.75 | -2.53 | -0.34 |
| *VK055_1359* | Low | Taconic Farms No Antibiotics |  | -1.86 | -2.55 | 1.00 |
| *VK055_1361* | Low | The Jackson Labs + 0.5 g/L Ampicillin | *nagZ* | 0.67 | 0.04 | -1.68 |
| *VK055_1363* | Low | Microbiome independent |  | -2.73 | -3.47 | -2.36 |
| *VK055_1371* | Low | The Jackson Labs No Antibiotics | *pabC* | -2.43 | -1.96 | -0.20 |
| *VK055_1405* | High | The Jackson Labs No Antibiotics |  | 1.15 | 0.52 | -0.51 |
| *VK055_1406* | Low | Microbiome dependent |  | -3.17 | -2.62 | -0.84 |
| *VK055_1415* | High | Taconic Farms No Antibiotics |  | 0.22 | 1.20 | 0.58 |
| *VK055_1429* | Low | Microbiome dependent |  | -3.14 | -2.59 | -0.99 |
| *VK055_1437* | Low | The Jackson Labs No Antibiotics |  | -2.34 | -1.79 | -0.70 |
| *VK055_1446* | High | The Jackson Labs No Antibiotics |  | 1.33 | 0.47 | 0.08 |
| *VK055_1450* | High | The Jackson Labs No Antibiotics |  | 0.88 | -0.07 | -0.46 |
| *VK055_1453* | Low | Taconic Farms No Antibiotics |  | -1.92 | -3.05 | -0.29 |
| *VK055_1473* | Low | The Jackson Labs + 0.5 g/L Ampicillin |  | -1.57 | -0.82 | -1.69 |
| *VK055_1474* | Low | Taconic Farms No Antibiotics |  | -2.09 | -3.27 | -0.94 |
| *VK055_1480* | Low | Taconic Farms No Antibiotics |  | -1.78 | -2.44 | 0.31 |
| *VK055_1486* | Low | Taconic Farms No Antibiotics |  | -2.06 | -2.10 | -0.37 |
| *VK055_1494* | Low | Microbiome dependent | *mgsA* | -2.78 | -2.93 | -0.44 |
| *VK055_1512* | High | Microbiome independent |  | 2.81 | 2.73 | 2.92 |
| *VK055_1517* | Low | The Jackson Labs No Antibiotics | *ycbM* | -2.44 | -1.82 | -0.07 |
| *VK055_1522* | Low | Taconic Farms No Antibiotics |  | -1.98 | -2.74 | -0.57 |
| *VK055_1525* | High | The Jackson Labs No Antibiotics |  | 1.11 | 0.93 | -0.65 |
| *VK055_1527* | High | The Jackson Labs + 0.5 g/L Ampicillin | *ompC3* | -1.62 | -0.88 | 3.18 |
| *VK055_1548* | Low | The Jackson Labs + 0.5 g/L Ampicillin | *aroA* | -1.10 | -2.05 | -1.61 |
| *VK055_1549* | Low | Taconic Farms No Antibiotics | *serC* | -1.75 | -2.59 | -1.06 |
| *VK055_1552* | High | The Jackson Labs + 0.5 g/L Ampicillin | *focA* | 0.30 | 0.39 | 6.48 |
| *VK055_1553* | High | The Jackson Labs + 0.5 g/L Ampicillin | *pflB2* | -0.99 | -0.86 | 7.07 |
| *VK055_1556* | High | The Jackson Labs No Antibiotics |  | 1.95 | 1.60 | 0.29 |
| *VK055_1557* | High | Microbiome dependent |  | 1.59 | 1.53 | 0.84 |
| *VK055_1558* | High | Microbiome dependent | *dmsB2* | 1.54 | 1.70 | 1.04 |
| *VK055_1567* | Low | Microbiome dependent | *cydD* | -3.79 | -3.34 | 7.10 |
| *VK055_1567* | High | The Jackson Labs + 0.5 g/L Ampicillin | *cydD* | -3.79 | -3.34 | 7.10 |
| *VK055_1568* | Low | The Jackson Labs No Antibiotics | *cydC* | -2.78 | -0.56 | 9.33 |
| *VK055_1568* | High | The Jackson Labs + 0.5 g/L Ampicillin | *cydC* | -2.78 | -0.56 | 9.33 |
| *VK055_1578* | High | Taconic Farms No Antibiotics | *aqpZ* | 0.46 | 1.26 | 1.03 |
| *VK055_1579* | Low | The Jackson Labs No Antibiotics |  | -2.60 | -1.46 | -0.42 |
| *VK055_1583* | High | The Jackson Labs + 0.5 g/L Ampicillin |  | 1.24 | 0.43 | 2.14 |
| *VK055_1588* | High | The Jackson Labs No Antibiotics |  | 1.09 | 0.27 | 0.56 |
| *VK055_1609* | Low | Taconic Farms No Antibiotics | *grxA* | -0.42 | -3.67 | -1.07 |
| *VK055_1615* | High | The Jackson Labs No Antibiotics |  | 2.31 | -0.02 | -0.52 |
| *VK055_1616* | Low | The Jackson Labs No Antibiotics |  | -3.58 | -1.19 | -0.21 |
| *VK055_1618* | High | Microbiome independent |  | 1.19 | 1.13 | 1.80 |
| *VK055_1621* | High | Taconic Farms No Antibiotics |  | 0.03 | 1.05 | 0.15 |
| *VK055_1636* | High | The Jackson Labs No Antibiotics |  | 0.86 | 0.74 | 0.78 |
| *VK055_1668* | High | The Jackson Labs No Antibiotics | *moeB* | 1.00 | 1.02 | -0.44 |
| *VK055_1683* | Low | Microbiome dependent |  | -3.42 | -4.10 | -0.72 |
| *VK055_1688* | Low | The Jackson Labs No Antibiotics | *dps* | -2.26 | -1.04 | -0.20 |
| *VK055_1700* | High | Taconic Farms No Antibiotics |  | 0.76 | 1.20 | -0.76 |
| *VK055_1702* | High | Taconic Farms No Antibiotics |  | 0.24 | 1.45 | -0.10 |
| *VK055_1707* | Low | Microbiome independent | *ybiH* | -5.37 | -3.66 | -1.56 |
| *VK055_1709* | Low | The Jackson Labs No Antibiotics | *ccmA4* | -2.35 | -1.74 | -0.67 |
| *VK055_1710* | Low | The Jackson Labs No Antibiotics |  | -2.79 | -0.89 | -0.28 |
| *VK055_1713* | High | Microbiome dependent |  | 0.92 | 1.15 | 0.64 |
| *VK055_1714* | High | Microbiome dependent | *ybhO* | 1.15 | 1.55 | 1.64 |
| *VK055_1715* | Low | The Jackson Labs No Antibiotics |  | -3.01 | -1.16 | -0.71 |
| *VK055_1720* | High | Taconic Farms No Antibiotics | *moaB* | 1.17 | 1.61 | 0.03 |
| *VK055_1724* | High | Microbiome dependent | *basR* | 1.41 | 1.21 | 2.02 |
| *VK055_1728* | Low | The Jackson Labs No Antibiotics | *bioD* | -3.87 | -1.19 | -1.07 |
| *VK055_1733* | High | Taconic Farms No Antibiotics |  | 0.76 | 1.01 | 1.57 |
| *VK055_1735* | High | Microbiome independent | *hutH* | 0.95 | 1.33 | 2.51 |
| *VK055_1737* | High | The Jackson Labs No Antibiotics | *hutC* | 1.17 | -0.20 | -0.25 |
| *VK055_1738* | Low | Microbiome dependent | *hutG* | -2.25 | -3.39 | -1.07 |
| *VK055_1739* | Low | The Jackson Labs + 0.5 g/L Ampicillin | *hutI* | 0.11 | 0.50 | -1.74 |
| *VK055_1750* | Low | The Jackson Labs No Antibiotics |  | -2.74 | -1.68 | -0.98 |
| *VK055_1752* | Low | The Jackson Labs No Antibiotics |  | -3.20 | -0.93 | -1.04 |
| *VK055_1755* | Low | The Jackson Labs No Antibiotics | *pgl* | -2.60 | -1.55 | -0.01 |
| *VK055_1757* | Low | Taconic Farms No Antibiotics | *modD* | -0.85 | -3.44 | 1.45 |
| *VK055_1767* | Low | Microbiome dependent | *gpmA* | -4.03 | -4.49 | -1.78 |
| *VK055_1771* | Low | Taconic Farms No Antibiotics |  | -2.07 | -2.34 | -0.21 |
| *VK055_1780* | Low | Taconic Farms No Antibiotics | *ygbF* | -2.14 | -3.24 | 0.03 |
| *VK055_1782* | Low | Microbiome dependent | *tolB* | -2.38 | -2.20 | 0.44 |
| *VK055_1783* | Low | Microbiome dependent | *tolA* | -4.41 | -4.03 | -1.39 |
| *VK055_1788* | High | The Jackson Labs + 0.5 g/L Ampicillin |  | -1.53 | -0.15 | 8.17 |
| *VK055_1789* | Low | The Jackson Labs No Antibiotics | *cydB* | -2.37 | -1.92 | 8.65 |
| *VK055_1789* | High | The Jackson Labs + 0.5 g/L Ampicillin | *cydB* | -2.37 | -1.92 | 8.65 |
| *VK055_1790* | Low | Microbiome dependent | *cydA* | -3.82 | -2.08 | 8.74 |
| *VK055_1790* | High | The Jackson Labs + 0.5 g/L Ampicillin | *cydA* | -3.82 | -2.08 | 8.74 |
| *VK055_1793* | Low | Microbiome dependent | *sucD* | -2.69 | -3.12 | -0.54 |
| *VK055_1794* | Low | Microbiome dependent | *sucC* | -2.57 | -3.15 | -0.39 |
| *VK055_1797* | Low | Taconic Farms No Antibiotics | *sdhB* | -1.79 | -3.33 | -1.27 |
| *VK055_1798* | Low | Taconic Farms No Antibiotics | *sdhA* | -2.05 | -2.93 | -0.89 |
| *VK055_1799* | Low | The Jackson Labs No Antibiotics | *sdhD* | -2.52 | -1.76 | -0.29 |
| *VK055_1802* | Low | Taconic Farms No Antibiotics | *gltA* | -1.79 | -2.13 | -0.45 |
| *VK055_1809* | High | Microbiome dependent |  | 1.27 | 1.23 | 0.91 |
| *VK055_1827* | Low | The Jackson Labs No Antibiotics |  | -3.33 | -0.72 | -0.18 |
| *VK055_1832* | Low | The Jackson Labs No Antibiotics | *nagB* | -2.27 | -1.01 | 0.03 |
| *VK055_1833* | Low | Microbiome dependent | *nagA* | -3.62 | -2.90 | -0.24 |
| *VK055_1848* | Low | Microbiome dependent |  | -3.72 | -3.30 | -1.03 |
| *VK055_1853* | High | Microbiome independent |  | 1.37 | 1.93 | 2.30 |
| *VK055_1855* | Low | Taconic Farms No Antibiotics |  | -1.63 | -2.19 | -0.57 |
| *VK055_1868* | Low | Microbiome independent | *dacC* | -2.35 | -3.22 | -2.64 |
| *VK055_1875* | High | Microbiome independent |  | 1.59 | 1.97 | 5.32 |
| *VK055_1882* | Low | Microbiome dependent | *ahpF* | -2.70 | -3.02 | -0.67 |
| *VK055_1883* | Low | Microbiome dependent | *ahpC* | -2.79 | -3.51 | -0.66 |
| *VK055_1901* | High | The Jackson Labs No Antibiotics |  | 1.03 | 1.24 | 0.45 |
| *VK055_1911* | Low | Taconic Farms No Antibiotics |  | -0.99 | -2.10 | 0.04 |
| *VK055_1919* | High | Microbiome dependent |  | 1.08 | 2.61 | 0.09 |
| *VK055_1927* | Low | Microbiome independent | *entS* | -2.61 | -2.15 | -1.76 |
| *VK055_1930* | Low | Microbiome dependent | *fepC* | -3.01 | -3.21 | -0.30 |
| *VK055_1951* | Low | Taconic Farms No Antibiotics | *betI* | -0.47 | -2.17 | -0.51 |
| *VK055_1964* | Low | Taconic Farms No Antibiotics |  | 0.04 | -3.49 | -1.35 |
| *VK055_1965* | High | The Jackson Labs No Antibiotics |  | 0.87 | -0.44 | -0.76 |
| *VK055_1985* | High | The Jackson Labs + 0.5 g/L Ampicillin | *ramR* | -1.32 | 0.44 | 8.70 |
| *VK055_1986* | Low | The Jackson Labs No Antibiotics |  | -2.93 | -0.96 | 0.40 |
| *VK055_1993* | High | The Jackson Labs No Antibiotics |  | 1.24 | 0.65 | -0.63 |
| *VK055_2009* | Low | The Jackson Labs No Antibiotics |  | -3.09 | -2.62 | -0.47 |
| *VK055_2031* | Low | Microbiome dependent |  | -2.31 | -3.18 | -0.78 |
| *VK055_2043* | Low | Taconic Farms No Antibiotics |  | -2.12 | -3.20 | -0.45 |
| *VK055_2046* | High | Taconic Farms No Antibiotics |  | 0.30 | 1.18 | 0.15 |
| *VK055_2047* | High | Taconic Farms No Antibiotics |  | -0.19 | 2.04 | 0.21 |
| *VK055_2055* | Low | The Jackson Labs No Antibiotics | *lpxL3* | -3.41 | -2.73 | -0.76 |
| *VK055_2078* | Low | Microbiome dependent |  | -2.67 | -4.03 | -1.17 |
| *VK055_2082* | High | Microbiome dependent | *cueR* | 1.45 | 1.85 | -0.25 |
| *VK055_2099* | Low | The Jackson Labs No Antibiotics |  | -3.10 | -1.67 | -1.24 |
| *VK055_2105* | High | The Jackson Labs + 0.5 g/L Ampicillin | *acrA* | -1.33 | -1.64 | 4.53 |
| *VK055_2106* | Low | Microbiome dependent | *acrB* | -2.90 | -2.22 | 3.84 |
| *VK055_2106* | High | The Jackson Labs + 0.5 g/L Ampicillin | *acrB* | -2.90 | -2.22 | 3.84 |
| *VK055_2108* | Low | Microbiome dependent |  | -3.95 | -2.89 | -0.58 |
| *VK055_2111* | High | Microbiome dependent |  | 1.13 | 1.13 | 0.49 |
| *VK055_2119* | Low | The Jackson Labs + 0.5 g/L Ampicillin | *ganA* | 0.15 | -0.37 | -1.66 |
| *VK055_2129* | Low | The Jackson Labs No Antibiotics |  | -2.56 | -0.82 | -0.22 |
| *VK055_2130* | High | Taconic Farms No Antibiotics |  | 0.66 | 0.98 | 0.40 |
| *VK055_2132* | Low | The Jackson Labs No Antibiotics |  | -3.37 | -2.88 | -0.78 |
| *VK055_2137* | Low | Microbiome dependent | *tesB* | -2.27 | -2.21 | -1.01 |
| *VK055_2143* | High | Taconic Farms No Antibiotics |  | 0.37 | 1.99 | 0.22 |
| *VK055_2152* | Low | Microbiome dependent | *lon* | -3.32 | -3.42 | -0.52 |
| *VK055_2153* | Low | Taconic Farms No Antibiotics | *clpX* | -1.65 | -2.14 | -1.13 |
| *VK055_2154* | Low | Taconic Farms No Antibiotics | *clpP* | -1.29 | -2.88 | -0.88 |
| *VK055_2168* | Low | The Jackson Labs No Antibiotics |  | -2.75 | -0.54 | -0.07 |
| *VK055_2173* | Low | The Jackson Labs + 0.5 g/L Ampicillin |  | -0.74 | -0.26 | -1.61 |
| *VK055_2183* | High | Taconic Farms No Antibiotics |  | 0.27 | 1.19 | 1.18 |
| *VK055_2195* | High | Microbiome independent | *secD* | 1.29 | 1.71 | 5.47 |
| *VK055_2201* | Low | The Jackson Labs No Antibiotics |  | -2.74 | -1.80 | -0.58 |
| *VK055_2204* | High | Taconic Farms No Antibiotics |  | 0.19 | 1.00 | -0.35 |
| *VK055_2205* | Low | The Jackson Labs No Antibiotics |  | -3.30 | -1.33 | -0.77 |
| *VK055_2211* | Low | Microbiome dependent |  | -2.55 | -3.23 | -0.21 |
| *VK055_2219* | Low | Microbiome dependent |  | -3.32 | -2.11 | -1.14 |
| *VK055_2225* | Low | Taconic Farms No Antibiotics |  | -1.37 | -2.16 | -0.69 |
| *VK055_2229* | High | Taconic Farms No Antibiotics | *phoA* | 0.82 | 1.20 | 0.93 |
| *VK055_2232* | Low | Microbiome independent |  | -3.43 | -3.69 | -2.68 |
| *VK055_2234* | Low | Taconic Farms No Antibiotics |  | -0.68 | -2.09 | -0.58 |
| *VK055_2242* | High | The Jackson Labs No Antibiotics |  | 0.86 | 0.88 | 0.88 |
| *VK055_2249* | High | Microbiome dependent |  | 1.60 | 1.18 | 0.68 |
| *VK055_2259* | High | Microbiome dependent |  | 1.64 | 1.67 | 0.64 |
| *VK055_2262* | High | The Jackson Labs No Antibiotics |  | 1.14 | 0.62 | -0.46 |
| *VK055_2268* | Low | The Jackson Labs + 0.5 g/L Ampicillin | *phnC* | -2.02 | -3.13 | -1.57 |
| *VK055_2269* | Low | Microbiome dependent | *phnD* | -2.74 | -2.81 | -0.54 |
| *VK055_2270* | High | The Jackson Labs + 0.5 g/L Ampicillin | *phnE* | 0.66 | 0.83 | 1.84 |
| *VK055_2275* | Low | Taconic Farms No Antibiotics |  | -1.88 | -2.53 | 0.09 |
| *VK055_2277* | Low | Microbiome dependent |  | -3.03 | -2.52 | -0.50 |
| *VK055_2286* | Low | The Jackson Labs No Antibiotics |  | -2.72 | -2.01 | -0.71 |
| *VK055_2294* | Low | The Jackson Labs No Antibiotics | *acoB* | -3.02 | -0.25 | -0.40 |
| *VK055_2303* | Low | The Jackson Labs + 0.5 g/L Ampicillin |  | 0.73 | 0.81 | -1.56 |
| *VK055_2304* | High | Microbiome independent |  | 1.38 | 1.73 | 5.41 |
| *VK055_2318* | Low | Microbiome independent |  | -3.47 | -3.75 | -2.46 |
| *VK055_2320* | Low | Taconic Farms No Antibiotics |  | -1.54 | -2.68 | 0.07 |
| *VK055_2333* | Low | The Jackson Labs No Antibiotics |  | -2.21 | -0.53 | 0.20 |
| *VK055_2338* | Low | Microbiome independent | *rnhA* | -4.62 | -4.66 | -1.89 |
| *VK055_2352* | Low | Microbiome dependent | *yaeD* | -3.80 | -3.34 | 6.57 |
| *VK055_2352* | High | The Jackson Labs + 0.5 g/L Ampicillin | *yaeD* | -3.80 | -3.34 | 6.57 |
| *VK055_2353* | Low | The Jackson Labs No Antibiotics | *metN* | -2.82 | -1.55 | -1.26 |
| *VK055_2354* | Low | The Jackson Labs + 0.5 g/L Ampicillin |  | -1.59 | -1.66 | -1.72 |
| *VK055_2362* | High | Microbiome dependent |  | 1.14 | 1.28 | 0.00 |
| *VK055_2384* | Low | Microbiome dependent | *map2* | -2.27 | -2.53 | -1.42 |
| *VK055_2385* | Low | Microbiome dependent | *glnD* | -2.65 | -2.99 | -0.32 |
| *VK055_2387* | Low | Microbiome dependent |  | -4.53 | -3.55 | -1.19 |
| *VK055_2389* | Low | The Jackson Labs No Antibiotics | *htrA* | -2.86 | -1.88 | -0.58 |
| *VK055_2391* | Low | Microbiome dependent | *mtnN* | -3.82 | -3.99 | -0.76 |
| *VK055_2403* | High | Taconic Farms No Antibiotics |  | 0.23 | 1.20 | -1.21 |
| *VK055_2409* | Low | Taconic Farms No Antibiotics | *gspE* | -1.85 | -2.11 | 0.29 |
| *VK055_2420* | Low | The Jackson Labs No Antibiotics | *hrpB* | -2.28 | -1.03 | -0.82 |
| *VK055_2428* | High | Taconic Farms No Antibiotics | *panC* | 0.42 | 1.33 | 0.34 |
| *VK055_2435* | Low | Microbiome dependent | *hpt* | -5.18 | -4.61 | 1.02 |
| *VK055_2436* | High | Microbiome independent |  | 1.30 | 1.11 | 2.42 |
| *VK055_2441* | High | Taconic Farms No Antibiotics |  | 0.55 | 1.52 | 0.44 |
| *VK055_2459* | Low | Taconic Farms No Antibiotics | *ampD* | -1.49 | -3.15 | -1.35 |
| *VK055_2466* | Low | Taconic Farms No Antibiotics |  | -0.89 | -3.30 | -1.24 |
| *VK055_2467* | Low | Microbiome dependent |  | -2.95 | -3.00 | -0.85 |
| *VK055_2509* | Low | Taconic Farms No Antibiotics | *thiQ* | -1.84 | -3.11 | -1.35 |
| *VK055_2516* | Low | The Jackson Labs No Antibiotics |  | -2.23 | -2.02 | -0.67 |
| *VK055_2524* | Low | Microbiome dependent | *surA* | -3.13 | -2.90 | 1.96 |
| *VK055_2524* | High | The Jackson Labs + 0.5 g/L Ampicillin | *surA* | -3.13 | -2.90 | 1.96 |
| *VK055_2525* | Low | The Jackson Labs No Antibiotics | *pdxA2* | -2.59 | -0.52 | -0.85 |
| *VK055_2527* | Low | Taconic Farms No Antibiotics | *apaG* | -2.14 | -3.45 | -0.05 |
| *VK055_2528* | Low | Microbiome dependent | *apaH* | -3.47 | -2.97 | 1.64 |
| *VK055_2545* | High | Taconic Farms No Antibiotics | *oadB* | 0.45 | 1.10 | 0.49 |
| *VK055_2546* | High | The Jackson Labs + 0.5 g/L Ampicillin |  | 0.11 | 0.55 | 1.96 |
| *VK055_2558* | Low | The Jackson Labs No Antibiotics | *nhaA* | -2.42 | -1.80 | -0.83 |
| *VK055_2575* | Low | Microbiome independent | *arcA* | -5.49 | -5.47 | -1.51 |
| *VK055_2602* | Low | The Jackson Labs + 0.5 g/L Ampicillin | *rimI* | -0.84 | -2.02 | -1.59 |
| *VK055_2620* | Low | Microbiome independent |  | -4.14 | -4.48 | -1.79 |
| *VK055_2627* | Low | Microbiome dependent |  | -2.95 | -2.61 | -0.96 |
| *VK055_2639* | Low | Microbiome dependent |  | -2.27 | -2.62 | 0.67 |
| *VK055_2640* | Low | Taconic Farms No Antibiotics |  | -2.14 | -3.10 | -0.99 |
| *VK055_2643* | Low | Microbiome dependent |  | -2.44 | -2.46 | -0.01 |
| *VK055_2667* | High | Microbiome dependent |  | 0.87 | 1.25 | -0.31 |
| *VK055_2675* | High | Taconic Farms No Antibiotics |  | 0.00 | 1.24 | 0.71 |
| *VK055_2679* | Low | The Jackson Labs No Antibiotics |  | -3.61 | -2.04 | -1.61 |
| *VK055_2681* | Low | The Jackson Labs No Antibiotics |  | -2.31 | -0.75 | -0.25 |
| *VK055_2694* | Low | Taconic Farms No Antibiotics |  | -1.45 | -2.12 | -0.96 |
| *VK055_2701* | High | Microbiome dependent |  | 1.43 | 1.14 | 1.50 |
| *VK055_2702* | High | The Jackson Labs No Antibiotics |  | 1.58 | 0.12 | -0.25 |
| *VK055_2714* | Low | The Jackson Labs No Antibiotics |  | -2.34 | -1.60 | -1.18 |
| *VK055_2718* | Low | Taconic Farms No Antibiotics |  | -0.57 | -4.64 | -0.67 |
| *VK055_2728* | High | Taconic Farms No Antibiotics |  | 0.80 | 1.57 | 1.63 |
| *VK055_2732* | Low | Taconic Farms No Antibiotics |  | -1.97 | -3.90 | -0.75 |
| *VK055_2740* | Low | Microbiome independent |  | -2.43 | -2.26 | -1.48 |
| *VK055_2741* | Low | Taconic Farms No Antibiotics |  | -2.10 | -2.14 | -0.72 |
| *VK055_2744* | High | Taconic Farms No Antibiotics |  | 0.76 | 1.18 | 1.54 |
| *VK055_2749* | Low | The Jackson Labs No Antibiotics |  | -3.57 | -1.38 | -0.74 |
| *VK055_2759* | Low | Microbiome dependent |  | -3.50 | -2.66 | -1.44 |
| *VK055_2767* | Low | The Jackson Labs No Antibiotics | *yadF2* | -2.68 | -1.73 | 0.32 |
| *VK055_2771* | High | Taconic Farms No Antibiotics |  | 0.63 | 1.48 | 0.17 |
| *VK055_2777* | Low | The Jackson Labs + 0.5 g/L Ampicillin | *iolG* | -0.82 | 0.15 | -1.51 |
| *VK055_2778* | Low | Microbiome dependent | *iolD* | -3.80 | -4.57 | -1.37 |
| *VK055_2781* | Low | Microbiome dependent |  | -3.14 | -3.36 | -1.01 |
| *VK055_2782* | Low | The Jackson Labs No Antibiotics |  | -2.32 | -0.72 | -1.59 |
| *VK055_2794* | Low | Microbiome dependent | *pepA* | -2.95 | -2.54 | 0.09 |
| *VK055_2797* | Low | Taconic Farms No Antibiotics |  | -1.75 | -2.70 | -0.59 |
| *VK055_2799* | Low | Microbiome independent | *yjgD* | -2.76 | -2.20 | -1.49 |
| *VK055_2800* | Low | Microbiome dependent | *argF* | -2.76 | -2.27 | -0.80 |
| *VK055_2801* | Low | Microbiome dependent |  | -3.16 | -3.89 | -1.16 |
| *VK055_2819* | Low | The Jackson Labs + 0.5 g/L Ampicillin | *nrdG* | -0.20 | -0.96 | -1.90 |
| *VK055_2833* | Low | The Jackson Labs No Antibiotics | *cybC* | -2.54 | -2.81 | -0.29 |
| *VK055_2839* | Low | The Jackson Labs No Antibiotics |  | -2.44 | -1.97 | 0.03 |
| *VK055_2845* | Low | Taconic Farms No Antibiotics |  | -2.13 | -3.42 | -1.44 |
| *VK055_2854* | High | Taconic Farms No Antibiotics |  | 1.44 | 2.32 | 0.81 |
| *VK055_2862* | High | Microbiome dependent | *ric* | 1.42 | 1.30 | 1.63 |
| *VK055_2864* | Low | Microbiome dependent |  | -4.34 | -3.74 | -0.94 |
| *VK055_2875* | Low | Microbiome dependent | *ulaC* | -4.01 | -2.80 | -0.89 |
| *VK055_2884* | High | The Jackson Labs No Antibiotics | *rlmB* | 0.97 | 1.11 | 0.40 |
| *VK055_2886* | Low | The Jackson Labs No Antibiotics | *nsrR* | -2.39 | -1.35 | -1.28 |
| *VK055_2892* | Low | The Jackson Labs No Antibiotics | *hflK* | -2.27 | -1.85 | 0.68 |
| *VK055_2895* | Low | Microbiome dependent | *miaA* | -2.97 | -3.33 | -0.73 |
| *VK055_2897* | Low | Taconic Farms No Antibiotics | *amiB* | -1.91 | -2.51 | -0.08 |
| *VK055_2905* | Low | Taconic Farms No Antibiotics | *artI3* | -1.33 | -3.45 | -0.86 |
| *VK055_2914* | Low | Taconic Farms No Antibiotics | *frdC* | -2.00 | -2.11 | -0.29 |
| *VK055_2915* | Low | The Jackson Labs No Antibiotics | *frdD* | -5.02 | -2.16 | -1.08 |
| *VK055_2923* | Low | Taconic Farms No Antibiotics |  | -1.86 | -3.02 | -1.28 |
| *VK055_2929* | Low | The Jackson Labs No Antibiotics |  | -2.29 | -1.48 | -1.42 |
| *VK055_2944* | High | Taconic Farms No Antibiotics |  | 0.05 | 1.81 | 0.19 |
| *VK055_2954* | High | Taconic Farms No Antibiotics |  | 0.49 | 1.01 | -0.40 |
| *VK055_2956* | High | Taconic Farms No Antibiotics |  | -1.37 | 1.53 | -0.69 |
| *VK055_2964* | Low | Microbiome dependent |  | -3.49 | -3.13 | 1.23 |
| *VK055_2967* | Low | The Jackson Labs No Antibiotics | *phnG* | -3.36 | -1.73 | -0.13 |
| *VK055_2975* | Low | The Jackson Labs No Antibiotics | *phnP* | -3.37 | -3.15 | -0.79 |
| *VK055_2977* | Low | The Jackson Labs No Antibiotics |  | -2.35 | -1.14 | -0.85 |
| *VK055_2981* | Low | The Jackson Labs No Antibiotics |  | -4.22 | 0.97 | -0.20 |
| *VK055_2985* | High | Taconic Farms No Antibiotics |  | 1.80 | 2.34 | -0.06 |
| *VK055_3007* | High | Taconic Farms No Antibiotics | *soxS* | 0.74 | 1.63 | 0.12 |
| *VK055_3028* | Low | Taconic Farms No Antibiotics |  | -1.20 | -2.27 | -0.85 |
| *VK055_3030* | Low | Taconic Farms No Antibiotics | *tyrB2* | -2.09 | -2.79 | -0.70 |
| *VK055_3031* | Low | The Jackson Labs + 0.5 g/L Ampicillin | *alr2* | 0.29 | -0.18 | -1.85 |
| *VK055_3038* | Low | The Jackson Labs + 0.5 g/L Ampicillin | *zur* | -1.39 | -1.67 | -1.87 |
| *VK055_3046* | Low | Microbiome dependent | *ubiC* | -4.30 | -3.42 | 0.72 |
| *VK055_3053* | High | Taconic Farms No Antibiotics | *malG* | 0.08 | 1.06 | 0.18 |
| *VK055_3061* | Low | Microbiome dependent |  | -4.48 | -4.99 | -1.46 |
| *VK055_3065* | High | Microbiome independent |  | 0.95 | 1.20 | 2.53 |
| *VK055_3076* | Low | Microbiome dependent | *iclR* | -3.42 | -2.11 | -0.53 |
| *VK055_3092* | Low | Microbiome independent | *hupA* | -3.38 | -3.62 | -2.08 |
| *VK055_3096* | Low | The Jackson Labs No Antibiotics |  | -2.50 | -2.06 | -0.68 |
| *VK055_3098* | High | Microbiome dependent | *thiC* | 0.84 | 0.98 | -0.36 |
| *VK055_3102* | High | The Jackson Labs No Antibiotics |  | 0.91 | 0.57 | 0.14 |
| *VK055_3117* | Low | Microbiome dependent | *tuf* | -2.36 | -2.25 | 0.19 |
| *VK055_3132* | Low | Microbiome dependent |  | -3.43 | -3.43 | 0.55 |
| *VK055_3136* | High | The Jackson Labs No Antibiotics | *fadA* | 1.67 | 0.58 | -0.27 |
| *VK055_3141* | High | The Jackson Labs + 0.5 g/L Ampicillin | *rfaH* | 0.27 | 0.79 | 6.13 |
| *VK055_3142* | Low | The Jackson Labs + 0.5 g/L Ampicillin | *tatC* | -1.77 | -1.58 | -1.76 |
| *VK055_3143* | Low | The Jackson Labs + 0.5 g/L Ampicillin | *tatB* | -1.62 | -1.51 | -2.29 |
| *VK055_3158* | Low | Microbiome dependent | *recQ* | -3.85 | -3.41 | -1.17 |
| *VK055_3163* | Low | Microbiome dependent | *uvrD* | -2.49 | -2.49 | -1.13 |
| *VK055_3165* | Low | Microbiome independent | *xerC* | -4.58 | -4.58 | -2.12 |
| *VK055_3167* | Low | Microbiome independent | *dapF* | -5.13 | -2.65 | -1.87 |
| *VK055_3170* | Low | Taconic Farms No Antibiotics |  | -2.15 | -2.32 | 2.36 |
| *VK055_3170* | High | The Jackson Labs + 0.5 g/L Ampicillin |  | -2.15 | -2.32 | 2.36 |
| *VK055_3173* | Low | The Jackson Labs No Antibiotics |  | -2.27 | -1.59 | -0.28 |
| *VK055_3180* | Low | Taconic Farms No Antibiotics |  | -2.03 | -2.25 | -0.07 |
| *VK055_3181* | Low | Microbiome dependent |  | -3.30 | -3.53 | -0.63 |
| *VK055_3183* | Low | Taconic Farms No Antibiotics |  | -2.06 | -2.41 | 0.08 |
| *VK055_3184* | Low | Taconic Farms No Antibiotics | *wecE* | -1.77 | -2.21 | -0.99 |
| *VK055_3186* | Low | Microbiome dependent | *rfbA* | -3.42 | -2.52 | -0.86 |
| *VK055_3187* | Low | The Jackson Labs No Antibiotics | *rfbB* | -2.73 | -1.88 | 0.18 |
| *VK055_3225* | Low | Microbiome dependent |  | -5.08 | -4.65 | -1.11 |
| *VK055_3226* | Low | Microbiome dependent | *sthA* | -2.38 | -2.48 | -0.42 |
| *VK055_3227* | Low | The Jackson Labs + 0.5 g/L Ampicillin | *argH* | 0.62 | 0.06 | -1.72 |
| *VK055_3228* | Low | Microbiome dependent | *argB* | -5.59 | -3.16 | -1.42 |
| *VK055_3238* | Low | The Jackson Labs No Antibiotics |  | -2.35 | -1.46 | -0.32 |
| *VK055_3244* | Low | Microbiome dependent |  | -3.96 | -2.82 | -1.41 |
| *VK055_3248* | High | Microbiome dependent | *cytR* | 1.06 | 1.23 | -0.81 |
| *VK055_3252* | Low | The Jackson Labs + 0.5 g/L Ampicillin | *menA* | -1.07 | -0.84 | -1.53 |
| *VK055_3257* | Low | Microbiome independent | *cpxR* | -4.22 | -3.96 | -1.55 |
| *VK055_3258* | Low | Microbiome dependent | *cpxA* | -2.38 | -2.09 | -1.04 |
| *VK055_3260* | Low | Microbiome dependent | *sodA* | -2.60 | -2.52 | -0.37 |
| *VK055_3275* | Low | Taconic Farms No Antibiotics | *rafR* | -2.10 | -2.33 | -1.05 |
| *VK055_3276* | Low | Microbiome independent |  | -2.53 | -3.66 | -1.48 |
| *VK055_3277* | High | The Jackson Labs No Antibiotics |  | 1.54 | 0.07 | 0.03 |
| *VK055_3284* | High | Microbiome dependent |  | 1.37 | 1.38 | 0.40 |
| *VK055_3290* | Low | The Jackson Labs No Antibiotics | *dtd* | -3.71 | -2.15 | 1.34 |
| *VK055_3293* | Low | Microbiome independent | *typA* | -3.34 | -3.32 | -1.69 |
| *VK055_3295* | Low | Microbiome dependent | *glnA* | -2.92 | -2.19 | 0.25 |
| *VK055_3296* | Low | Taconic Farms No Antibiotics | *glnL* | -2.55 | -3.12 | -1.44 |
| *VK055_3297* | Low | Taconic Farms No Antibiotics | *ntrC* | -1.76 | -2.14 | -0.26 |
| *VK055_3298* | Low | Microbiome dependent | *hemN* | -2.43 | -3.47 | 0.10 |
| *VK055_3301* | Low | Microbiome dependent | *polA* | -5.19 | -5.02 | -0.72 |
| *VK055_3303* | Low | Microbiome dependent |  | -2.85 | -3.10 | -1.49 |
| *VK055_3316* | Low | Taconic Farms No Antibiotics | *rbsK* | -2.01 | -3.67 | -0.47 |
| *VK055_3326* | Low | The Jackson Labs + 0.5 g/L Ampicillin |  | -1.59 | -2.02 | -1.66 |
| *VK055_3327* | Low | Microbiome dependent | *gidA* | -2.76 | -2.87 | -0.30 |
| *VK055_3339* | Low | The Jackson Labs No Antibiotics |  | -3.25 | -0.06 | -0.49 |
| *VK055_3342* | Low | Microbiome dependent | *pstS* | -2.60 | -2.25 | -0.01 |
| *VK055_3343* | Low | Microbiome dependent | *pstC* | -3.80 | -3.49 | -1.15 |
| *VK055_3347* | Low | The Jackson Labs No Antibiotics |  | -2.41 | -2.01 | -0.92 |
| *VK055_3357* | Low | Microbiome dependent | *trmE* | -4.92 | -4.16 | -1.32 |
| *VK055_3373* | Low | The Jackson Labs No Antibiotics | *ibpA* | -3.25 | -2.14 | -0.42 |
| *VK055_3389* | Low | Microbiome dependent |  | -3.27 | -3.69 | 0.16 |
| *VK055_3392* | Low | The Jackson Labs No Antibiotics | *ilvN2* | -2.33 | 0.33 | -0.14 |
| *VK055_3401* | High | Taconic Farms No Antibiotics |  | 0.63 | 1.23 | 0.23 |
| *VK055_3423* | Low | Microbiome dependent | *murQ* | -2.28 | -2.28 | -0.73 |
| *VK055_3440* | Low | The Jackson Labs No Antibiotics |  | -3.27 | -1.68 | -0.59 |
| *VK055_3442* | Low | Microbiome dependent |  | -3.82 | -2.70 | -1.37 |
| *VK055_3448* | High | The Jackson Labs No Antibiotics | *gph5* | 0.95 | 0.64 | 0.03 |
| *VK055_3451* | High | Taconic Farms No Antibiotics |  | -0.08 | 1.02 | -0.33 |
| *VK055_3465* | Low | The Jackson Labs No Antibiotics |  | -3.79 | -1.07 | 0.24 |
| *VK055_3468* | Low | Microbiome dependent | *recG* | -3.56 | -2.96 | -1.41 |
| *VK055_3469* | Low | Taconic Farms No Antibiotics |  | -1.65 | -2.65 | -0.93 |
| *VK055_3470* | High | Taconic Farms No Antibiotics | *spoT* | -0.24 | 1.08 | 0.58 |
| *VK055_3485* | Low | Taconic Farms No Antibiotics | *rph* | -0.65 | -2.16 | -0.95 |
| *VK055_3512* | Low | Microbiome dependent |  | -2.72 | -2.21 | -1.23 |
| *VK055_3514* | High | The Jackson Labs + 0.5 g/L Ampicillin | *gpmI* | -0.34 | -0.25 | 1.85 |
| *VK055_3515* | Low | Microbiome independent |  | -5.14 | -4.14 | -2.44 |
| *VK055_3519* | Low | Microbiome dependent | *cysE* | -4.16 | -3.74 | -1.23 |
| *VK055_3520* | High | Taconic Farms No Antibiotics | *trmL* | -0.90 | 1.73 | -0.09 |
| *VK055_3525* | Low | Taconic Farms No Antibiotics |  | -0.78 | -2.19 | 0.23 |
| *VK055_3527* | Low | Microbiome dependent |  | -3.75 | -3.30 | -0.29 |
| *VK055_3535* | High | The Jackson Labs No Antibiotics |  | 1.82 | 2.49 | 0.82 |
| *VK055_3542* | High | The Jackson Labs No Antibiotics | *yiaB* | 1.18 | 0.47 | -0.85 |
| *VK055_3545* | Low | Microbiome dependent |  | -3.27 | -3.09 | -0.24 |
| *VK055_3550* | Low | The Jackson Labs + 0.5 g/L Ampicillin | *cspA* | -1.44 | -2.11 | -1.64 |
| *VK055_3558* | Low | Taconic Farms No Antibiotics |  | -1.52 | -2.50 | 0.80 |
| *VK055_3560* | Low | The Jackson Labs No Antibiotics |  | -2.78 | -1.16 | -0.87 |
| *VK055_3570* | Low | Taconic Farms No Antibiotics | *dppC* | -2.12 | -2.73 | -1.26 |
| *VK055_3573* | Low | The Jackson Labs No Antibiotics |  | -3.29 | -0.79 | -0.67 |
| *VK055_3583* | High | The Jackson Labs + 0.5 g/L Ampicillin | *bcsE* | 0.79 | 0.90 | 3.18 |
| *VK055_3592* | Low | The Jackson Labs + 0.5 g/L Ampicillin | *pqqL* | -1.21 | -0.90 | -1.85 |
| *VK055_3602* | Low | The Jackson Labs No Antibiotics |  | -2.50 | -2.01 | -1.07 |
| *VK055_3612* | Low | Microbiome dependent |  | -2.65 | -2.25 | 8.32 |
| *VK055_3612* | High | The Jackson Labs + 0.5 g/L Ampicillin |  | -2.65 | -2.25 | 8.32 |
| *VK055_3631* | Low | The Jackson Labs + 0.5 g/L Ampicillin |  | -1.09 | -1.90 | -1.89 |
| *VK055_3639* | Low | Microbiome dependent |  | -2.24 | -2.18 | 0.13 |
| *VK055_3650* | High | Microbiome dependent |  | 1.51 | 2.10 | -0.61 |
| *VK055_3651* | Low | Microbiome dependent |  | -2.27 | -2.12 | -0.89 |
| *VK055_3659* | Low | The Jackson Labs No Antibiotics |  | -2.43 | -1.34 | -0.93 |
| *VK055_3679* | Low | Microbiome dependent |  | -3.40 | -3.68 | -0.54 |
| *VK055_3680* | Low | The Jackson Labs No Antibiotics | *glpE* | -2.84 | -2.50 | -0.87 |
| *VK055_3687* | Low | Microbiome dependent | *gntY* | -3.03 | -5.40 | -0.81 |
| *VK055_3700* | High | The Jackson Labs + 0.5 g/L Ampicillin | *yrfH* | -0.32 | 0.88 | 2.25 |
| *VK055_3701* | High | Taconic Farms No Antibiotics |  | 0.99 | 1.10 | -0.78 |
| *VK055_3709* | Low | Microbiome dependent |  | -3.86 | -3.71 | -0.77 |
| *VK055_3711* | Low | Microbiome dependent | *damX* | -3.10 | -3.06 | -0.44 |
| *VK055_3712* | Low | Microbiome dependent | *dam3* | -3.15 | -2.80 | -0.89 |
| *VK055_3713* | Low | Microbiome dependent | *rpe* | -2.45 | -2.63 | 2.55 |
| *VK055_3713* | High | The Jackson Labs + 0.5 g/L Ampicillin | *rpe* | -2.45 | -2.63 | 2.55 |
| *VK055_3714* | Low | Microbiome dependent | *gph6* | -2.29 | -4.69 | -1.16 |
| *VK055_3719* | Low | Taconic Farms No Antibiotics |  | -1.74 | -2.32 | 0.16 |
| *VK055_3722* | Low | Taconic Farms No Antibiotics |  | -0.83 | -2.19 | -0.29 |
| *VK055_3731* | Low | Microbiome dependent | *crp* | -3.34 | -3.05 | 5.26 |
| *VK055_3731* | High | The Jackson Labs + 0.5 g/L Ampicillin | *crp* | -3.34 | -3.05 | 5.26 |
| *VK055_3750* | Low | Microbiome dependent | *tuf2* | -3.16 | -3.04 | -0.22 |
| *VK055_3783* | High | The Jackson Labs + 0.5 g/L Ampicillin |  | -1.92 | -1.75 | 2.75 |
| *VK055_3793* | Low | Microbiome dependent |  | -4.82 | -3.82 | -0.59 |
| *VK055_3805* | High | The Jackson Labs + 0.5 g/L Ampicillin | *fis* | -2.22 | 1.28 | 9.81 |
| *VK055_3806* | Low | The Jackson Labs No Antibiotics | *yhdG* | -2.44 | -0.27 | 9.64 |
| *VK055_3806* | High | The Jackson Labs + 0.5 g/L Ampicillin | *yhdG* | -2.44 | -0.27 | 9.64 |
| *VK055_3814* | Low | Microbiome independent | *yedZ* | -4.05 | -2.98 | -1.48 |
| *VK055_3816* | Low | Taconic Farms No Antibiotics |  | -1.92 | -2.46 | -0.44 |
| *VK055_3817* | High | The Jackson Labs + 0.5 g/L Ampicillin |  | -1.09 | -0.14 | 6.22 |
| *VK055_3821* | Low | The Jackson Labs + 0.5 g/L Ampicillin | *maf2* | -1.85 | -1.71 | -1.53 |
| *VK055_3826* | High | The Jackson Labs No Antibiotics |  | 1.46 | -0.22 | 0.98 |
| *VK055_3831* | Low | Taconic Farms No Antibiotics |  | -1.25 | -2.63 | -0.94 |
| *VK055_3832* | Low | Microbiome dependent | *argR* | -2.71 | -3.93 | -1.06 |
| *VK055_3837* | High | The Jackson Labs No Antibiotics |  | 0.98 | 0.81 | 0.10 |
| *VK055_3843* | Low | Microbiome dependent | *degS* | -4.35 | -4.03 | -1.13 |
| *VK055_3845* | Low | Microbiome independent |  | -5.32 | -4.32 | -2.19 |
| *VK055_3849* | High | The Jackson Labs + 0.5 g/L Ampicillin | *sspA* | -1.23 | -1.41 | 3.75 |
| *VK055_3851* | High | The Jackson Labs No Antibiotics | *yhcJ* | 1.18 | 1.12 | 0.00 |
| *VK055_3854* | Low | Microbiome independent |  | -4.50 | -3.65 | -1.66 |
| *VK055_3858* | Low | Microbiome dependent | *arcB* | -3.27 | -3.77 | 0.35 |
| *VK055_3862* | Low | Microbiome dependent |  | -3.44 | -4.61 | -1.23 |
| *VK055_3864* | Low | Microbiome independent |  | -2.29 | -2.58 | -1.84 |
| *VK055_3865* | Low | Microbiome dependent | *rpoN* | -2.36 | -2.53 | -0.98 |
| *VK055_3870* | Low | Microbiome independent |  | -2.99 | -3.20 | -1.65 |
| *VK055_3871* | Low | The Jackson Labs + 0.5 g/L Ampicillin |  | -1.15 | -1.68 | -1.73 |
| *VK055_3885* | Low | Microbiome independent | *dacB* | -3.53 | -3.79 | -1.61 |
| *VK055_3887* | Low | Microbiome dependent |  | -4.17 | -4.64 | -1.38 |
| *VK055_3888* | Low | Microbiome dependent | *rrmJ* | -2.96 | -3.03 | -0.45 |
| *VK055_3909* | Low | The Jackson Labs No Antibiotics |  | -3.71 | -1.99 | -1.05 |
| *VK055_3921* | Low | The Jackson Labs No Antibiotics |  | -2.22 | -1.88 | -0.44 |
| *VK055_3925* | High | The Jackson Labs + 0.5 g/L Ampicillin | *yraL* | 0.51 | 0.54 | 3.44 |
| *VK055_3937* | Low | The Jackson Labs No Antibiotics |  | -2.27 | -1.98 | -0.63 |
| *VK055_3944* | Low | The Jackson Labs + 0.5 g/L Ampicillin |  | 0.50 | -0.32 | -1.55 |
| *VK055_3945* | High | Taconic Farms No Antibiotics | *yqjA* | 0.36 | 1.11 | 0.53 |
| *VK055_3948* | High | The Jackson Labs No Antibiotics | *uxaC* | 0.89 | 0.88 | 1.03 |
| *VK055_3962* | High | Taconic Farms No Antibiotics |  | 0.74 | 1.34 | 0.82 |
| *VK055_3966* | High | The Jackson Labs No Antibiotics |  | 1.02 | 0.00 | -0.36 |
| *VK055_3971* | Low | Microbiome dependent |  | -3.27 | -3.31 | -0.92 |
| *VK055_3979* | Low | Taconic Farms No Antibiotics | *dhaT* | -1.70 | -2.24 | -0.47 |
| *VK055_3991* | Low | Taconic Farms No Antibiotics |  | -1.70 | -2.49 | -1.07 |
| *VK055_4002* | High | The Jackson Labs + 0.5 g/L Ampicillin | *ureE* | -0.71 | -2.02 | 4.23 |
| *VK055_4006* | High | Taconic Farms No Antibiotics | *ureD* | 1.15 | 1.51 | -0.52 |
| *VK055_4007* | Low | The Jackson Labs No Antibiotics |  | -2.29 | -0.70 | -1.16 |
| *VK055_4009* | High | Microbiome dependent | *plsY* | 1.00 | 1.18 | 1.50 |
| *VK055_4021* | Low | Taconic Farms No Antibiotics | *zupT* | -2.15 | -2.48 | -0.82 |
| *VK055_4022* | Low | Taconic Farms No Antibiotics |  | -0.64 | -2.32 | -1.23 |
| *VK055_4025* | Low | The Jackson Labs No Antibiotics | *tolC* | -2.71 | -0.17 | 10.41 |
| *VK055_4025* | High | The Jackson Labs + 0.5 g/L Ampicillin | *tolC* | -2.71 | -0.17 | 10.41 |
| *VK055_4027* | High | Taconic Farms No Antibiotics |  | 0.69 | 1.65 | 0.42 |
| *VK055_4028* | Low | Microbiome dependent |  | -2.53 | -2.69 | -1.37 |
| *VK055_4032* | Low | The Jackson Labs No Antibiotics |  | -3.69 | -1.77 | -0.92 |
| *VK055_4033* | Low | Microbiome dependent | *qseC* | -2.30 | -2.41 | -0.73 |
| *VK055_4049* | Low | The Jackson Labs No Antibiotics | *exbD* | -3.13 | -2.28 | -1.05 |
| *VK055_4063* | High | The Jackson Labs No Antibiotics |  | 0.99 | 0.90 | 0.40 |
| *VK055_4065* | Low | The Jackson Labs No Antibiotics | *metC3* | -2.52 | -1.93 | -0.12 |
| *VK055_4071* | Low | The Jackson Labs No Antibiotics |  | -3.82 | -1.70 | -0.04 |
| *VK055_4080* | High | The Jackson Labs + 0.5 g/L Ampicillin |  | -0.87 | -1.02 | 1.96 |
| *VK055_4084* | High | The Jackson Labs No Antibiotics |  | 1.06 | 0.50 | -0.45 |
| *VK055_4091* | Low | Taconic Farms No Antibiotics |  | -2.60 | -4.03 | -1.52 |
| *VK055_4093* | Low | The Jackson Labs No Antibiotics |  | -2.59 | -2.00 | -0.71 |
| *VK055_4099* | Low | Microbiome dependent | *gshB* | -4.24 | -4.16 | 3.47 |
| *VK055_4099* | High | The Jackson Labs + 0.5 g/L Ampicillin | *gshB* | -4.24 | -4.16 | 3.47 |
| *VK055_4103* | High | The Jackson Labs No Antibiotics |  | 1.07 | 0.45 | 0.55 |
| *VK055_4111* | Low | Microbiome dependent |  | -2.52 | -2.11 | -0.73 |
| *VK055_4115* | Low | Microbiome dependent |  | -3.17 | -2.52 | -1.29 |
| *VK055_4119* | Low | The Jackson Labs + 0.5 g/L Ampicillin |  | -2.17 | -1.35 | -1.81 |
| *VK055_4124* | Low | Taconic Farms No Antibiotics |  | -0.68 | -2.24 | -0.03 |
| *VK055_4125* | High | The Jackson Labs + 0.5 g/L Ampicillin | *tkt3* | -1.93 | -1.51 | 2.72 |
| *VK055_4126* | High | The Jackson Labs + 0.5 g/L Ampicillin | *epd* | 0.21 | 0.90 | 6.69 |
| *VK055_4131* | Low | Taconic Farms No Antibiotics |  | -1.32 | -3.25 | -0.90 |
| *VK055_4141* | Low | Microbiome dependent |  | -3.78 | -3.62 | -0.06 |
| *VK055_4142* | Low | Microbiome dependent | *gcvT* | -4.25 | -2.83 | -1.22 |
| *VK055_4155* | Low | The Jackson Labs No Antibiotics |  | -2.87 | -1.46 | -0.39 |
| *VK055_4159* | High | The Jackson Labs No Antibiotics |  | 1.61 | 0.56 | -0.44 |
| *VK055_4160* | Low | Microbiome independent | *xerD* | -3.98 | -4.12 | -1.74 |
| *VK055_4172* | Low | The Jackson Labs No Antibiotics |  | -2.68 | -1.18 | -1.06 |
| *VK055_4173* | Low | The Jackson Labs No Antibiotics |  | -2.63 | -0.93 | -0.93 |
| *VK055_4174* | High | Microbiome dependent |  | 0.84 | 0.98 | 0.66 |
| *VK055_4181* | High | Taconic Farms No Antibiotics |  | -0.34 | 1.19 | 1.20 |
| *VK055_4185* | High | Taconic Farms No Antibiotics |  | 1.25 | 1.56 | 0.18 |
| *VK055_4195* | Low | Taconic Farms No Antibiotics | *ureB2* | -2.16 | -2.45 | -0.43 |
| *VK055_4201* | Low | Microbiome dependent |  | -2.42 | -2.46 | -0.96 |
| *VK055_4204* | Low | The Jackson Labs No Antibiotics |  | -2.63 | -0.94 | -0.95 |
| *VK055_4210* | High | Taconic Farms No Antibiotics |  | 0.72 | 1.30 | 0.23 |
| *VK055_4212* | Low | The Jackson Labs No Antibiotics |  | -2.20 | -1.64 | -0.17 |
| *VK055_4213* | High | The Jackson Labs + 0.5 g/L Ampicillin |  | -0.13 | 0.31 | 2.26 |
| *VK055_4245* | High | Taconic Farms No Antibiotics |  | -0.32 | 1.21 | -0.65 |
| *VK055_4246* | High | Taconic Farms No Antibiotics |  | 0.56 | 1.12 | 0.02 |
| *VK055_4256* | High | Taconic Farms No Antibiotics |  | 0.46 | 1.20 | 0.23 |
| *VK055_4268* | Low | Microbiome dependent |  | -2.75 | -2.44 | -0.35 |
| *VK055_4269* | Low | The Jackson Labs No Antibiotics |  | -2.31 | -2.01 | -0.04 |
| *VK055_4284* | Low | The Jackson Labs No Antibiotics | *mutH* | -2.96 | 0.41 | 0.46 |
| *VK055_4286* | Low | Microbiome dependent | *nudH* | -3.18 | -2.66 | -0.67 |
| *VK055_4294* | Low | Microbiome dependent | *recC* | -3.77 | -3.15 | -0.66 |
| *VK055_4295* | High | The Jackson Labs + 0.5 g/L Ampicillin |  | -0.79 | -0.89 | 1.83 |
| *VK055_4296* | Low | Microbiome dependent | *recB* | -4.36 | -4.04 | -1.02 |
| *VK055_4300* | High | The Jackson Labs No Antibiotics | *amiC* | 1.64 | 0.61 | 0.76 |
| *VK055_4303* | High | The Jackson Labs No Antibiotics | *ackA2* | 1.48 | 1.16 | -0.15 |
| *VK055_4307* | Low | Taconic Farms No Antibiotics |  | -1.43 | -2.63 | -0.94 |
| *VK055_4308* | Low | Microbiome dependent |  | -3.77 | -3.61 | -0.93 |
| *VK055_4318* | Low | The Jackson Labs No Antibiotics | *pduE* | -2.60 | -1.60 | -0.83 |
| *VK055_4319* | Low | The Jackson Labs No Antibiotics | *pddB* | -4.34 | -1.53 | -0.79 |
| *VK055_4324* | High | The Jackson Labs No Antibiotics | *glpF3* | 1.62 | 1.07 | 0.13 |
| *VK055_4325* | Low | Microbiome dependent |  | -4.50 | -2.65 | -1.17 |
| *VK055_4334* | High | Microbiome independent | *cobJ* | 1.22 | 1.37 | 3.12 |
| *VK055_4339* | Low | Microbiome dependent | *cbiN* | -4.46 | -4.40 | -0.42 |
| *VK055_4353* | High | The Jackson Labs No Antibiotics |  | 1.11 | 0.94 | 0.03 |
| *VK055_4360* | Low | Microbiome independent | *fucA* | -5.23 | -4.46 | -1.63 |
| *VK055_4369* | Low | Taconic Farms No Antibiotics |  | -1.83 | -2.39 | -0.12 |
| *VK055_4396* | High | Taconic Farms No Antibiotics |  | 0.89 | 3.42 | 0.51 |
| *VK055_4410* | Low | The Jackson Labs No Antibiotics | *surE* | -2.78 | -1.40 | -0.20 |
| *VK055_4412* | High | The Jackson Labs + 0.5 g/L Ampicillin | *nlpD* | -1.36 | 0.03 | 7.31 |
| *VK055_4413* | Low | The Jackson Labs No Antibiotics | *rpoS* | -2.61 | -1.62 | -0.88 |
| *VK055_4417* | Low | Taconic Farms No Antibiotics |  | -1.75 | -2.53 | -0.01 |
| *VK055_4418* | Low | The Jackson Labs No Antibiotics | *bsdB* | -2.48 | -2.03 | 0.21 |
| *VK055_4423* | High | Microbiome dependent | *hmuV* | 1.78 | 2.54 | 0.35 |
| *VK055_4424* | Low | Microbiome dependent |  | -2.24 | -2.15 | -1.10 |
| *VK055_4425* | High | The Jackson Labs No Antibiotics |  | 1.31 | 1.34 | -0.10 |
| *VK055_4428* | High | Taconic Farms No Antibiotics |  | -0.11 | 1.39 | -0.19 |
| *VK055_4432* | Low | The Jackson Labs No Antibiotics |  | -3.73 | -1.89 | -1.47 |
| *VK055_4437* | Low | Microbiome dependent |  | -3.51 | -3.47 | 0.57 |
| *VK055_4442* | Low | Taconic Farms No Antibiotics |  | -1.01 | -2.43 | -0.28 |
| *VK055_4443* | High | The Jackson Labs No Antibiotics |  | 0.97 | 0.28 | -0.42 |
| *VK055_4452* | Low | The Jackson Labs No Antibiotics |  | -2.71 | -2.02 | -0.96 |
| *VK055_4455* | Low | The Jackson Labs + 0.5 g/L Ampicillin |  | -1.24 | 0.05 | -1.74 |
| *VK055_4457* | Low | The Jackson Labs No Antibiotics |  | -2.34 | -1.35 | -1.22 |
| *VK055_4458* | Low | Microbiome dependent |  | -2.32 | -2.10 | -0.94 |
| *VK055_4459* | High | The Jackson Labs No Antibiotics |  | 1.24 | 0.86 | -1.13 |
| *VK055_4460* | Low | Microbiome dependent |  | -2.66 | -3.25 | -0.87 |
| *VK055_4463* | High | The Jackson Labs No Antibiotics |  | 0.86 | -0.06 | 0.31 |
| *VK055_4466* | Low | Microbiome dependent |  | -3.55 | -2.90 | -1.63 |
| *VK055_4474* | High | The Jackson Labs + 0.5 g/L Ampicillin |  | -2.63 | -2.93 | 3.09 |
| *VK055_4477* | Low | The Jackson Labs No Antibiotics |  | -2.84 | -0.18 | -0.10 |
| *VK055_4484* | Low | Taconic Farms No Antibiotics |  | -1.57 | -3.28 | -1.41 |
| *VK055_4485* | Low | Microbiome dependent | *recA* | -4.61 | -4.32 | -1.10 |
| *VK055_4486* | Low | The Jackson Labs No Antibiotics |  | -2.43 | -1.68 | -0.22 |
| *VK055_4497* | Low | Taconic Farms No Antibiotics | *gshA* | -2.15 | -3.07 | 1.63 |
| *VK055_4504* | High | The Jackson Labs + 0.5 g/L Ampicillin | *emrR* | 1.13 | 1.39 | 4.80 |
| *VK055_4514* | Low | Taconic Farms No Antibiotics |  | -0.62 | -2.86 | -1.01 |
| *VK055_4520* | Low | The Jackson Labs No Antibiotics | *stpA* | -2.62 | -1.39 | -1.18 |
| *VK055_4537* | Low | The Jackson Labs No Antibiotics |  | -3.08 | -1.64 | -1.26 |
| *VK055_4541* | Low | Taconic Farms No Antibiotics |  | -1.78 | -2.45 | -0.72 |
| *VK055_4550* | High | The Jackson Labs + 0.5 g/L Ampicillin |  | -0.36 | -0.32 | 4.21 |
| *VK055_4554* | Low | Microbiome dependent |  | -3.66 | -4.32 | -1.11 |
| *VK055_4557* | Low | Microbiome dependent | *smpB* | -3.82 | -3.64 | -0.94 |
| *VK055_4558* | Low | Microbiome dependent |  | -3.43 | -3.36 | 1.44 |
| *VK055_4572* | Low | Microbiome dependent |  | -4.07 | -4.09 | -1.18 |
| *VK055_4578* | Low | Microbiome dependent |  | -3.32 | -2.57 | -0.89 |
| *VK055_4580* | High | The Jackson Labs No Antibiotics |  | 1.17 | 0.58 | 0.27 |
| *VK055_4603* | Low | Microbiome dependent | *rpoE* | -4.03 | -3.76 | -0.66 |
| *VK055_4611* | Low | Microbiome dependent | *recO* | -3.31 | -3.97 | -1.05 |
| *VK055_4622* | Low | The Jackson Labs No Antibiotics | *yfhA* | -3.06 | -0.31 | -0.90 |
| *VK055_4625* | Low | Microbiome dependent | *glyA* | -4.57 | -4.41 | -0.58 |
| *VK055_4631* | High | Taconic Farms No Antibiotics |  | 0.15 | 1.13 | -0.27 |
| *VK055_4634* | Low | The Jackson Labs No Antibiotics |  | -2.48 | -1.88 | -1.12 |
| *VK055_4642* | Low | Taconic Farms No Antibiotics | *hscB* | -2.09 | -2.59 | 0.31 |
| *VK055_4658* | Low | Microbiome dependent | *yfgL* | -3.04 | -3.13 | -0.12 |
| *VK055_4661* | High | Taconic Farms No Antibiotics |  | 0.57 | 1.07 | 0.92 |
| *VK055_4669* | Low | Microbiome dependent | *trbJ* | -2.22 | -2.09 | -0.56 |
| *VK055_4684* | High | The Jackson Labs + 0.5 g/L Ampicillin | *ppk1* | 0.40 | 0.70 | 2.46 |
| *VK055_4685* | Low | The Jackson Labs No Antibiotics | *purN* | -2.35 | -1.90 | 0.03 |
| *VK055_4701* | Low | Taconic Farms No Antibiotics | *purC* | -1.60 | -2.50 | -0.25 |
| *VK055_4724* | Low | Microbiome dependent |  | -2.55 | -2.39 | -0.08 |
| *VK055_4733* | Low | The Jackson Labs No Antibiotics |  | -2.34 | -1.92 | 0.00 |
| *VK055_4739* | Low | The Jackson Labs No Antibiotics | *cysT* | -2.84 | -1.91 | -1.23 |
| *VK055_4742* | Low | The Jackson Labs No Antibiotics |  | -4.08 | -2.13 | -1.36 |
| *VK055_4748* | Low | The Jackson Labs No Antibiotics |  | -2.74 | -1.99 | 7.03 |
| *VK055_4748* | High | The Jackson Labs + 0.5 g/L Ampicillin |  | -2.74 | -1.99 | 7.03 |
| *VK055_4755* | High | Taconic Farms No Antibiotics |  | 0.67 | 1.28 | -0.34 |
| *VK055_4788* | High | The Jackson Labs No Antibiotics |  | 1.97 | 2.25 | 0.29 |
| *VK055_4790* | High | The Jackson Labs No Antibiotics | *fadJ* | 1.10 | 0.24 | -0.34 |
| *VK055_4794* | Low | Microbiome independent | *aroC* | -2.62 | -4.17 | -2.57 |
| *VK055_4796* | Low | Taconic Farms No Antibiotics |  | -1.91 | -2.18 | 0.00 |
| *VK055_4797* | Low | Taconic Farms No Antibiotics |  | -2.04 | -2.75 | 0.17 |
| *VK055_4804* | Low | Taconic Farms No Antibiotics |  | -1.24 | -2.80 | -0.29 |
| *VK055_4805* | Low | Microbiome dependent | *truA* | -2.50 | -2.94 | -0.31 |
| *VK055_4810* | Low | The Jackson Labs No Antibiotics |  | -2.96 | -2.57 | -0.88 |
| *VK055_4828* | Low | Microbiome dependent | *ackA3* | -2.71 | -2.74 | 7.92 |
| *VK055_4828* | High | The Jackson Labs + 0.5 g/L Ampicillin | *ackA3* | -2.71 | -2.74 | 7.92 |
| *VK055_4829* | High | The Jackson Labs No Antibiotics | *yfbV* | 1.73 | -0.17 | 0.36 |
| *VK055_4831* | Low | Microbiome dependent |  | -3.54 | -3.18 | -0.27 |
| *VK055_4837* | Low | The Jackson Labs No Antibiotics | *nuoA* | -3.45 | 1.36 | -0.68 |
| *VK055_4839* | Low | Taconic Farms No Antibiotics |  | -1.97 | -2.27 | -0.32 |
| *VK055_4840* | Low | Taconic Farms No Antibiotics | *nuoE* | -1.07 | -2.10 | -1.09 |
| *VK055_4842* | Low | Microbiome dependent | *nuoG* | -3.31 | -3.41 | -0.86 |
| *VK055_4844* | Low | Microbiome dependent | *nuoI* | -2.65 | -2.71 | -1.05 |
| *VK055_4845* | Low | Microbiome dependent | *nuoJ* | -4.97 | -5.18 | -0.15 |
| *VK055_4849* | Low | Taconic Farms No Antibiotics | *nuoN* | -1.78 | -2.11 | -0.05 |
| *VK055_4851* | Low | The Jackson Labs + 0.5 g/L Ampicillin |  | -0.32 | -0.51 | -1.78 |
| *VK055_4853* | Low | Taconic Farms No Antibiotics | *menD* | -2.15 | -2.32 | -1.03 |
| *VK055_4885* | High | The Jackson Labs + 0.5 g/L Ampicillin | *ompC4* | -1.62 | -0.46 | 6.88 |
| *VK055_4899* | Low | The Jackson Labs No Antibiotics |  | -3.66 | -1.82 | -0.76 |
| *VK055_4902* | Low | The Jackson Labs No Antibiotics |  | -2.43 | -0.68 | 1.13 |
| *VK055_4914* | Low | The Jackson Labs No Antibiotics |  | -2.21 | -1.68 | -0.51 |
| *VK055_4918* | Low | The Jackson Labs No Antibiotics |  | -2.42 | -1.52 | -0.50 |
| *VK055_4952* | Low | Taconic Farms No Antibiotics |  | -1.95 | -2.83 | 0.22 |
| *VK055_4955* | High | The Jackson Labs No Antibiotics |  | 1.10 | -0.37 | -0.85 |
| *VK055_4957* | Low | Taconic Farms No Antibiotics |  | -1.49 | -2.77 | -0.57 |
| *VK055_4959* | High | The Jackson Labs No Antibiotics |  | 2.01 | 1.79 | -0.26 |
| *VK055_4961* | Low | Taconic Farms No Antibiotics |  | -2.05 | -2.33 | -0.54 |
| *VK055_4964* | Low | Taconic Farms No Antibiotics |  | -1.96 | -2.79 | -0.20 |
| *VK055_4980* | Low | The Jackson Labs No Antibiotics | *rbtD* | -3.81 | -1.38 | 0.72 |
| *VK055_4982* | Low | The Jackson Labs No Antibiotics |  | -2.36 | -1.77 | 0.32 |
| *VK055_4990* | High | Taconic Farms No Antibiotics |  | 0.66 | 1.56 | 0.65 |
| *VK055_4992* | Low | The Jackson Labs No Antibiotics |  | -2.51 | -0.63 | -0.24 |
| *VK055_4997* | Low | Taconic Farms No Antibiotics |  | -2.07 | -2.11 | 0.08 |
| *VK055_5004* | Low | The Jackson Labs No Antibiotics |  | -2.64 | 0.65 | -0.55 |
| *VK055_5011* | Low | The Jackson Labs No Antibiotics |  | -2.51 | -0.58 | -0.47 |
| *VK055_5014* | High | The Jackson Labs + 0.5 g/L Ampicillin | *wzi* | 0.82 | 0.61 | 2.63 |
| *VK055_5023* | Low | Taconic Farms No Antibiotics |  | -0.46 | -2.66 | -0.65 |
| *VK055_5032* | High | The Jackson Labs + 0.5 g/L Ampicillin |  | -1.39 | -0.49 | 9.29 |
| *VK055_5034* | High | Taconic Farms No Antibiotics | *glf* | -0.79 | 1.20 | 0.40 |
| *VK055_5035* | Low | Taconic Farms No Antibiotics |  | -2.03 | -2.37 | 0.78 |
| *VK055_5041* | Low | The Jackson Labs No Antibiotics | *hisH* | -3.49 | -1.72 | -0.34 |
| *VK055_5054* | Low | Taconic Farms No Antibiotics |  | -2.17 | -4.09 | -0.62 |
| *VK055_5057* | Low | Taconic Farms No Antibiotics | *cobT2* | -1.65 | -2.96 | -0.10 |
| *VK055_5081* | Low | Taconic Farms No Antibiotics |  | -1.69 | -2.08 | -0.25 |
| *VK055_5083* | High | The Jackson Labs No Antibiotics | *virB11* | 0.91 | 0.09 | 0.16 |
| *VK055_5091* | Low | The Jackson Labs No Antibiotics |  | -2.21 | -1.62 | 0.20 |
| *VK055_5096* | High | The Jackson Labs No Antibiotics |  | 1.01 | 0.65 | -0.16 |
| *VK055_5113* | Low | The Jackson Labs No Antibiotics |  | -2.63 | -1.09 | -0.64 |
| *VK055_5114* | High | Taconic Farms No Antibiotics |  | 0.40 | 1.24 | 1.33 |
| *VK055_5118* | High | The Jackson Labs + 0.5 g/L Ampicillin | *ybtT* | 0.67 | 0.79 | 1.82 |
| *VK055_5148* | High | The Jackson Labs No Antibiotics |  | 1.34 | 0.45 | -0.63 |
| *VK055_5159* | Low | Taconic Farms No Antibiotics | *dam2* | -1.54 | -2.12 | -0.20 |
| *VK055_5160* | Low | Microbiome dependent |  | -2.72 | -2.69 | -1.14 |
| *VK055_5161* | High | Microbiome dependent |  | 1.08 | 1.03 | 0.76 |
| *VK055_5166* | Low | Microbiome dependent |  | -3.50 | -3.39 | -1.33 |
| *VK055_5184* | High | Taconic Farms No Antibiotics |  | 0.22 | 1.10 | 0.43 |

**Supplementary Table 3.** Assignment of KPPR1 genes to canonical Kp virulence factors.

| *Locus* | *Gene* | *Virulence factor* |
|---|---|---|
| *VK055_5012* | *galF* | Capsule |
| *VK055_5013* | *NA* | Capsule |
| *VK055_5014* | *wzi* | Capsule |
| *VK055_5015* | *wza* | Capsule |
| *VK055_5016* | *wzb* | Capsule |
| *VK055_5017* | *wzc (etk)* | Capsule |
| *VK055_5018* | *NA* | Capsule |
| *VK055_5019* | *NA* | Capsule |
| *VK055_5020* | *NA* | Capsule |
| *VK055_5021* | *wzyE* | Capsule |
| *VK055_5022* | *wzx* | Capsule |
| *VK055_5023* | *orf12* | Capsule |
| *VK055_5024* | *orf13* | Capsule |
| *VK055_5025* | *wcaJ* | Capsule |
| *VK055_5026* | *gnd* | Capsule |
| *VK055_5027* | *manC* | Capsule |
| *VK055_5028* | *manB* | Capsule |
| *VK055_5029* | *ugd* | Capsule |
| *VK055_5030* | *uge* | Capsule |
| *VK055_1922* | *entA* | Enterobactin |
| *VK055_1923* | *entB* | Enterobactin |
| *VK055_1924* | *entE* | Enterobactin |
| *VK055_1925* | *entC* | Enterobactin |
| *VK055_1927* | *entS* | Enterobactin |
| *VK055_1931* | *entF* | Enterobactin |
| *VK055_1935* | *entD* | Enterobactin |
| *VK055_1825* | *fur* | *fur* |
| *VK055_0780* | *trxA* | Glutathione System |
| *VK055_1566* | *trxB* | Glutathione System |
| *VK055_1609* | *grxA* | Glutathione System |
| *VK055_3604* | *gor* | Glutathione System |
| *VK055_4099* | *gshB* | Glutathione System |
| *VK055_4497* | *gshA* | Glutathione System |
| *VK055_0309* | *hmuT* | Heme Uptake |
| *VK055_2027* | *hmuU* | Heme Uptake |
| *VK055_4423* | *hmuV* | Heme Uptake |
| *VK055_4426* | *hmuS* | Heme Uptake |
| *VK055_4427* | *hmuR* | Heme Uptake |
| *VK055_1477* | *kfuC (fbpC)* | *kfu* |
| *VK055_1479* | *kfuA (fbpA)* | *kfu* |
| *VK055_1602* | *kfuB (fbpB)* | *kfu* |
| *VK055_0422* | *kvgS* | *kvg* |
| *VK055_4175* | *kvgR* | *kvg* |
| *VK055_4176* | *kvgQ* | *kvg* |
| *VK055_4178* | *kvgA* | *kvg* |
| *VK055_3141* | *rfaH* | LPS Biosynthesis |
| *VK055_3500* | *rfaG (wabG)* | LPS Biosynthesis |
| *VK055_3501* | *rfaQ* | LPS Biosynthesis |
| *VK055_3506* | *rfaC* | LPS Biosynthesis |
| *VK055_3507* | *rfaF* | LPS Biosynthesis |
| *VK055_3508* | *rfaD* | LPS Biosynthesis |
| *VK055_4017* | *rfaE* | LPS Biosynthesis |
| *VK055_5019* | *rfaB* | LPS Biosynthesis |
| *VK055_1859* | *lptE* | LPS Transport |
| *VK055_2523* | *lptD* | LPS Transport |
| *VK055_2792* | *lptF/G* | LPS Transport |
| *VK055_3866* | *lptB* | LPS Transport |
| *VK055_3867* | *lptA* | LPS Transport |
| *VK055_3868* | *lptC (yrbK)* | LPS Transport |
| *VK055_3225* | *oxyR* | *oxyR* |
| *VK055_5097* | *rmpA* | *rmp* |
| *VK055_5099* | *rmpC* | *rmp* |
| *VK055_0482* | *sodB* | ROS |
| *VK055_0493* | *sodC* | ROS |
| *VK055_0671* | *katG* | ROS |
| *VK055_1140* | *tpx* | ROS |
| *VK055_1221* | *katE* | ROS |
| *VK055_1882* | *ahpF* | ROS |
| *VK055_1883* | *ahpC* | ROS |
| *VK055_3260* | *sodA* | ROS |
| *VK055_4697* | *bcp* | ROS |
| *VK055_0807* | *iroE* | Salmochelin |
| *VK055_5101* | *iroD* | Salmochelin |
| *VK055_5102* | *iroC* | Salmochelin |
| *VK055_5103* | *iroB* | Salmochelin |
| *VK055_1357* | *iutA* | Siderophore Receptor |
| *VK055_1926* | *fepB* | Siderophore Receptor |
| *VK055_1928* | *fepD* | Siderophore Receptor |
| *VK055_1929* | *fepG* | Siderophore Receptor |
| *VK055_1930* | *fepC* | Siderophore Receptor |
| *VK055_1933* | *fes* | Siderophore Receptor |
| *VK055_1934* | *fepA* | Siderophore Receptor |
| *VK055_2611* | *fhuF* | Siderophore Receptor |
| *VK055_5105* | *iroN* | Siderophore Receptor |
| *VK055_5116* | *fyuA* | Siderophore Receptor |
| *VK055_0023* | *rcsA* | Stress Response |
| *VK055_0326* | *lpp* | Stress Response |
| *VK055_1501* | *ompA* | Stress Response |
| *VK055_1781* | *pal* | Stress Response |
| *VK055_2104* | *acrR* | Stress Response |
| *VK055_2105* | *acrA* | Stress Response |
| *VK055_2106* | *acrB* | Stress Response |
| *VK055_3426* | *acrB3* | Stress Response |
| *VK055_3802* | *acrB2* | Stress Response |
| *VK055_3803* | *acrA2* | Stress Response |
| *VK055_4708* | *acrD* | Stress Response |
| *VK055_4883* | *rcsB* | Stress Response |
| *VK055_0182* | *impJ2 (or tssJ/K)* | T6SS |
| *VK055_0183* | *tssL* | T6SS |
| *VK055_0199* | *impG2 (or tssG)* | T6SS |
| *VK055_0200* | *impH2* | T6SS |
| *VK055_0201* | *sciN2 (or tssH)* | T6SS |
| *VK055_0202* | *tssE* | T6SS |
| *VK055_1089* | *sciN (or tssH)* | T6SS |
| *VK055_1090* | *impH* | T6SS |
| *VK055_1091* | *impG (or tssF)* | T6SS |
| *VK055_1092* | *tssA* | T6SS |
| *VK055_1099* | *vgrG (or tssL)* | T6SS |
| *VK055_1100* | *clpV* | T6SS |
| *VK055_1101* | *hcp1 (tssD)* | T6SS |
| *VK055_1104* | *impJ (or tssJ/K)* | T6SS |
| *VK055_1105* | *impC2 (or tssC)* | T6SS |
| *VK055_1106* | *impC1 (or tssC)* | T6SS |
| *VK055_1107* | *impB (or tssB)* | T6SS |
| *VK055_2733* | *paar* | T6SS |
| *VK055_2287* | *fimH* | Type I fimbriae |
| *VK055_2290* | *fim* | Type I fimbriae |
| *VK055_4226* | *fimK* | Type I fimbriae |
| *VK055_4227* | *fimH2* | Type I fimbriae |
| *VK055_4228* | *fimG* | Type I fimbriae |
| *VK055_4229* | *fimF* | Type I fimbriae |
| *VK055_4230* | *fimD* | Type I fimbriae |
| *VK055_4232* | *fimI* | Type I fimbriae |
| *VK055_4233* | *fim2* | Type I fimbriae |
| *VK055_4531* | *fimC* | Type I fimbriae |
| *VK055_4242* | *mrkA* | Type III fimbriae |
| *VK055_4243* | *mrkB* | Type III fimbriae |
| *VK055_4244* | *mrkC* | Type III fimbriae |
| *VK055_4245* | *mrkD* | Type III fimbriae |
| *VK055_4246* | *mrkF* | Type III fimbriae |
| *VK055_4247* | *mrkJ* | Type III fimbriae |
| *VK055_4249* | *mrkH* | Type III fimbriae |
| *VK055_4775* | *mrkE* | Type III fimbriae |
| *VK055_5117* | *ybtE* | Yersiniabactin |
| *VK055_5118* | *ybtT* | Yersiniabactin |
| *VK055_5119* | *ybtU* | Yersiniabactin |
| *VK055_5120* | *irp1* | Yersiniabactin |
| *VK055_5121* | *irp2* | Yersiniabactin |
| *VK055_5122* | *ybtA* | Yersiniabactin |
| *VK055_5123* | *ybtP* | Yersiniabactin |
| *VK055_5124* | *ybtQ* | Yersiniabactin |
| *VK055_5125* | *ybtX* | Yersiniabactin |
| *VK055_5126* | *ybtS* | Yersiniabactin |

**Supplementary Table 4.** UniRef90 versus UniRef50 ρ values.

| *Pathway code* | *Pathway* | *UniRef90* | *UniRef50* |
|---|---|---|---|
| *CITRULBIO-PWY* | L-citrulline biosynthesis from ornithine | 0.54 | 0.54 |
| *PWY-4984* | Urea cycle for nitrogen recycling and disposal | 0.49 | 0.53 |
| *PWY-6121* | 5-aminoimidazole ribonucleotide biosynthesis I | 0.44 | 0.37 |
| *PWY-5484* | Glycolysis II from fructose-6-phosphate | -0.48 | -0.32 |
| *GLYCOLYSIS* | Classical Embden–Meyerhof glycolytic pathway | -0.42 | -0.33 |
| *ANAGLYCOLYSIS-PWY* | Glycolysis III from glucose to pyruvate | -0.34 | -0.36 |
| *PWY-6901* | Superpathway of glucose and xylose degradation | -0.41 | -0.27 |
| *GLYCOCAT-PWY* | Glycogen degradation to glucose-1-phosphate | -0.41 | -0.27 |
| *OANTIGEN-PWY* | O-antigen sugar building block biosynthesis | -0.37 | -0.31 |
| *PWY-1042* | Alternative glycolytic route (glycolysis IV) | -0.30 | -0.34 |
| *LACTOSECAT-PWY* | Lactose and galactose degradation to glycolytic intermediates | -0.32 | -0.30 |
| *PWY-6969* | TCA cycle V with 2-oxoglutarate synthase variant |  | 0.57 |
| *PWY-5055* | Nicotinate (niacin) degradation III |  | 0.54 |
| *PWY-6317* | D-galactose degradation I (Leloir pathway) | -0.28 | -0.26 |
| *PWY-6527* | Stachyose oligosaccharide degradation | -0.22 | -0.25 |
| *PWY-6607* | Guanosine nucleotide degradation to xanthine/uric acid | -0.47 |  |
| *PWY-7456* | β-(1,4)-mannan polysaccharide degradation | -0.46 |  |
| *ARGININE-SYN4-PWY* | L-ornithine biosynthesis II via acetylated intermediates |  | 0.46 |
| *PWY-5913* | Partial TCA cycle used by obligate autotrophs |  | -0.45 |
| *THISYNARA-PWY* | Thiamine diphosphate biosynthesis III (eukaryote-like) |  | -0.44 |
| *PWY-6549* | L-glutamine biosynthesis III (glutamate–ammonia ligase) |  | -0.44 |
| *HISTSYN-PWY* | L-histidine biosynthesis from PRPP | 0.44 |  |
| *PWY-5188* | Tetrapyrrole and heme biosynthesis from glutamate | 0.43 |  |
| *PWY-8004* | Entner–Doudoroff glucose catabolic pathway I |  | -0.43 |
| *PWY-6122* | 5-aminoimidazole ribonucleotide biosynthesis II | 0.43 |  |
| *PWY-6277* | Superpathway of 5-aminoimidazole ribonucleotide biosynthesis | 0.43 |  |
| *ASPASN-PWY* | Superpathway of L-aspartate and L-asparagine biosynthesis |  | -0.42 |
| *NONMEVIPP-PWY* | MEP/DOXP pathway for isoprenoid precursor synthesis |  | 0.41 |
| *PWY66-429* | Fatty acid biosynthesis initiation (mitochondria-like) | 0.41 |  |
| *PWY-6163* | Chorismate biosynthesis from 3-dehydroquinate | 0.41 |  |
| *DTDPRHAMSYN-PWY* | dTDP-L-rhamnose activated sugar biosynthesis | -0.39 |  |
| *PWY-7323* | GDP-mannose–derived O-antigen building block biosynthesis | -0.39 |  |
| *PPGPPMET-PWY* | ppGpp stringent response alarmone metabolism |  | -0.39 |
| *PWY-7328* | UDP-glucose–derived O-antigen building block biosynthesis |  | -0.37 |
| *PWY-7316* | dTDP-N-acetylviosamine sugar nucleotide biosynthesis |  | -0.37 |
| *PWY-7208* | Superpathway of pyrimidine nucleobase salvage |  | -0.36 |
| *UDPNAGSYN-PWY* | UDP-N-acetylglucosamine biosynthesis I | -0.36 |  |
| *PWY-5981* | CDP-diacylglycerol phospholipid precursor biosynthesis | -0.36 |  |
| *NAGLIPASYN-PWY* | Lipid IVA (lipid A precursor) biosynthesis |  | 0.35 |
| *PWY-8073* | Lipid IVA biosynthesis *(Pseudomonas putida*-like) |  | 0.35 |
| *PWY0-1586* | Peptidoglycan maturation (meso-DAP containing) |  | 0.34 |
| *PWY-7221* | Guanosine ribonucleotide de novo biosynthesis |  | -0.34 |
| *FERMENTATION-PWY* | Mixed-acid fermentation from pyruvate |  | 0.34 |
| *HSERMETANA-PWY* | L-methionine biosynthesis via homoserine (anaerobic) | 0.34 |  |
| *PWY-6305* | Superpathway of putrescine polyamine biosynthesis |  | 0.34 |
| *GLYCOGENSYNTH-PWY* | Glycogen biosynthesis from ADP-glucose |  | 0.33 |
| *PWY-6703* | preQ0 queuosine precursor biosynthesis | -0.33 |  |
| *PWY-5989* | Stearate (C18:0) fatty acid biosynthesis II |  | -0.33 |
| *P124-PWY* | Bifid shunt hexose fermentation to acetate and lactate | -0.32 |  |
| *SALVADEHYPOX-PWY* | Adenosine nucleotide degradation and salvage (hypoxanthine) | 0.32 |  |
| *PWY-621* | Sucrose degradation via invertase to glucose and fructose | 0.32 |  |
| *PWY-6936* | Seleno–amino acid biosynthesis (plant-like) | -0.31 |  |
| *PWY0-1477* | Ethanolamine utilization as carbon and nitrogen source | 0.30 |  |
| *P461-PWY* | Hexitol fermentation to lactate, formate, ethanol and acetate | -0.30 |  |
| *PWY-6385* | Peptidoglycan biosynthesis III (mycobacterial variant) | -0.30 |  |
| *ARO-PWY* | Chorismate and aromatic amino acid precursor synthesis | 0.30 |  |
| *PWY-7761* | NAD salvage pathway II (PNC IV cycle) |  | -0.30 |
| *PWY-7790* | UMP biosynthesis II from aspartate and PRPP | 0.29 |  |
| *COMPLETE-ARO-PWY* | Superpathway of aromatic amino acid biosynthesis | 0.29 |  |
| *PWY-6608* | Alternative guanosine nucleotide degradation route | 0.28 |  |
| *PWY-6507* | 4-deoxy-L-threo-hex-4-enopyranuronate degradation |  | -0.28 |
| *PWY-5100* | Pyruvate fermentation to acetate and lactate II |  | -0.28 |
| *P41-PWY* | Pyruvate fermentation to acetate and (S)-lactate I |  | -0.27 |
| *PWY-5136* | Fatty acid β-oxidation II in peroxisomes (plant-like) | -0.27 |  |
| *PWY0-1298* | Superpathway of pyrimidine deoxyribonucleoside degradation | 0.27 |  |
| *COA-PWY-1* | Coenzyme A biosynthesis from pantothenate (mammal-like) | -0.26 |  |
| *GLUCONEO-PWY* | Gluconeogenesis from non-carbohydrate precursors |  | -0.26 |
| *PWY-7229* | Superpathway of adenosine nucleotide de novo biosynthesis |  | -0.26 |
| *GALACTUROCAT-PWY* | D-galacturonate degradation to central metabolites | -0.26 |  |
| *DENOVOPURINE2-PWY* | De novo purine nucleotide biosynthesis II |  | -0.26 |
| *PWY-7953* | UDP-MurNAc-pentapeptide biosynthesis III (meso-DAP containing) | -0.25 |  |
| *GLUDEG-I-PWY* | GABA shunt linking glutamate to the TCA cycle | -0.25 |  |
| *PWY-7791* | Alternative UMP biosynthesis III variant |  | 0.24 |
| *PWY-5695* | Inosine 5'-phosphate (IMP) degradation |  | -0.24 |
| *PWY66-409* | Superpathway of purine nucleotide salvage |  | 0.24 |
| *TRNA-CHARGING-PWY* | Aminoacyl-tRNA charging for protein translation | -0.23 |  |
| *PWY-6151* | S-adenosylmethionine salvage from methylthioadenosine | -0.23 |  |
| *PWY-7560* | Alternative MEP isoprenoid pathway II |  | -0.23 |
| *PWY-7851* | Coenzyme A biosynthesis II (eukaryote-like) | -0.23 |  |
| *PWY-6386* | UDP-MurNAc-pentapeptide biosynthesis II (lysine-containing) | -0.21 |  |
| *PEPTIDOGLYCANSYN-PWY* | Peptidoglycan biosynthesis I (meso-DAP containing) | -0.21 |  |
| *CALVIN-PWY* | Calvin–Benson–Bassham CO2 fixation cycle | -0.21 |  |
| *RIBOSYN2-PWY* | Riboflavin (vitamin B2) biosynthesis I |  | -0.21 |
| *GLUTORN-PWY* | L-ornithine biosynthesis from glutamate | 0.20 |  |
| *PWY-6387* | UDP-MurNAc-pentapeptide biosynthesis I (meso-DAP containing) | -0.20 |  |

